# Xenolith PX: an open benchmark for predicting tumour response in mouse efficacy studies

**DOI:** 10.64898/2026.12.10.772847

**Authors:** Alexander Boesgaard Lorup, Yuta Moxley

**Author notes:** Correspondence: Alexander Boesgaard Lorup,. Yuta Moxley.

## Abstract

A mouse study of a cancer drug can test only a few doses and schedules, for a few weeks. Whoever plans the next study has to predict the rest: what another dose or schedule would do, and how a running study will end. This article makes three contributions. First, Xenolith PX is an open benchmark standard for these predictions: 326 published mouse tumour studies whose every value is traced to a cell of an openly licensed source file, three prediction tasks with fixed splits, an article-disjoint held-out set, and a released scorer for tumour volume, inhibition, the order of treated arms and the coverage of prediction intervals. Second, its reference results show that simple methods are strong: interpolation in dose predicts the volume at an untested dose with a typical error of 1.5-fold, a mixed-effects growth model does no better, and ordering arms by dose alone is hard to beat. Third, a neural network trained only on simulated studies improves forecasts of real ones: on the held-out set it predicted 48% of later tumour sizes within 1.5-fold, against 37% for an automated nlmixr2 reference workflow, set up by the authors and frozen before scoring, and it was more accurate than each simple reference in size and in inhibition. In a strict prospective test from day 14 after the first dose, with only the dosing known then, it predicted 78% of sizes within 1.5-fold, against 64% for that workflow. No method came as close as a re-run of the same experiment with its animals resampled, a stricter bar than an independent repeat. Data, splits, scorer, curation code and the frozen predictions of every method are released with the paper.

---

Before a cancer drug reaches patients, the case for its dose and schedule is usually built in mice. Human tumours are grown in immunodeficient animals, or murine tumours in immunocompetent ones; the animals are randomised to control and treated arms, and their tumours are measured for weeks.^1, 2^ From these curves a team decides whether a compound works, which dose to carry forward and how often to give it. Each of these decisions is a prediction: about a dose that was not tested, a schedule that was not tried, or weeks that have not been observed. Whether a method makes such predictions well can be judged only on shared data, with the questions fixed in advance and simple baselines to beat.

Tumour growth inhibition models are the standard tool for such predictions. They combine a law of untreated growth with a drug effect driven by dose or exposure. The model of Simeoni and colleagues links exponential and linear growth to a chain of damaged cells;^3^ Gompertz and other growth laws have been compared on many experimental curves;^4–6^ nonlinear mixed-effects estimation describes the variability between animals;^6–8^ related models connect early tumour shrinkage to survival in the clinic,^9^ and growth-rate analysis helps to design xenograft experiments.^10^ A model that describes the data it was fitted to need not predict a new arm or a later week. That has to be tested on data that were held out.

Shared data are the first obstacle: suitable public data are scattered. PDX Finder helps to find patient-derived xenograft models,^11^ and PDX-MI defines what should be reported about them.^12^ Gao and colleagues screened 62 treatments in about 1,000 patient-derived xenografts with one animal per model and treatment.^13^ These resources describe models and share responses. They define no task in which a model fitted to some arms or days of a study has to predict its other doses, its other schedules or its later course. Licensing is a second obstacle: the data behind published figures often come without an explicit licence, or under terms that forbid derivatives or commercial use, whereas reusable data need both a machine-readable structure and clear terms.^14^

Xenolith PX is built to ask these questions of any method in the same way. It holds 326 published studies from 75 articles in one format, with three prediction tasks on fixed splits, six simple references and a released scorer. Every value can be traced to its cell in a deposited file, every interpretation that a source does not state is written down, and the tables can be rebuilt from the original files. A datasheet documents the release.^15^ The authors also develop model-based methods. The benchmark records, study by study, whether a study was used in that work, and keeps an article-disjoint held-out set of studies that were not, the independent set. On it we scored three model-based methods of our own, each frozen before scoring. For the later course of a study, a neural network trained only on simulated studies was more accurate than an automated nlmixr2 reference workflow, set up by the authors, and than each simple reference, in size and in inhibition. Openhagen Engine, the authors’ modelling engine, predicted later sizes better than the nlmixr2 workflow and than each simple reference, and sizes at untested doses better than the simple references.

## Results

### 326 published studies in one format

Xenolith PX brings 326 published mouse tumour studies into one documented format (Fig. 1 and Table 1; Appendix B lists every study). A study is one tumour model in one experiment of one article. The studies come from 75 articles in 13 journals, published between 2017 and 2026, and test 155 compounds in 678 treated arms. Most use human cell lines (154) or patient-derived xenografts (91); the others use murine cell lines in immunodeficient hosts (17), syngeneic tumours (54) and transplants from genetically engineered mouse models (10). In 311 studies the volumes are given for every animal or tumour; 15 publish group means only. Two or more doses of one compound on one schedule are tested in 70 studies, and two or more schedules of one compound in 31. Drug concentrations accompany 24 studies (1,266 samples).

**Table 1.**
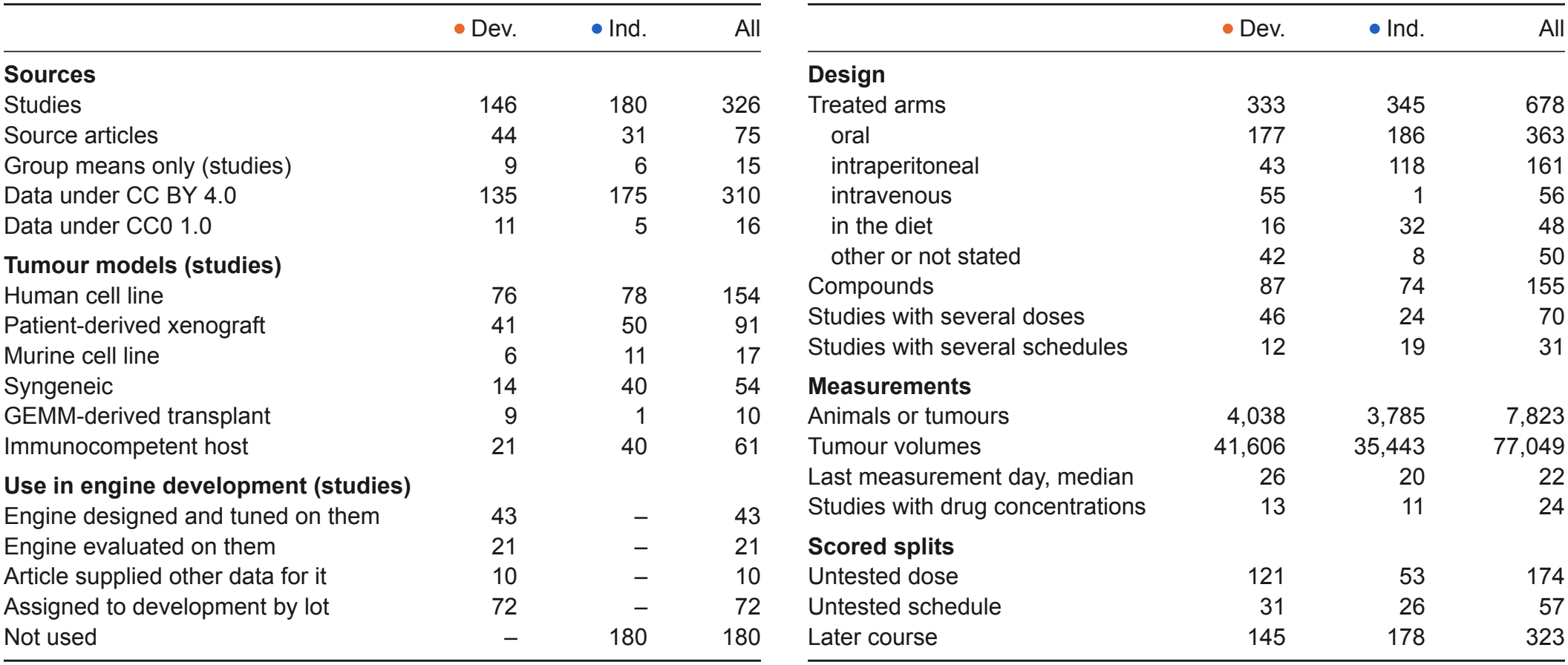
Composition of Xenolith PX and of its two study sets. Dev., development set, the studies used to develop Openhagen Engine, from an article that supplied such a study or other data for it, or assigned to development by lot; ind., independent set, all others. Their articles appeared in 2017–2026 and 2020–2026. A compound can occur in both sets. Animal counts of studies that publish group means are the stated group sizes.

**Figure 1.**
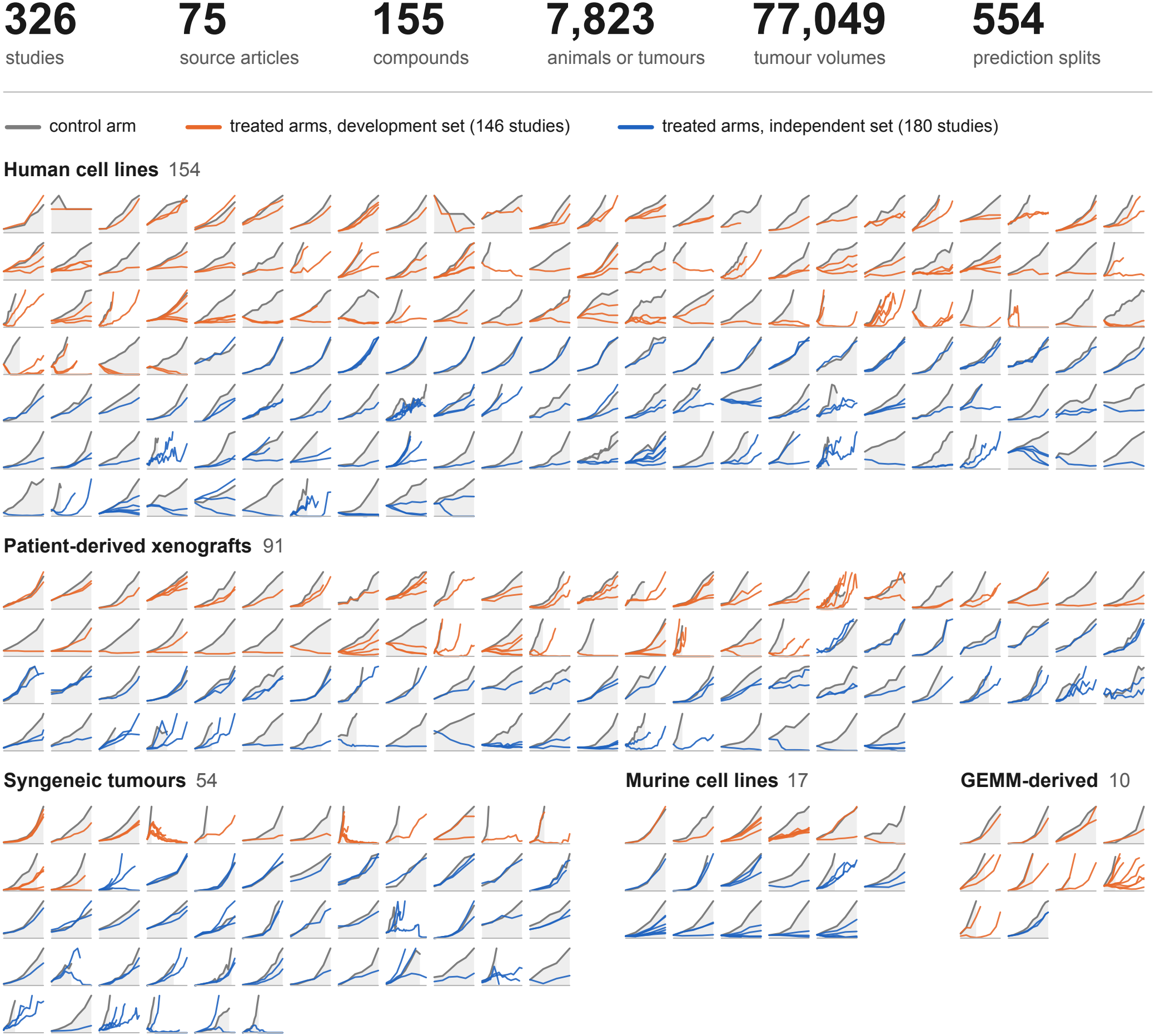
The 326 studies of Xenolith PX. Each panel is one study: tumour volume against time from the first dose, with the control arm in grey and every treated arm in the colour of its study set. The shading under the control curve only guides the eye. Lines are medians over animals on days on which at least half of the arm’s animals were measured, or published group means. Each panel is scaled to its own largest volume and follow-up, so shapes can be compared but not sizes. Within a tumour type and set, studies run from the weakest to the strongest response (smallest ratio of treated to control volume on the last shared day). GEMM, genetically engineered mouse model.

Every treated arm has a dosing record with its compound, dose, schedule and dosing days, and its route where the source states it. Every day is counted from the first dose. What a source does not state is recorded as a curation statement (3,826) or as a flag on the arms, animals or measurements it concerns (1,481; Appendix C). All source data carry a CC BY 4.0 or CC0 1.0 licence,^16, 17^ so they can be reused for any purpose, with attribution where the licence asks for it.

### Every value was checked against its source

No tumour volume and no drug concentration in the tables differs from the deposited cell it was read from. The authors curated the records with AI models, and every study was checked in two independent passes, the second auditing the first (Methods). The first pass made 1,606 findings about designs, metadata, missing companion data and the interpretation of measurements. The second re-examined 1,553 of them, confirmed 1,421, confirmed 129 in part, rejected 3, and added 132 of its own. Corrections and qualifications were applied by script, and the release logs each of them with the record before and after and the source location (1,036 rows). A last check with a separate file reader compared all 77,049 volumes and 1,266 concentration rows with the source files again and found no difference. No arm occurs twice. In 2 articles, 16 series equal another series of their article on every day; both are kept and flagged (Methods). The released code rebuilds the tables byte for byte from the 134 source files. In the authors’ own check of 60 records drawn by lot, each read from its source before our record was opened, no record was wrong; the one-sided 95% upper limit of the share of wrong records is 5%, and 7% for the 40 articles they come from (Methods; Appendix C, Table C4).

### Three questions, six simple references

Each task hides part of a study and asks a method to predict it from the rest (Fig. 2). In the dose task (leave-one-dose-out), each dose level of a compound is held out in turn. In the schedule task (leave-one-schedule-out), each schedule is. In the forecasting task (early-to-late), every arm is seen up to a cutoff day and the rest of the study is predicted. Together they give 554 scored splits.

**Figure 2.**
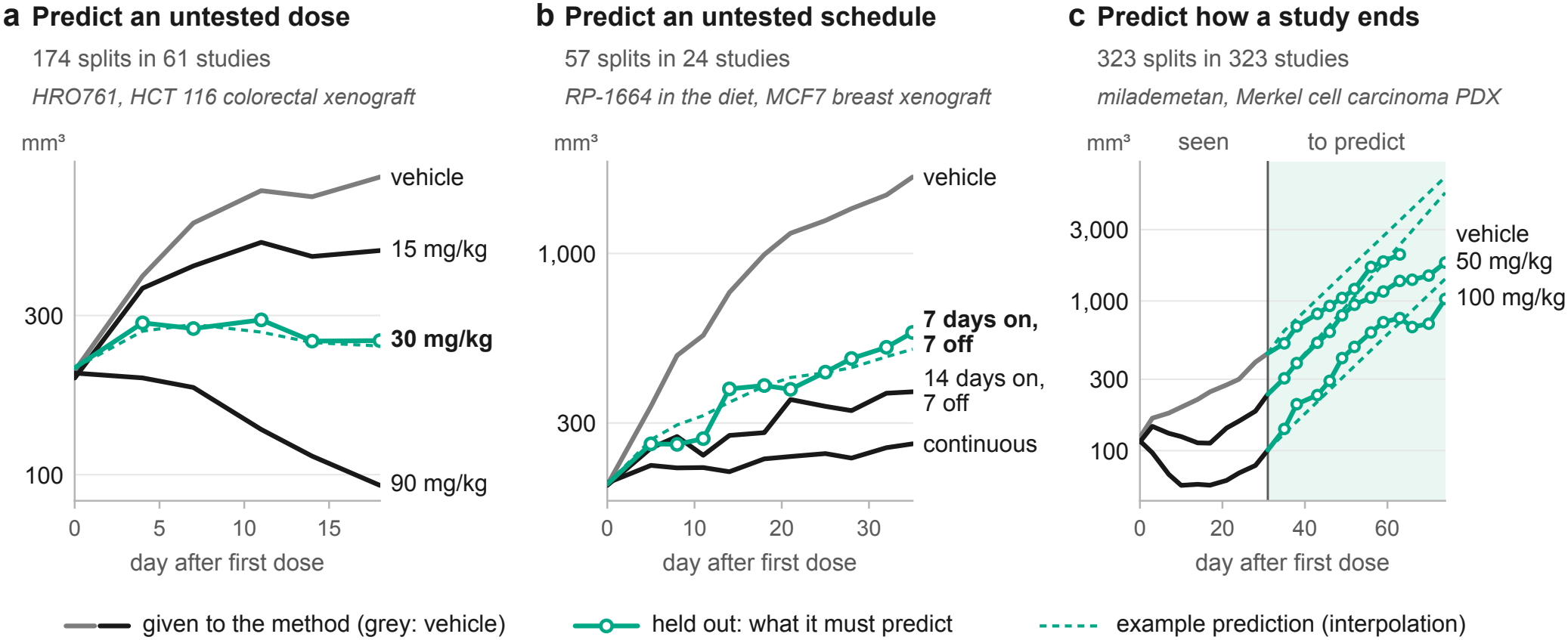
The three prediction tasks, on real studies. Lines are arm medians on a logarithmic volume scale. A method is given the grey and black curves and predicts the green ones; it also knows the dosing of every arm and the starting volumes of the held-out animals. **a**, One dose level is held out.^18^ **b**, One schedule is held out; all treated arms shown received 600 ppm of the compound in the diet,^19^ and a fourth arm given 300 ppm, which the method also sees, is not drawn. **c**, All arms are seen up to a cutoff day and every later measurement is predicted.^20^ Dashed lines are the predictions of interpolation, the simplest reference that uses dose. Its last-day error is 1.04-fold in **a** and 1.13-fold in **b**, which is better than its typical error over all studies (Fig. 3).

We ask four things of a prediction. The fold error is the ratio between predicted and observed median tumour volume on the last evaluable day, taken so that it is never below 1: an error of 1.5-fold is a prediction 1.5 times too high or too low. The inhibition error is the absolute difference in percent tumour growth inhibition (TGI), in percentage points. The rank correlation tells whether held-out arms are put in the right order of efficacy. The coverage tells how many observations fall inside the 90% prediction intervals. Every study counts once. A typical error is the median over studies, and rank correlation and coverage are means over studies, each with a 95% bootstrap interval. We call a difference between two methods resolved when its bootstrap intervals over studies and over articles both exclude zero (Appendix E, Tables E1 to E4).

Six simple references answer all three questions or one of them. Interpolation places a held-out arm between its neighbours in weekly dose and, in forecasting, extends the recent trend of each arm. Percent TGI also needs a predicted mean volume, and we show interpolation with two versions of it, a plain mean and the mean of a log-normal distribution, because neither is better throughout. The simple rules take the simplest answer to each question: interpolation for a dose, a straight line in weekly dose for a schedule, and an inhibition that stays as it was for the later course. A mixed-effects growth model gives each arm a growth rate and each animal its own deviation. A Gompertz curve per arm can only forecast. Growth only fits one curve to all animals and ignores treatment. Last observation carried forward predicts no further change. For ranking we add two rules that use nothing but dose, per administration (dose rule) or per week (weekly-dose rule), and a monotone regression of response on dose (isotonic regression).

### A development set and an independent set

Every study belongs to one of two fixed sets, and no article is in both. The development set holds 146 studies from 44 articles, and the independent set 180 studies from 31 articles (Table 1). The division answers a question that arises whenever developers of a method build a benchmark: which of the studies had they already used? Of the development studies, 43 served to design and tune Openhagen Engine, 21 to evaluate it during its development, 5 come from an article that supplied such data, and for 5 the drug concentrations of their article were used for a module of the engine. The other 72 were assigned to development by lot, by whole article and before their data had been curated, so that later work on the engine has open data of its own (Methods). The 180 independent studies were not used for it. Only results on the independent set can therefore support a claim about the engine. Other groups can use every study, or use the two sets in the same way, to develop a method on one and test it on the other.

The sets were formed mostly by use and not by chance, and they differ. The development set holds 121 of the 174 dose splits; the independent set holds most of the syngeneic tumours and comes from fewer articles. We therefore report each result of the simple references for both sets and for all studies together.

In Figs 3 to 5, orange is the development set and blue the independent set. The dose task has 41 development studies from 21 articles and 20 independent studies from 8. The schedule task has 11 and 13 studies, from 8 and 7 articles. The forecasting task has 145 development studies from 44 articles and 178 independent studies from 31. No parameter of a reference is estimated from other studies, so a difference between the two sets reflects the studies they hold and chance.

**Figure 3.**
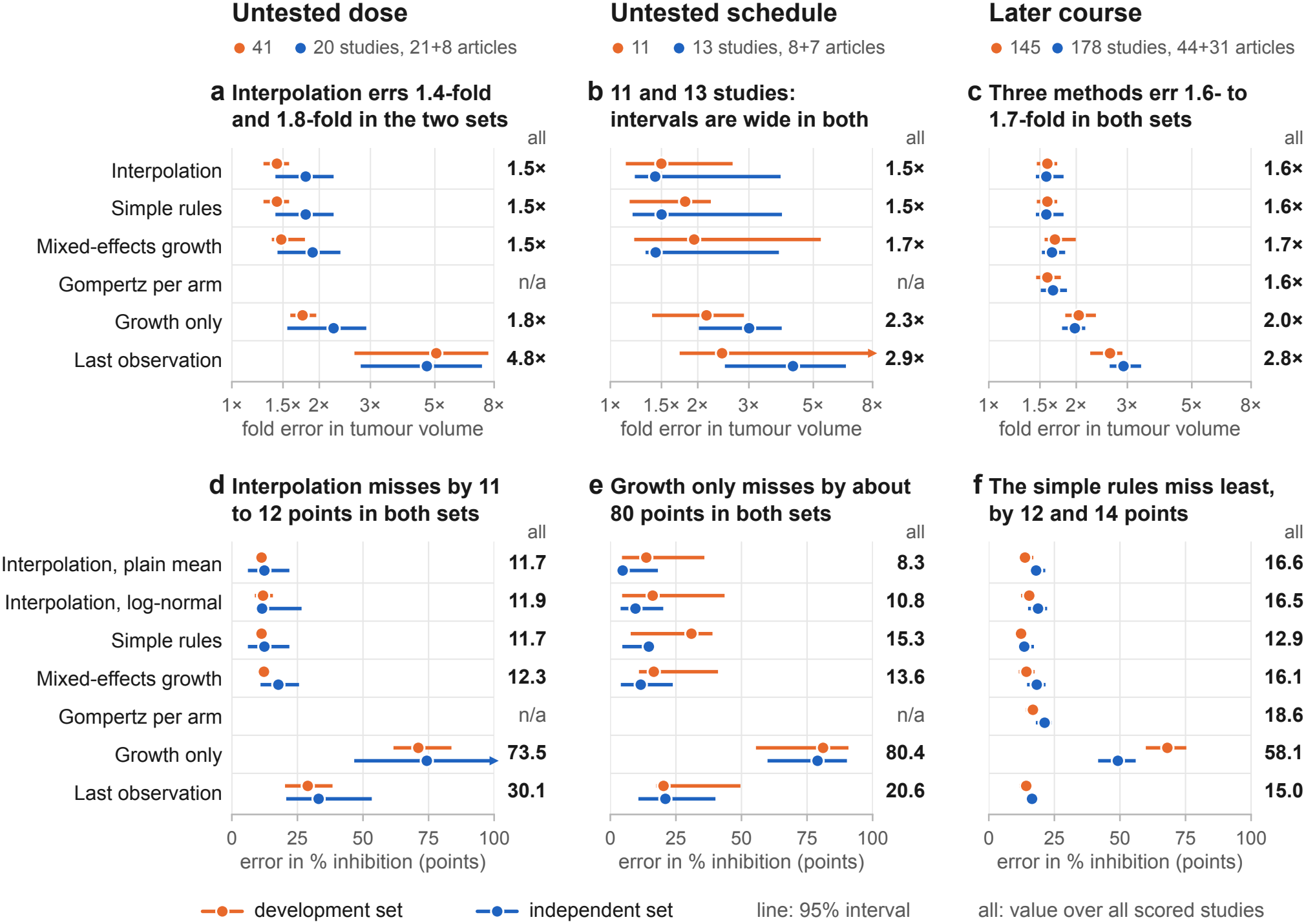
Accuracy of the simple references in the three tasks. **a**–**c**, Fold error of the median tumour volume on the last evaluable day (logarithmic axis). **d**–**f**, Absolute error in percent tumour growth inhibition. Each point is the median over the studies of one set, each study weighted equally, and each line its 95% bootstrap interval over studies; an arrowhead marks an interval that runs beyond the axis. Numbers on the right are the medians over all scored studies, every study counted once. Numbers at the top count the studies and articles of each set; in **f** only 142 and 168 studies have an inhibition that can be scored (Table D1). The two versions of interpolation differ in their mean volume only, and so only in **d**–**f.** n/a, the Gompertz curve needs early measurements of the arm it predicts. Last observation, last observation carried forward.

### Interpolation errs 1.5-fold at an untested dose, and 1.8-fold on independent studies

Interpolation had a typical error of 1.5-fold at a held-out dose and missed its inhibition by 11.7 points with the plain and 11.9 points with the log-normal mean (Fig. 3a,d and Table 2). The mixed-effects model was as accurate (1.5-fold and 12.3 points; no difference resolved). Only 37 of the 174 held-out doses lay between two tested ones, 6 of them in the independent set; there the error of interpolation was 1.3-fold (1.1 to 1.8). At the lowest dose it was 1.5-fold (1.3 to 1.7) and at the highest 1.6-fold (1.4 to 1.9; Appendix D, Table D6). Below the tested range interpolation can still use the control, placed one decade below the lowest dose; above it, the highest tested arm is simply carried on. Growth only was 1.8-fold off, and carrying the starting volume forward 4.8-fold.

**Table 2.**
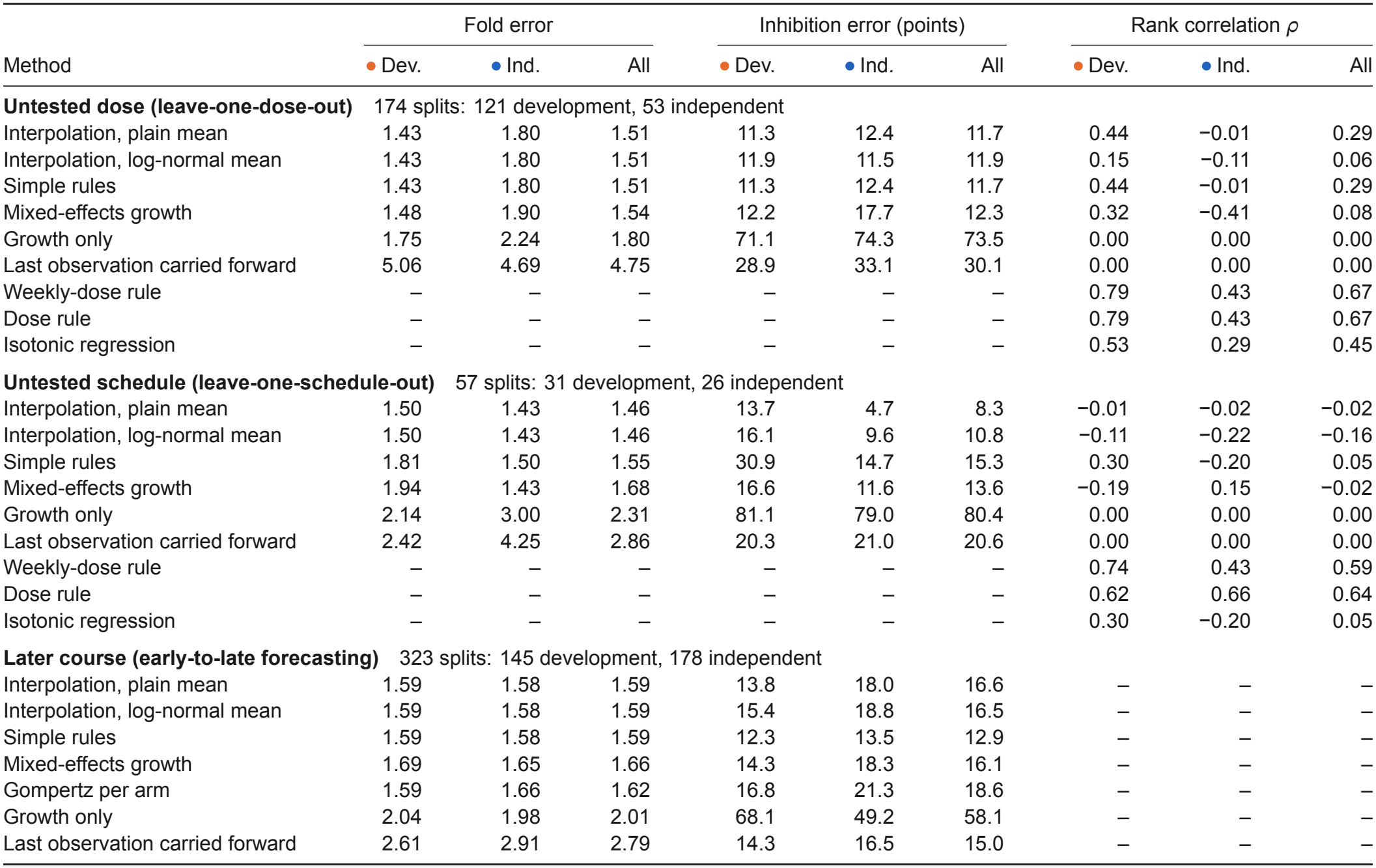
Accuracy and ranking of the simple references in the two study sets. Fold error and inhibition error (percentage points) are medians over studies, on the arms that every method predicted; the rank correlation *ρ* between predicted and observed efficacy is the mean over studies. Each study counts once. Dev., development set; ind., independent set. Dashes mark values that a method or task does not define. Intervals are in Appendix D, Table D3, and completion in Table D7.

|  | Fold error |  |  | Inhibition error (points) |  |  | Rank correlation *ρ* |  |  |
| Method | • Dev. | • Ind. | All | • Dev. | • Ind. | All | • Dev. | • Ind. | All |
|---|---|---|---|---|---|---|---|---|---|
| **Untested dose (leave-one-dose-out)** 174 splits: 121 development, 53 independent |  |  |  |  |  |  |  |  |  |
| Interpolation, plain mean | 1.43 | 1.80 | 1.51 | 11.3 | 12.4 | 11.7 | 0.44 | −0.01 | 0.29 |
| Interpolation, log-normal mean | 1.43 | 1.80 | 1.51 | 11.9 | 11.5 | 11.9 | 0.15 | −0.11 | 0.06 |
| Simple rules | 1.43 | 1.80 | 1.51 | 11.3 | 12.4 | 11.7 | 0.44 | −0.01 | 0.29 |
| Mixed-effects growth | 1.48 | 1.90 | 1.54 | 12.2 | 17.7 | 12.3 | 0.32 | −0.41 | 0.08 |
| Growth only | 1.75 | 2.24 | 1.80 | 71.1 | 74.3 | 73.5 | 0.00 | 0.00 | 0.00 |
| Last observation carried forward | 5.06 | 4.69 | 4.75 | 28.9 | 33.1 | 30.1 | 0.00 | 0.00 | 0.00 |
| Weekly-dose rule | – | – | – | – | – | – | 0.79 | 0.43 | 0.67 |
| Dose rule | – | – | – | – | – | – | 0.79 | 0.43 | 0.67 |
| Isotonic regression | – | – | – | – | – | – | 0.53 | 0.29 | 0.45 |
| **Untested schedule (leave-one-schedule-out)** 57 splits: 31 development, 26 independent |  |  |  |  |  |  |  |  |  |
| Interpolation, plain mean | 1.50 | 1.43 | 1.46 | 13.7 | 4.7 | 8.3 | −0.01 | −0.02 | −0.02 |
| Interpolation, log-normal mean | 1.50 | 1.43 | 1.46 | 16.1 | 9.6 | 10.8 | −0.11 | −0.22 | −0.16 |
| Simple rules | 1.81 | 1.50 | 1.55 | 30.9 | 14.7 | 15.3 | 0.30 | −0.20 | 0.05 |
| Mixed-effects growth | 1.94 | 1.43 | 1.68 | 16.6 | 11.6 | 13.6 | −0.19 | 0.15 | −0.02 |
| Growth only | 2.14 | 3.00 | 2.31 | 81.1 | 79.0 | 80.4 | 0.00 | 0.00 | 0.00 |
| Last observation carried forward | 2.42 | 4.25 | 2.86 | 20.3 | 21.0 | 20.6 | 0.00 | 0.00 | 0.00 |
| Weekly-dose rule | – | – | – | – | – | – | 0.74 | 0.43 | 0.59 |
| Dose rule | – | – | – | – | – | – | 0.62 | 0.66 | 0.64 |
| Isotonic regression | – | – | – | – | – | – | 0.30 | −0.20 | 0.05 |
| **Later course (early-to-late forecasting)** 323 splits: 145 development, 178 independent |  |  |  |  |  |  |  |  |  |
| Interpolation, plain mean | 1.59 | 1.58 | 1.59 | 13.8 | 18.0 | 16.6 | – | – | – |
| Interpolation, log-normal mean | 1.59 | 1.58 | 1.59 | 15.4 | 18.8 | 16.5 | – | – | – |
| Simple rules | 1.59 | 1.58 | 1.59 | 12.3 | 13.5 | 12.9 | – | – | – |
| Mixed-effects growth | 1.69 | 1.65 | 1.66 | 14.3 | 18.3 | 16.1 | – | – | – |
| Gompertz per arm | 1.59 | 1.66 | 1.62 | 16.8 | 21.3 | 18.6 | – | – | – |
| Growth only | 2.04 | 1.98 | 2.01 | 68.1 | 49.2 | 58.1 | – | – | – |
| Last observation carried forward | 2.61 | 2.91 | 2.79 | 14.3 | 16.5 | 15.0 | – | – | – |

The typical error in volume was larger on the independent studies: 1.8-fold for interpolation (1.4 to 2.2), against 1.4-fold (1.3 to 1.6) on the development studies. On the independent studies, the lead of interpolation over growth only is not resolved in fold error, although it is large and resolved in inhibition (12.4 against 74.3 points; Table E3). Part of the difference between the sets may lie in the question: 89% of the independent dose splits hold out the lowest or highest dose, against 74% in the development set.

### Untested schedules: similar errors, much less certainty

A held-out schedule was predicted with a typical error of 1.5-fold by interpolation, 1.5-fold by the simple rules and 1.7-fold by the mixed-effects model, much like a held-out dose, but with far less certainty (Fig. 3b,e). The interval of interpolation runs from 1.2- to 3.0-fold. With 24 studies from 15 articles, no difference in fold error between interpolation and any other reference is resolved. The same holds for the inhibition error of the references that use dose, although their values differ: 13.7 and 4.7 points in the two sets for interpolation with the plain mean, 16.1 and 9.6 with the log-normal mean, and 30.9 and 14.7 for the simple rules. What is resolved, in both sets, is the cost of ignoring treatment: growth only missed inhibition by 80.4 points.

### Forecasts err 1.6-fold in both sets

In forecasting, where nearly every study can be used, the two sets agree (Fig. 3c). Interpolation was 1.6-fold off on the development studies (1.5 to 1.7) and 1.6-fold on the independent ones (1.5 to 1.8). The Gompertz curve per arm (1.6-fold over all studies) and the mixed-effects model (1.7-fold) did as well, with no resolved difference. Growth only, which ignores treatment, was 2.0-fold off, and carrying the last volume forward 2.8-fold; both are clearly worse in both sets. Without the article whose series share long runs of equal readings, the error of interpolation on the independent studies is 1.7-fold (1.5 to 1.9), and its lead over growth only is then not resolved (Appendix D, Table D5). Leaving out any one of the 31 articles moves the error between 1.47- and 1.73-fold (Fig. D2).

The inhibition error tells a different story (Fig. 3f). The simple rule that inhibition stays as it was had the smallest error in both sets (12.3 and 13.5 points). Its lead over interpolation, which misses inhibition by 18.0 points on the independent studies although its volumes are the same, is resolved on the independent studies and over all studies. Even carrying every volume forward, which misses the volumes badly, came close (15.0 points over all studies). The contrast between treated and control arms at the cutoff tends to persist while the volumes keep changing. A method can score well on inhibition without knowing how large the tumours will be.

### Ranking by dose is a strong rule, but not everywhere

For choosing a dose, the order of the arms can matter more than their volumes. On the development studies, the rule that more drug works better put held-out doses in order with a rank correlation of 0.79 (0.61 to 0.94), ahead of every fitted method (Fig. 4a). On the independent studies the same rule reached 0.43 (0.03 to 0.80): better than chance, but not by much, and no fitted reference was better than chance there. The mixed-effects model even tended to order the doses the wrong way round (−0.41; −0.80 to −0.01). For schedules, the dose rule scored 0.62 and 0.66 in the two sets and the weekly-dose rule 0.74 and 0.43, and no fitted method had an interval above zero in either set (Fig. 4b).

**Figure 4.**
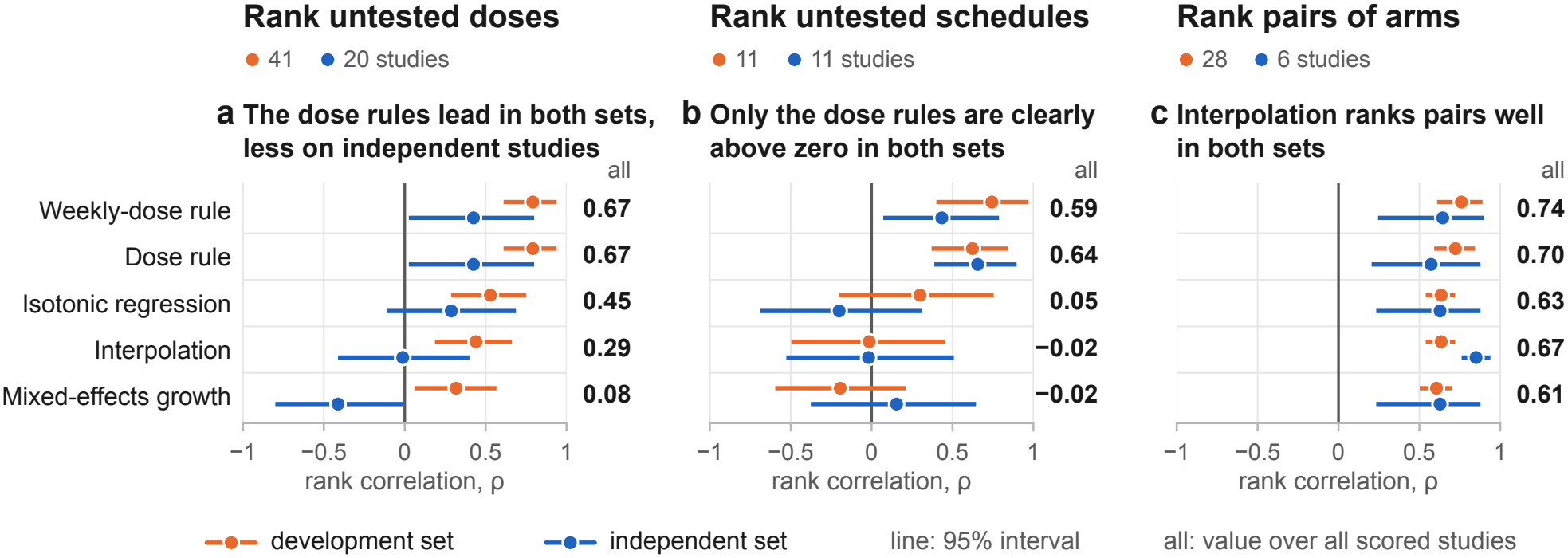
Ranking of held-out arms. Spearman correlation between predicted and observed efficacy. **a**,**b**, Arms held out one at a time, each predicted by its own fit. **c**, Pairs of arms of one compound held out together and predicted by one fit, in the 34 studies with three or more treated arms of a compound. Each point is the mean over the studies of one set, each study weighted equally, with its 95% bootstrap interval over studies; numbers on the right are the means over all studies. Growth only and last observation carried forward predict no difference between held-out arms and score zero by construction. In **b**, one study compares doses in different units and cannot be ranked. The independent set holds only 6 studies in **c**.

The fitted methods failed where only two doses were tested. Interpolation had a rank correlation of 0.03 there and the mixed-effects model of −0.23, against 0.76 and 0.64 with three or more doses. Two doses are the case in 43 of the 69 sets of doses that can be ranked (19 of 24 in the independent set). With two doses the rank correlation can only be +1 or −1, and each dose is predicted by a fit that never saw it. Two such fits can put the doses in the wrong order even when each of them is strictly increasing in dose, which a single fit cannot (Appendix F, F.5). Interpolation did so in 12 of 43 sets with two doses, although the lower dose really worked better in only 9. When two arms were held out together and predicted by one fit, it reversed the dose order in 2 of 153 pairs. Such pairs, from the 34 studies with three or more treated arms of a compound, were ranked well: 0.67 by interpolation, 0.61 by the mixed-effects model and 0.63 by isotonic regression, against 0.74 for the weekly-dose rule (Fig. 4c). On these pairs the lead of the weekly-dose rule over isotonic regression and the mixed-effects model is resolved over all studies; its lead over interpolation is resolved on the development studies only (Table E4).

### Prediction intervals hold too few observations

None of the references reached its nominal coverage in any task (Fig. 5). Intervals meant to hold 90% of the observations held 70%, 64% and 61% for interpolation in the dose, schedule and forecasting tasks, and 76%, 76% and 75% for the mixed-effects model, whose advantage is resolved over all studies in every task. Growth only came closest for doses and schedules because its intervals are wide, 10.5-fold and 11.0-fold from the lower to the upper limit, against 3.7-fold and 4.9-fold for interpolation (Appendix D, Fig. D1). The interval score charges for both width and misses, and its mean is the proper measure for a comparison.^21^ Over all studies it was 4.9 for interpolation, 4.9 for the mixed-effects model and 4.8 for growth only at an untested dose, with no difference resolved. In forecasting it was 8.7, 8.8 and 10.1, and only the lead of interpolation over growth only is resolved (Table D8).

**Figure 5.**
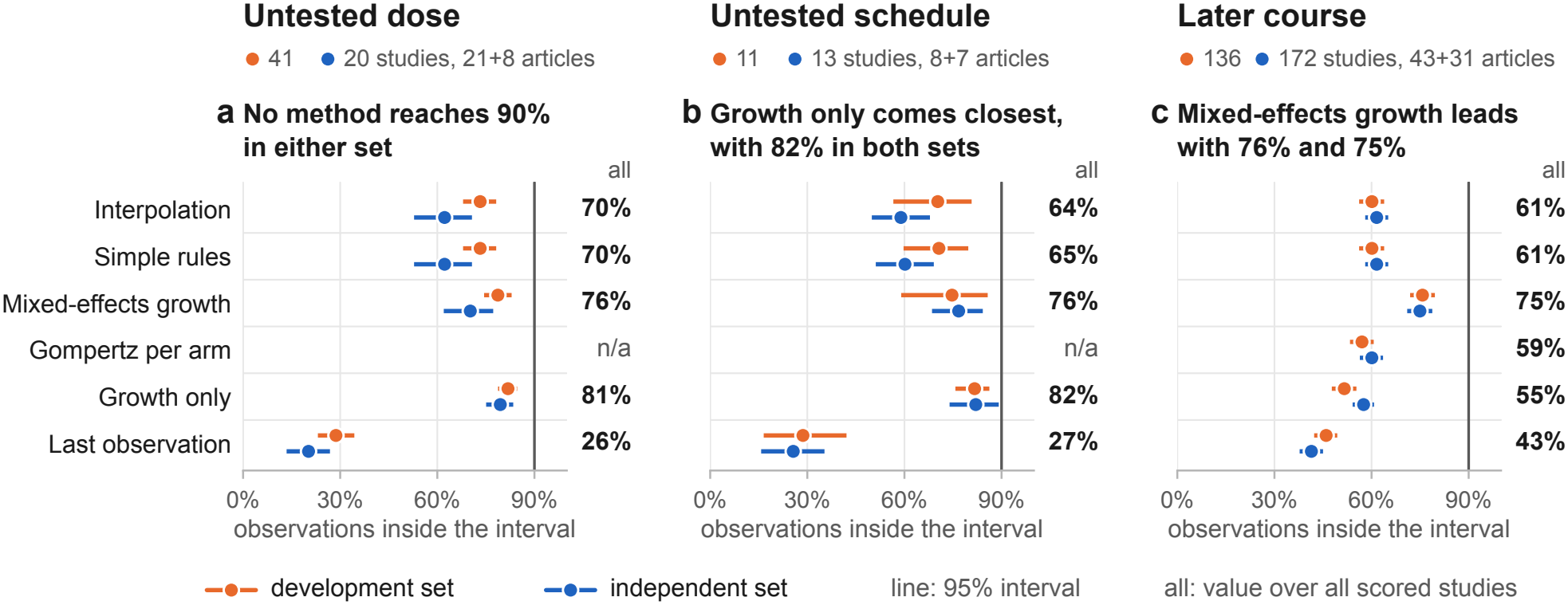
Coverage of the 90% prediction intervals. Share of the scored observations that fall inside the interval for a new animal; the vertical line marks the nominal 90%. Each point is the mean over the studies of one set, each study weighted equally, with its 95% bootstrap interval over studies; numbers on the right are the means over all scored studies. Studies that publish group means only are not scored for coverage.

### Model-based methods: more accurate forecasts of the later course

We tested three model-based methods of our own on the 180 studies of the independent set (31 articles, 257 splits), each frozen before any of its scores on these studies was read: Openhagen Engine, an automated nonlinear mixed-effects workflow; the network, a neural network trained only on simulated studies; and an automated nlmixr2 reference workflow,^22, 23^ set up by the authors and called the nlmixr2 workflow below (Methods). Each method was asked every question and is scored on its own answers.

In this comparison every article counts once, because studies of one article share a laboratory and often their control animals. A prediction is close enough if its size, the median tumour volume on the last day on which at least half of the arm is measured, is within 1.5-fold, or its inhibition within 10 points; a missing prediction is not close enough. A difference is settled if its 95% interval over articles excludes zero, under the further conditions set out in Methods.

For the later course, the network was more accurate than the nlmixr2 workflow and than each simple reference, in size and in inhibition (Fig. 6a,d, Table 3; Fig. 7 shows four of its forecasts, drawn at random). Its sizes were close enough in 48% of the arms, against 37% for the nlmixr2 workflow (difference +11 points, +1 to +20) and 39% for each simple reference, and its inhibitions in 43%, the highest share of any method, against 30% (+13 points, +1 to +24) and at most 35%, the share of the simple rules (+8 points, +2 to +14; Table G1). Its average errors were smaller too: 1.92-fold against 2.48-fold for the nlmixr2 workflow and 2.67-fold for the simple rules, and 15.9 points against 22.0 and 18.1. The benchmark’s own scores, which count every study once, give the same result: a fold error of 1.43 against 1.66 and an inhibition error of 11.9 against 16.2 points for the nlmixr2 workflow, both resolved (Table G6). None of the further analyses of Table G3 changes its results against the nlmixr2 workflow. Its inhibitions were also close enough more often than the engine’s (+16 points, +9 to +25), and its sizes as often. On the question fixed in advance for the network’s test (Methods), the average of network and engine was better than the engine alone in inhibition (+10 points, +4 to +19), with no difference in size settled.

**Table 3.** Model-based methods and simple references on the independent set. Every article counts once. Answered, percent of the held-out arms with a predicted size and with a predicted inhibition. Close, percent of the arms predicted close enough: size within 1.5-fold, inhibition within 10 points; an arm without an answer is not close enough. Typical and average, the median and the mean of the absolute errors (size as a fold error, inhibition in points) on the arms that all methods answered. Coverage, percent of the observations inside the 90% prediction interval and, in parentheses, its width from the lower to the upper limit, as a factor. The average of network and engine has no prediction interval. The differences with their intervals are in Fig. 6 and Tables G1 and G2.

|  |  | Size |  |  | Inhibition |  |  |  |
| Method | Answered | Close | Typical | Average | Close | Typical | Average | Coverage |
|---|---|---|---|---|---|---|---|---|
| **Later course** (178 studies from 31 articles; 512 arms scored for size, 313 for inhibition) |  |  |  |  |  |  |  |  |
| Network | 100, 100 | 48 | 1.53 | 1.92 | 43 | 13.2 | 15.9 | 86 (6.1) |
| Authors’ engine | 98, 90 | 48 | 1.55 | 1.96 | 27 | 16.8 | 24.5 | 83 (9.2) |
| Average of network and engine | 98, 90 | 48 | 1.55 | 1.85 | 37 | 14.8 | 19.2 | no prediction interval |
| nlmixr2 workflow | 100, 100 | 37 | 1.73 | 2.48 | 30 | 17.9 | 22.0 | 64 (4.4) |
| Interpolation, plain mean | 100, 100 | 39 | 1.79 | 2.67 | 30 | 18.0 | 193.3 | 57 (3.5) |
| Interpolation, log-normal | 100, 93 | 39 | 1.79 | 2.67 | 29 | 19.2 | 205.8 | 57 (3.5) |
| Simple rules | 100, 100 | 39 | 1.79 | 2.67 | 35 | 14.5 | 18.1 | 57 (3.5) |
| **Untested dose** (20 studies from 8 articles; 53 arms scored for size, 53 for inhibition) |  |  |  |  |  |  |  |  |
| Network | 100, 100 | 53 | 1.44 | 2.14 | 40 | 10.9 | 15.6 | 86 (6.5) |
| Authors’ engine | 100, 98 | 46 | 1.58 | 1.89 | 48 | 11.1 | 133.0 | 88 (8.5) |
| Average of network and engine | 100, 98 | 39 | 1.56 | 1.96 | 42 | 18.4 | 72.8 | no prediction interval |
| nlmixr2 workflow | 100, 100 | 49 | 1.36 | 1.60 | 62 | 7.8 | 14.7 | 74 (4.8) |
| Interpolation, plain mean | 94, 100 | 30 | 1.86 | 2.41 | 45 | 8.1 | 13.6 | 62 (3.6) |
| Interpolation, log-normal | 94, 100 | 30 | 1.86 | 2.41 | 47 | 13.6 | 17.8 | 62 (3.6) |
| Simple rules | 94, 100 | 30 | 1.86 | 2.41 | 45 | 8.1 | 13.6 | 62 (3.6) |
| **Untested schedule** (13 studies from 7 articles; 37 arms scored for size, 37 for inhibition) |  |  |  |  |  |  |  |  |
| Network | 100, 100 | 30 | 2.25 | 6.75 | 34 | 12.0 | 14.7 | 63 (10.1) |
| Authors’ engine | 100, 95 | 36 | 2.38 | 2.37 | 42 | 9.3 | 20.7 | 84 (18.5) |
| Average of network and engine | 100, 95 | 38 | 2.29 | 3.48 | 41 | 10.7 | 15.3 | no prediction interval |
| nlmixr2 workflow | 100, 100 | 38 | 1.70 | 2.47 | 39 | 12.0 | 17.5 | 58 (5.2) |
| Interpolation, plain mean | 92, 100 | 40 | 3.36 | 2.65 | 45 | 11.1 | 13.0 | 62 (6.4) |
| Interpolation, log-normal | 92, 100 | 40 | 3.36 | 2.65 | 37 | 14.7 | 16.7 | 62 (6.4) |
| Simple rules | 92, 100 | 42 | 1.60 | 2.16 | 37 | 15.8 | 15.5 | 64 (6.4) |

**Figure 6.**
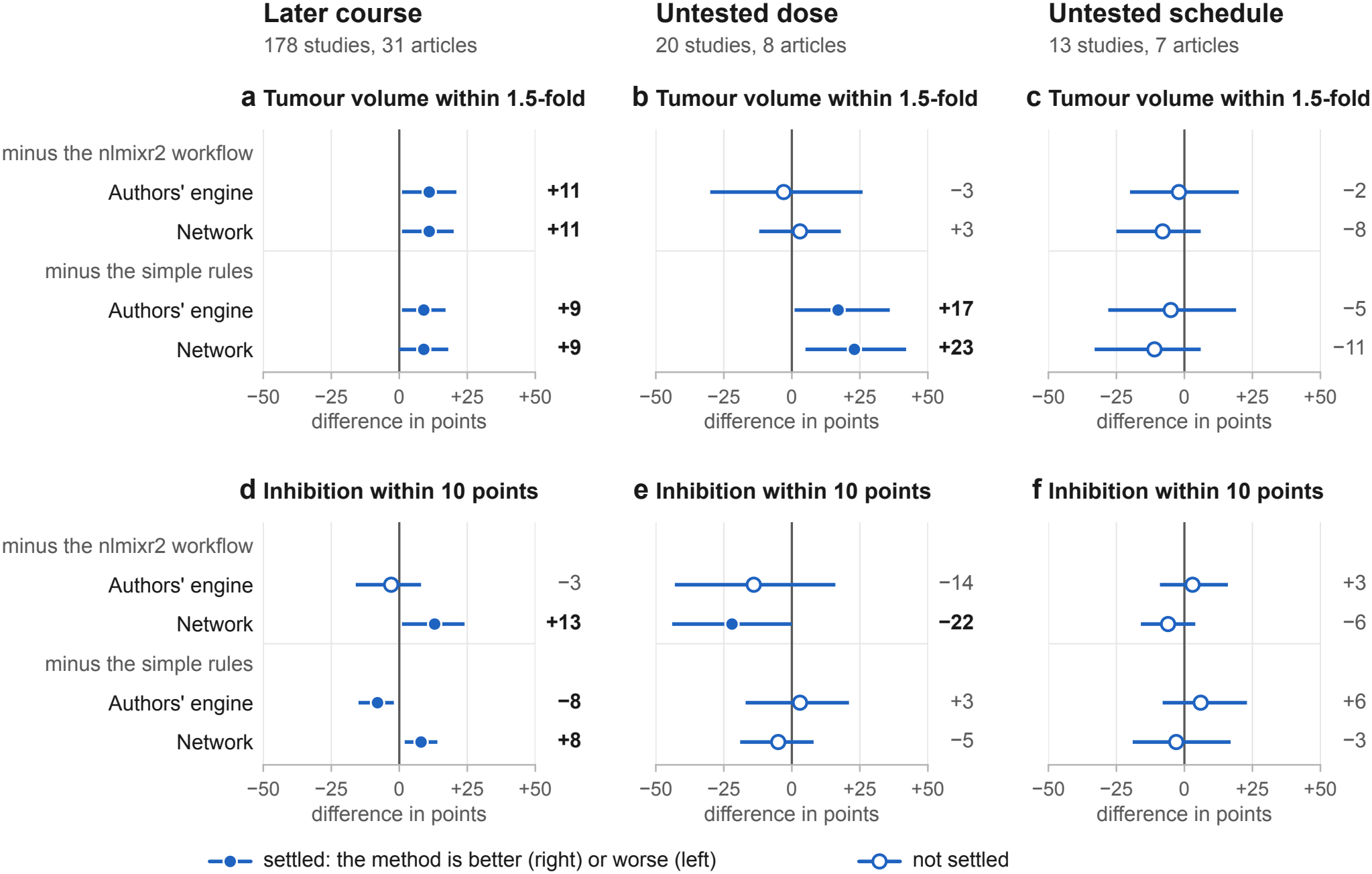
How much more or less often the model-based methods come close enough than the nlmixr2 workflow and the simple rules, on the independent set. **a–c**, Share of held-out arms whose size (median tumour volume on the last day with at least half of the arm measured) is predicted within 1.5-fold. **d–f**, Share whose percent inhibition is predicted within 10 points. Marks, the share of the method in the row minus that of the nlmixr2 workflow (upper half of each panel) or of the simple rules (lower half), in percentage points; every article counts once; lines, 95% intervals over articles. Right of zero the method in the row is better.

**Figure 7.**
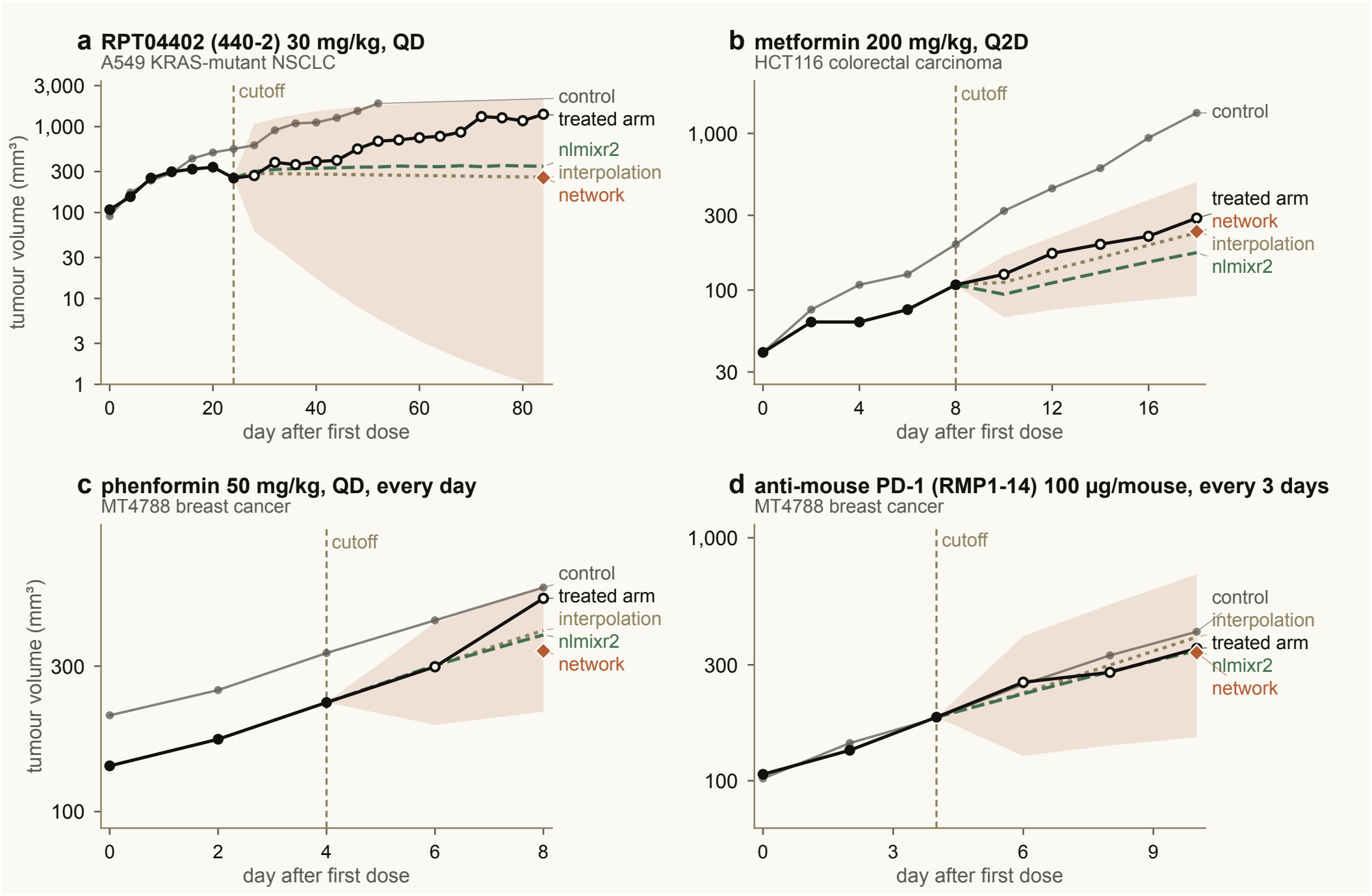
What a forecast looks like. Four studies of the independent set, drawn at random (seed 20261210) among the studies of the forecasting task with per-animal volumes in mm^3^, and in each one treated arm drawn the same way; the rule is fixed in the figure script, before plotting. Lines join medians over animals on days with at least half of the arm measured (logarithmic axis); filled points were given to the methods, open points had to be predicted, and the dashed line marks the cutoff. Terracotta, the network’s 90% prediction interval at every later visit and its predicted median (diamond) on the scored day, the only day for which it gives a median; sage, the nlmixr2 workflow’s predicted median; sand, that of interpolation; grey, the control arm. Frozen predictions of 8 December 2026.

The engine also predicted later sizes better than the nlmixr2 workflow and than each simple reference. Its sizes were close enough in 48% of the arms (+11 points against the nlmixr2 workflow, +1 to +21; +9 points against each simple reference, +1 to +17), its average size error was 1.96-fold, and its fold error in the benchmark’s own scores was 1.45 against 1.66, resolved. Its lead over the nlmixr2 workflow holds in all the further analyses of Table G3 but one: without the article whose series share long runs of equal readings it is not settled. Its inhibitions were worse than those of the simple rule that inhibition stays as it was: 27% were close enough, against 35% (−8 points, −15 to −2), and its average error was 24.5 points, against 18.1. The engine gave an inhibition for 90% of the arms; with the others taken from its mean curves, the difference from the simple rule is −4 points (−12 to +3).

### Model-based methods at untested doses and schedules

At an untested dose the engine predicted sizes close enough in 46% of the arms, more often than each simple reference (30%; +17 points against the simple rules, +1 to +36), with a typical fold error of 1.58 against 1.86 (Fig. 6b). The simple references gave no size for 3 of the 53 arms; without these arms the difference is not settled (an analysis made after the result was known). The network’s sizes there were close enough in 53%, also more often than each simple reference (+23 points against the simple rules, +5 to +42).

Against the nlmixr2 workflow the engine has no settled difference at untested doses or schedules, in size or in inhibition (Fig. 6b,c,e,f). At an untested dose the nlmixr2 workflow came close enough in 49% of the sizes and 62% of the inhibitions; the engine’s inhibitions were close enough in 48% (−14 points, −43 to +16), with a typical error of 11.1 points. At an untested schedule the engine’s sizes and inhibitions were close enough in 36% and 42%, against 38% and 39%. The network’s sizes at an untested dose have no settled difference from those of the nlmixr2 workflow, its inhibitions there were worse (40%), and its sizes at untested schedules were off by 6.75-fold on average.

The engine put untested doses in a worse order than the nlmixr2 workflow. Its rank correlation over 20 studies was −0.39, against +0.35 (difference −0.74, −1.23 to −0.28; Table G5); that of the network was +0.06, and that of the dose rule, which uses nothing but dose, 0.43. When two arms of a compound were held out together and predicted by one fit, the engine ordered them well: a rank correlation of 0.83 on 41 pairs in 6 studies, with its predicted best arm the observed best in 92% of them, against 0.85 for interpolation and 0.64 for the weekly-dose rule (Table G7). Whether an untested dose reaches 60% inhibition is settled by the experiment for 42 doses from 8 articles. The engine answered 39 of these questions correctly, the nlmixr2 workflow 36, interpolation 39 and the nearest tested dose 35. With fewer than 10 articles this result is descriptive (Appendix G).

### Prediction intervals, and how close a repeat comes

The 90% prediction intervals of the engine and of the network came nearest to their nominal level: those of the engine at untested doses and schedules, those of the network in the later course. The engine’s held 88% of the observations at untested doses, 84% at untested schedules and 83% in the later course; the network’s held 86% in the later course and 86% at untested doses. The nlmixr2 workflow held 74%, 58% and 64%, and the simple references 57 to 64%. The intervals of the engine and the network are also wider: 8.5-, 18.5- and 9.2-fold from the lower to the upper limit for the engine and 6.1-fold for the network in the later course, against 4.8-, 5.2- and 4.4-fold for the nlmixr2 workflow. No method came close enough as often as a repeat of the same experiment would. For the later course a repeat would be close enough in 79% of the treated arms with at least 3 animals in size and in 56% in inhibition; the highest shares of any method on these arms were those of the engine in size, 42%, and of the network in inhibition, 43% (Table G4).

### A strict prospective forecasting test

In the forecasting task the cutoff depends on the follow-up, and every method sees the whole dosing calendar. The strict prospective test, run once from a written protocol (Methods), removes both: every method forecast from the last visit on or before day 14 after the first dose, knowing only the dosing up to then, the sizes and inhibitions of days 21, 28 and 35 (Table 4). Sizes could be scored for 517 pairs of arm and horizon in 100 studies from 22 articles of the independent set, and inhibitions for 257 in 74 studies from 19 articles. The median arm lost no animals between the cutoff and the horizon, except treated arms at +21 days, which lost 10%. Every method comes close enough more often than in the forecasting task because the horizons are shorter; the test is read through the differences between methods.

**Table 4.**
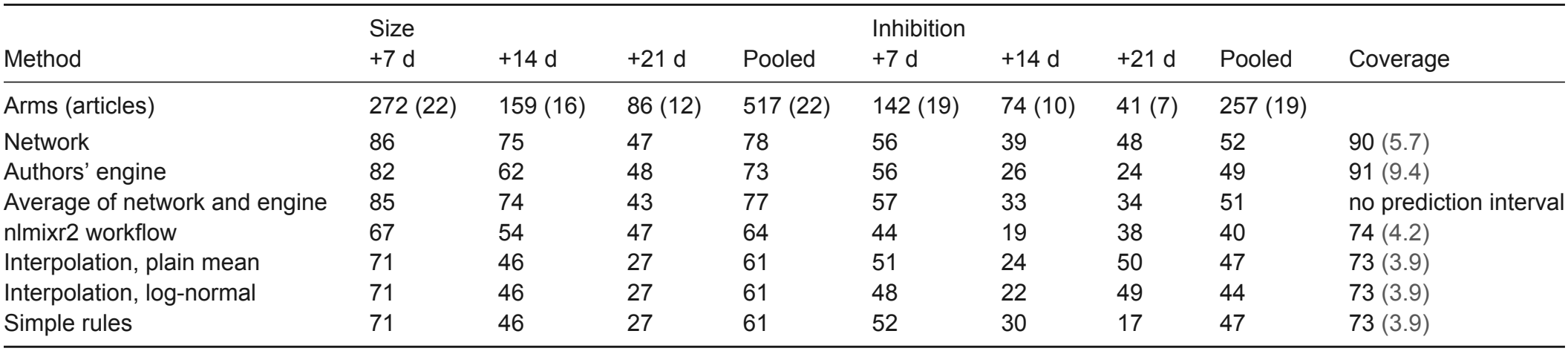
Strict prospective test: how often each method comes close enough, by horizon. Percent of the arms predicted close enough, every article counted once: size within 1.5-fold, inhibition within 10 points, at +7, +14 and +21 days after day 14 and pooled; a missing prediction is not close enough. Coverage, percent of the observations inside the 90% prediction interval and, in parentheses, its width from the lower to the upper limit, as a factor. The differences with their intervals are in Fig. 8.

The network predicted 78% of the sizes within 1.5-fold, the engine 73%, the nlmixr2 workflow 64% and the simple references, which share their volumes in forecasting, 61%. The network was better than the nlmixr2 workflow, by +15 points (+5 to +25) and with a smaller average error, 1.37-fold against 1.63-fold, and better than each simple reference, by +17 points (lower 95% limits +8). The engine’s leads, +10 points over the nlmixr2 workflow (−0 to +22) and +12 over the simple references, are not settled.

In inhibition the network came within 10 points in 52% of the arms, the engine in 49%, the nlmixr2 workflow in 40%, and the simple references in 47% (interpolation with the plain mean), 47% (the simple rules) and 44% (interpolation with the log-normal mean). The network was better than the nlmixr2 workflow, by +12 points (+0 to +23); its differences from the simple references, and all of the engine’s in inhibition, are not settled. The nlmixr2 workflow’s average inhibition error of 2,284 points comes from runaway extrapolations: 19 predictions in 6 articles are more than 100 points off, the largest in one study (trametinib with navitoclax in WM4339), and its typical error is 16.6 points. By horizon (Fig. 8), the network’s sizes were better than those of each simple reference at every horizon, whereas in inhibition the differences were mixed and settled only at +14 days, against both versions of interpolation, and at +21 days, against the simple rules.

**Figure 8.**
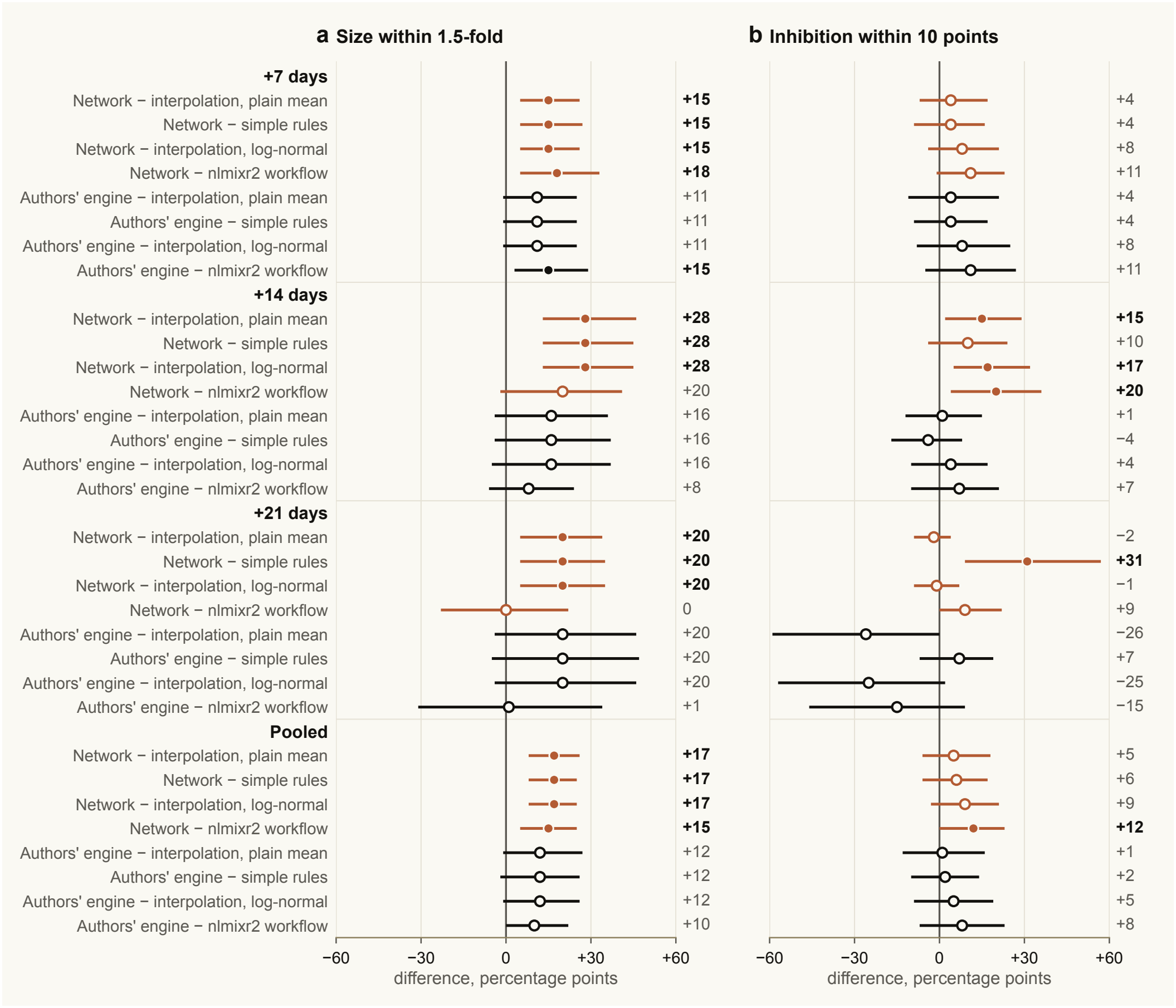
Strict prospective test, by horizon. The network and the engine minus each simple reference and minus the nlmixr2 workflow in the share of sizes within 1.5-fold (**a**) and of inhibitions within 10 points (**b**), at +7, +14 and +21 days after day 14 (days 21, 28 and 35 after the first dose) and pooled, in percentage points; lines, 95% intervals over articles; a filled point is settled.

The 90% prediction intervals of the engine held 91% of the observations at a width of 9.4-fold and those of the network 90% at 5.7-fold, against 74% at 4.2-fold for the nlmixr2 workflow and 73% at 3.9-fold for the simple references.

## Discussion

Inside the design of a study, simple methods already do well. A dose between two tested doses could be read off its neighbours to within 1.3-fold, with an inhibition error of 8.5 points, although few independent studies allow this test (5 against 20). A growth inhibition model that is used to fill such a gap should be compared with interpolation on held-out arms.

Outside the design, the questions become harder and the answers less stable. Held-out doses at either end of the tested range, taken together, were predicted with a typical error of 1.6-fold, held-out schedules with an uncertainty that reaches to 3.0-fold, and the later course of a study with a typical error of 1.6-fold. New schedules, intermittent regimens and higher doses are what mechanistic exposure–response models are meant to handle. On the independent studies the engine predicted sizes at untested doses within 1.5-fold more often than the simple references, and no difference from the nlmixr2 workflow is settled there.

For dose selection, the reference to beat is often dose itself. On the development studies, where more drug usually worked better, no fitted method ordered doses as well as that rule. On the independent studies the rule was much weaker, and no fitted method did better. The engine ordered arms of a compound well when one fit predicted them together, but worse than the nlmixr2 workflow when each untested dose had a fit of its own. A useful model has to add what the rule cannot: a plateau of the effect, a difference between schedules at equal weekly dose, or a response that falls again at high dose. Studies with three or more arms of a compound are the place to look for this, because two doses give a fitted method too little to rank with.

For the later course, the network and the engine both predicted tumour sizes better than the nlmixr2 workflow and the simple references, and the network, which had only seen simulated studies, also predicted inhibition better than both. A forecast of this kind can help to judge a running study before it ends. In the strict prospective test, which forecasts from day 14 with only the dosing known then, the network was again more accurate in size than the nlmixr2 workflow and each simple reference. One limit applies: all the methods come from us, the nlmixr2 workflow included, and a modeller who looks at each study could do better than a workflow that runs by itself.

The results also warn against judging by one number. In forecasting, the simplest assumption about inhibition, that it stays as it is, gave the smallest inhibition error of the simple references. Wide intervals cover more observations but give little guidance for choosing a dose or sizing a study. Accuracy should be reported for volumes and for inhibition, and coverage together with width and a proper score. The quantity itself needs care too: percent TGI computed from mean volumes is undefined for any model whose mean volume is infinite, such as exponential growth with log-normal variability between animals, whereas the inhibition that an experiment of a given size would measure has a median and a range for every such model (Appendix F).

A benchmark made by the developers of a method needs its own safeguard; here it is the independent set. It is strict about evidence, at the price of size: the independent set offers 53 dose splits from 8 articles and 26 schedule splits from 7. Doses were also harder to order in its studies than in those of the development set, which shows how much a result can depend on which studies are chosen, even for methods that were tuned on none of them.

The studies are not a random sample. Journals that publish source data and openly licensed repositories are over-represented, 321 of the 326 studies appeared in 2020 or later, negative results are probably rare, and a few articles contribute many studies (up to 26 from one, and 68 from the largest three). The search was not a pre-registered systematic review. Dosing calendars are often planned or assumed (198 arms are flagged), and whether an animal was dosed until its own endpoint is rarely published. In at least 173 studies (170 of the 323 in the forecasting task) the source does not say when dosing ended, and the calendar runs to the study’s last visit. It does not show which arm lasted longer, but it tells how long the study was followed, which a prospective forecast would not know; the strict prospective test gives a method neither this calendar nor a cutoff that depends on the follow-up (Results). Animals leave a study when their tumours grow too large, so late measurements describe the survivors. Drug concentrations often come from other mice, from tumour instead of plasma, or without a usable sampling time, which makes Xenolith PX a benchmark of tumour response and not of pharmacokinetics. Finally, the records were curated and checked with AI models, and both passes of the check were made by one model, which had also curated some of them.

Two further tasks are specified but not scored: predicting a combination arm from its single agents, for which the study records give the dose of every drug and the source cells of 186 of the 198 combination arms (107 with a single-drug arm of the same dose, unit and schedule for each drug), and predicting when each animal reaches a volume limit. Claims about prediction in preclinical pharmacology can be checked only on shared data with fixed rules. With every split, metric, reference and curation step open, a new method can be asked the same questions as an old one. Methods that answer them well could help to choose doses, schedules and group sizes from existing data, and so to run fewer and more informative animal studies.

## Methods

### Sources of the studies

The studies come from four sources (Appendix A, Fig. A1). Each article is counted under one of them.

i. Journal and repository searches gave 43 studies from 23 articles. They were found during curation by AI-assisted searches of Europe PMC^24^ in journals that publish the data underlying their figures (Communications Biology, Nature Communications, eLife, Journal of Clinical Investigation and JCI Insight), by keyword searches of Dryad and figshare, and among studies that the authors knew from earlier literature work. No screening log was kept. Two further candidates were left out because questions about their data could not be resolved.
ii. The evaluation data of Openhagen Engine gave 21 studies from 7 articles. The engine had been evaluated during its development on 27 datasets. Those that meet the inclusion criteria are part of Xenolith PX, so that the development data are open to inspection. Six do not: three have a licence that forbids derivatives, two have no treated arm, and one is not a tumour study. Table A2 lists the candidates of sources (ii) to (iv) that were left out, with the reasons.
iii. A documented literature search gave 251 studies from 40 articles. It was run on 6 December 2026, after the studies of source (i) had been curated, and queried Europe PMC (open-access full text, 2015 to 2026) with a general query, queries for the five journals above, and targeted queries for dosing schedules and pharmacokinetics (Table A1). It also queried DataCite, Dryad, figshare and Zenodo. The queries returned 7,945 records, 6,089 after deduplication by DOI. Automated screens for licence, full text, data file and keywords left 1,655 (Fig. A1). From Europe PMC records in journals with source-data policies, 106 were selected for assessment by features relevant to the tasks. The assessment was made with AI assistance: 80 were assessed and 26 were not. Of the 80, 48 articles were eligible. All 48 eligible articles were examined: 40 are in Xenolith PX from this source, 5 entered through source (ii), and 3 have no experiment that can be used. From the articles of this source, 36 studies were prepared and then left out, because their values cannot be used or because no task can be built from them, for example when only combination arms remain. A further 1,582 records that passed the automated screens were not read. The search finds 39 of the 45 candidates of source (i); it was written with knowledge of these studies, so this recall is optimistic (Appendix A).
iv. A second search by a different AI model gave 11 studies from 5 articles. It was made on the same day as the documented search, before the model had seen the list of that search, and looked in Europe PMC and on publisher pages for experiments that compare schedules or give plasma concentrations with tumour volumes in the same model. It named 22 experiments from 14 articles. Six were already on that list, 11 were curated, and 5 could not be.

### Development history and study sets

A study is in the development set if it was used in any way while the engine was developed: the studies of source (i), on which design choices were compared and the engine was tuned, and those of source (ii), on which it was evaluated. Studies from an article that also supplied development data are treated in the same way, as are those of an article whose drug concentrations were used to develop the population PK module of the engine^25^ (counts in Table 1). The other development studies were assigned by lot. Before the last 32 articles of source (iii) were curated and before any model had been run on them, whole articles were divided at random within three groups of study design, with a fixed seed and a share of 40% for development. The lot was drawn twice (Appendix G). The remaining 180 studies, from sources (iii) and (iv), form the independent set: 127 from 18 articles through this draw, and 53 from 13 articles that had been collected before it and had not been used for the engine. The independent studies were held by a custodian, apart from the development of every method, from the draw until scoring, and every method was frozen before it was scored (Appendix G). Appendix G sets out what was held, by whom and from when, including that one of the AI coding agents that worked on the engine under the authors’ direction had, in other sessions, curated and checked studies of this set.

### Inclusion criteria and licences

A study was included when mice bearing subcutaneous, orthotopic or intramuscular tumours were treated in vivo and tumour volume was measured repeatedly; when it had a control arm and at least one arm treated with a single agent at a stated dose and schedule; when volumes were deposited in machine-readable form, per animal or, failing that, as group means; and when the data carried a CC BY 4.0 or CC0 1.0 licence. The licence that governs the data files was recorded with the address of its statement, which is quoted for each study in the attribution file. Sources under non-commercial or no-derivatives terms, and unlicensed data, were excluded. CC BY 4.0 covers 310 studies and CC0 1.0 the other 16. Not every arm of a study is in the tables. The study records hold 267 more arms, 198 of them combinations; the others lack a stated dose or schedule, have no control of their own, or test something else than the arms they would be compared with. Each is listed with its reason.

### Curation

Each study was curated into a structured record. It names the source file, the sheet and the cell ranges of each arm’s volumes and measurement days, and the arm’s compound, dose, unit, route, schedule and dosing days as stated in the article. One program reads all values by fixed rules: numbers as stored, text cells with separators parsed explicitly, and empty cells and similar markers as missing. Day 0 is the first dose. Source axes that count from implantation, randomisation or day 1 were shifted to the stated first dosing day, and earlier measurements have negative days. Volumes are in mm^3^ as computed by the original authors. Volumes deposited in cm^3^ were multiplied by 1,000, weeks were converted to days, and volumes deposited relative to each animal’s day-0 volume are kept on that scale (5 studies). Volumes recorded as zero denote tumours that could not be felt and are kept (3,282 measurements in 81 studies). Source cells that repeat an endpoint value after an animal had left the study, and other cells that are no usable measurement, are treated as missing: 356 of them are kept as rows with an empty volume. In 14 studies, 793 cells are left out altogether, for example when two figures of the article disagree, when a visit has more tumours than the animals still alive can have, or when an arm is no longer treated as it was; the study record names each cell and the reason.

Where a source does not state the end of dosing, the stated pattern is recorded to the last measurement among the study’s single-drug arms, the same day for each of them. A calendar that ended at an arm’s own last measurement would tell a method how long that arm was followed. The doses added in this way are planned and not recorded, and are flagged. In 48 arms the drug was mixed into the chow and in 5 it was given in the drinking water; both were taken in over the whole day, and the dose is the source’s estimate of the daily intake or the concentration in the chow. In 3 arms a pump delivered the dose over seven days. These forms are marked in the arms table.

Doses are given per administration, in mg kg^−1^ in most arms and otherwise in the unit of the source (per mouse, concentration in the diet, active-drug equivalent, or total of a continuous infusion). A series is normally one animal; in 40 studies the source counts tumours, and a series is one tumour. Group means are given with their spread; 3 studies publish geometric means with separate upper and lower offsets, and both are in the table. Concentrations are given with the time after dose, matrix, analyte, unit and a mark for values below quantification. Controls that a source plots in several panels are counted once. In 31 arms of 11 studies, treatment began before a tumour could be measured and the starting volumes are 0; they are kept and flagged, because growth cannot be computed from them. Values that are inferred and not stated, such as the vincristine dose of two rhabdomyosarcoma studies, stay in the tables and are marked as inferred. Readings above a tumour-size limit stated in the article are kept and flagged (695 readings, and 83 taken after the same animal had passed the limit); this check covers the 283 studies of sources (ii) to (iv). In 7 studies the event table and the volume table of the source cannot describe the same animals at late visits, so survival and growth are not joined. Table C1 lists the files of the release.

### Verification

The studies of source (i) and the two candidates left out were audited during curation by an AI agent (Claude, Anthropic) separate from the one that had curated them, on a stratified sample of 1,468 volumes and 39 concentrations, each arm’s design and each licence. An OpenAI GPT model then checked every study twice. It had also run the search of source (iv) and curated 15 studies of 6 articles, which it checked in other sessions than those in which it had curated them; all other records had been curated with Claude. In the first pass it read the deposited files independently of the loader, compared the loaded values with their source cells, and checked each arm’s compound, dose, route, schedule, dosing days and group size, the day of the first dose, the units, the missing cells, the licence and the survival tables against the article and its supplement. The second pass, run separately, audited the first: source panels were located and rebuilt again, findings received a verdict with its source location, and tests were added, such as whether the event table leaves enough animals under observation for the volumes recorded at late visits.

Confirmed findings were applied by script. A finding confirmed in part normally led to a qualification, with the record kept. The released tables were then checked with a file reader written for this purpose and separate from the released loader: every volume, spread and concentration against its cell, and the structure of every table. Duplicates were searched by comparing whole arms and whole growth curves across and within studies, allowing a shift of the time axis. Animals of different articles share at most 4 consecutive equal readings. Of the 16 series that equal another series of their article on every day, 10 are in one article with 26 studies, all in the independent set, whose volumes take few distinct values and in which longer runs of equal readings also occur between experiments.^26^ The source gives no animal identifiers, so it cannot be told whether these are the same animals. The data are kept as deposited, the series are flagged, and all scores of the independent set are also given without this article (Appendix D, Table D5). Every source file was downloaded again from its public address, and all 134 matched the checksums in the records.

For a check by people, 60 of the 326 studies were drawn by lot in a fixed order (seed 20261207), and for each of them one treated arm and three of its volumes. A.B.L. and Y.M. checked 30 records each, source first: they filled in the volumes, the dosing and the day of the first dose from the source and opened our records only after all fields were filled (Appendix C). A record counts as wrong if any of its three entries is wrong, a rule set on 7 December 2026 before any answer. Separately, Y.M. judged 15 cases in which a source is unclear or contradicts itself, with our reading in view; one forecast was left out as a result (Benchmark tasks).

### Benchmark tasks

A held-out series starts from its last volume on or before day 0, or, if it has none, from its first later one. The measurement that supplies a series’ starting volume is an input and is never scored; every other later volume is scored. An arm with fewer than three measured animals is never held out, which excludes the studies with group means from the dose and schedule tasks. In the dose task, a method is trained on the control arm and the compound’s other arms and predicts the held-out level. A level at the lowest or highest dose of its compound and schedule is an extrapolation (137 splits), any other an interpolation (37). In the schedule task, each schedule of a compound is held out in the same way. In forecasting, a method is trained on all measurements up to a cutoff and predicts every later one; the cutoff is the last measurement day at or before the midpoint between the first dose and the last day on which at least half of the control animals are still measured. Because this rule uses follow-up after the cutoff, the task is retrospective; the strict prospective test described below does not use it. One study, adagrasib in SW837 over the long term, is not in this task, because its controls were not measured after day 20.

A cutoff based only on the dosing schedule (the last measurement day at or before half of the planned dosing period, or day 7 for single doses) can be set in 318 of the 323 studies. On these 318 the error of interpolation is 1.59-fold with the rule used here and 1.54-fold with that one (Appendix D, Table D2). An arm that gives one compound on two regimens, such as a loading and a maintenance dose, is used for training and scored in forecasting, but is never held out as a dose or schedule.

For the ranking of arms held out together, every pair of treated arms of one compound and dose unit within a study, and as a sensitivity analysis every triple, is held out at once. Each must have at least three series measured after day 0, and the study must keep a control arm and another treated arm of the compound. A method fits once to the remaining arms, with all later volumes of the held-out arms withheld through fitting and model selection. This gives 178 pairs in 34 studies from 18 articles and 110 triples in 15 studies from 8 articles (Appendix D, Table D10).

### Metrics

For a held-out arm *g*, the absolute log ratio is 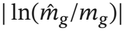 on the last day after day 0 (or after the cutoff) on which at least half of the arm’s animals are measured, with 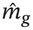 the predicted and *m*_*g*_ the observed median volume, both floored at the study’s smallest positive volume. Values are pooled on this scale, and the fold error is the exponential of the pooled value and of its interval limits. The result can depend on how a tumour that has nearly vanished is counted. In a second table (Appendix D, Table D4), observed and predicted medians below 5% of the arm’s own median starting volume therefore count as that 5%, which is the 95% reduction from baseline by which a consensus of the NCI PDXNet consortium defines a complete response^27^ (the 95% threshold follows the screen of Gao and colleagues^13^), whereas the Pediatric Preclinical Testing Program uses an absolute limit of 0.10 cm^3^.^28^ The 15 studies that publish group means only (3 of them geometric means) are scored against the published mean for every method; they are listed, and the forecasts are also scored without them, in Tables D14 and D15.

The inhibition error is 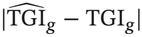 in percentage points on the last day on which at least half of the treated and of the control animals are measured, with 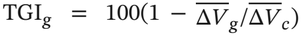, where 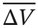 is the mean change from the starting volume over the animals measured that day in arm *g* and in the control arm *c*. The predicted value applies the same formula to the predicted mean volumes. By a rule declared before scoring, an arm is not scored for TGI when the control arm has grown by no more than 25% of its mean starting volume; this concerns 2 arms of the forecasting task (the smallest control growth among the scored arms was +67%). For exponential growth with log-normal variability in growth rate, the population mean volume is infinite, so a simulated mean reflects the fastest simulated animals (Appendix F). Arms whose predicted mean exceeds three times the predicted median (of the arm or its control) are therefore counted and kept (Appendices D and F).

The rank correlation is the Spearman correlation between predicted and observed efficacy within a decision set: the held-out arms of one compound and schedule in the dose task, or of one compound across schedules in the schedule task, each predicted in the split that held it out. Efficacy is percent TGI when at least two arms of the set have one, and otherwise the last-day median volume. A constant prediction scores 0, a set whose observed values are all equal is left out, and ties receive average ranks. One set compares a daily bolus with a continuous infusion in different dose units; a dose rule cannot order it, and it is left out for every method. For arms held out together, each split is one decision, scored by the Spearman correlation, Kendall’s *τ*_*b*_ and top-1 accuracy, the share of a method’s predicted best arms that are observed best.

Coverage is the share of scored observations inside the 90% interval for the volume of a new animal. An observed volume of 0 counts as inside when the lower limit is at or below the study’s smallest positive volume, because no measurement could tell such a limit from 0. An observation without an interval counts as outside. The interval width is the ratio of the upper to the lower limit. The interval score on the log scale is (*u* − *l*) + 20 max(*l* − *y*, 0) + 20 max(*y* − *u*, 0),^21^ with *l, u* and *y* the logarithms of the limits and of the observation, each first raised to the study’s smallest positive volume (Table D17 gives worked examples with zeros). Every reference returned a prediction for every split, except the Gompertz curve, which applies to forecasting only. The arms that can be scored are fixed by the data. Fold error and inhibition error are computed on those for which every scored method returned a value, so a method that fails on an arm removes it for all. Table D13 therefore lists the missing answers with their reasons and also counts each as a miss.

### Reference methods

All methods see only the training rows of a split and the starting volumes of the held-out animals. Last observation carried forward keeps each training arm’s mean and standard deviation of log volume unchanged after its last day; a held-out arm carries its animals’ starting volumes forward. Growth only fits one exponential or Gompertz curve, chosen by the small-sample corrected Akaike criterion,^29^ to all training animals. Interpolation predicts a held-out arm’s mean log volume on each day by linear interpolation in log weekly dose between the neighbouring training arms (control arms one decade below the lowest dose; the nearest arm beyond the range), with a log-normal interval from their pooled standard deviation; in forecasting it extends each arm’s straight-line trend over its last three training days. Percent TGI needs a predicted mean as well, and we give interpolation in two versions that differ only in it. With the plain mean, it is the average of the neighbouring arms’ mean volumes with the same weights, vanished tumours counted as 0. The start of the held-out arm is read from the same interpolated curve and not from its own animals, so the predicted inhibition is the weighted average of the neighbours’ (the condition is in Appendix D, Table D16); in forecasting, it is the mean on the last training day, changed at the rate of the trend. Where an arm is first measured after day 0, the forecasting references take its mean on that first day as its mean on day 0, as the observed inhibition also counts from an animal’s first volume. With the log-normal mean, it is exp(*μ*+*σ*^2^/2) for the predicted mean *μ* and standard deviation *σ* of log volume, with volumes of 0 raised to the smallest positive training volume. Interpolation without a qualifier means the plain mean.

The simple rules are a further reference with one rule per task: among a few simple candidates, the one that did best on the 43 studies of source (i), all in the development set. They were put together once, before they had been scored on any independent study, and were not tuned. At an untested dose they are interpolation with the plain mean. At an untested schedule they interpolate linearly in weekly dose, with the control arm at zero, the logarithm of the median and the plain mean, with intervals as wide as those of interpolation. For the later course they take the volumes of interpolation and let the inhibition stay as it was on the last training day on which the arm and the control were both measured; a mean volume cannot fall below 0, and without control growth the arm keeps its last mean.

The mixed-effects growth model is fitted to log volume for each split by restricted maximum likelihood, with a slope for each training arm and a correlated random intercept and slope for each animal; a held-out arm takes a slope interpolated in log weekly dose. The Gompertz curve per arm is fitted by least squares to each arm’s own training rows.

The dose rule orders the arms of a decision set by dose per administration, and the weekly-dose rule by weekly dose: seven times the total dose divided by the time from the first to the last administration plus the median interval between administrations (a single administration counts as its stated dose). The isotonic regression is fitted for each split to the training arms’ observed percent TGI (non-decreasing) and last-day median volume (non-increasing), against dose per administration in the dose task and against weekly dose otherwise, with control arms at dose zero.

### Comparison of the model-based methods

The rules of the comparison were written down before an accuracy number of the engine or of the nlmixr2 workflow on these studies had been computed or read; they were not registered publicly (Appendix G). Size and inhibition are read on the same days as elsewhere in this article (Metrics). All held-out arms of an article in a task count the same, over all its studies and splits; then every article counts the same. Differences are taken per arm, averaged within the article and then over articles, with 95% percentile intervals from 4,000 resamples of articles. A difference is settled if the interval excludes zero and at least 6 articles contribute. For sizes, the same has to hold with one size limit for every method and with vanished tumours counted as 5% of the start. A method is better than the simple references on a question only if it is better, in the same measure, than both versions of interpolation and the simple rules. Two comparator arms whose dose is inferred (vincristine in RH28 and RH30) are left out.

The share of a repeat is how often the same experiment, its animals resampled, would be close enough to itself, for treated arms with at least 3 animals.

The independent studies were used twice: first for the engine, the nlmixr2 workflow and the simple references, then for the network and the average of network and engine. The network and the average had been fixed before any score on these studies was read, with the average against the engine on the later course as the first question. The average takes the mean of the logarithms of the two sizes and the mean of the two inhibitions, and gives no answer where the engine gives none.

### Strict prospective forecasting test

This test removes the two kinds of knowledge of the future that the forecasting task allows: a cutoff set from the follow-up of the controls, and a dosing calendar that, where the source gives no end of dosing, runs to the study’s last visit. It uses the independent set, with one split per study. The forecast origin is day 14 after the first dose, and the cutoff is the last visit on or before it. A method is given only the dosing known at the cutoff: a regimen still running repeats its pattern of days 0 to 13, and one that has ended stays ended. Sizes and inhibitions are predicted for days 21, 28 and 35 after the first dose, 7, 14 and 21 days after the origin, and scored on a visit within 2 days of each, with the scorer and the rules of the comparison above. The loss of animals by each horizon is reported separately (Results). The test was specified in a written protocol before any prediction was made, and run once.

### Openhagen Engine

The engine is an automated nonlinear mixed-effects workflow for tumour growth and drug effect. For each split it fits candidate models, exponential-then-linear growth with damaged-cell compartments,^3^ Gompertz and exponential growth, and a kill that resistance wears down,^9^ by first-order conditional estimation with interaction,^8^ and keeps the one with the lowest Bayesian information criterion.^30^ Exposure comes from a population PK model where a study has drug concentrations,^31^ and otherwise from a compartment driven by dose.^32^ For an untested dose or schedule the engine combines the fitted mixed-effects model with the observed growth of the study’s arms at neighbouring doses; later visits start from the last measured volume. Its prediction intervals were calibrated on the development studies only.

The fits to the independent studies were computed first, with a frozen state of the engine. The final, calibrated version was frozen before any score on these studies was read and answered from the stored fits. A task of the engine was limited to 2.5 hours of computing time, and the nlmixr2 workflow had no such limit. No task of the engine reached it. The engine refused three questions on the later course, which count as not answered, and withholds the inhibition of some arms (Table 3, answered).

### The network

The network is a transformer^33^ with about 7.2 million parameters, trained with a quantile loss^34^ on about 14.4 million simulated studies, that reads a whole study (arms, animals, visits, dosing) and predicts quantiles of tumour volume and the derived endpoints, without fitting to the study. It was trained exclusively on studies from a mechanistic simulator of tumour growth and drug effect with variability between animals, arms and studies, and the simulator’s settings were informed by summary statistics of the development studies only: no real study was used as a training example, and nothing from the independent set informed the simulator. Its prediction intervals were not recalibrated on real studies. It received the same inputs as every other method. It reads every visit before treatment as day 0, so its sizes come out too low in studies that begin with a volume of 0.

### The nlmixr2 workflow

This is an automated nlmixr2 reference workflow^22, 23^ (version 7.0.1, with rxode2 5.1.8, in R 4.5.3): a nonlinear mixed-effects tumour growth inhibition workflow with standard modelling choices, set up by the authors with an AI assistant, which runs without a modeller who looks at each study. Its code was frozen on 5 December 2026, before its first use on the independent set. Three of its tasks ran for 2.8, 4.7 and 5.5 hours and count. The authors stopped one fit after 2 h 40 min; it counts as not answered, and Table G3 gives the comparison without it.

For each split it fits two structural models, exponential-then-linear growth^3^ and Gompertz growth, each with a drug effect that acts through damaged-cell compartments, by first-order conditional estimation with interaction, and keeps the one with the lower Bayesian information criterion. Exposure comes from a population PK model where a study’s concentrations can be used,^31^ and otherwise from a kinetic–pharmacodynamic compartment driven by dose.^32^ The full specification is in Appendix G.

### Statistics

Every study weighs equally. Fold error, inhibition error and interval width are pooled as the median over studies of each study’s median; rank correlation, coverage, interval score, the share of arms within twofold and completion as the mean over studies. Uncertainty is a 95% percentile interval from a nonparametric bootstrap over studies^35^ (2,000 resamples, seed 20261202). Two methods are compared through the difference of their pooled values, with a paired bootstrap over studies. Because several studies share an article, the differences are also bootstrapped over whole articles. A difference is called resolved only when both intervals exclude zero. No correction for multiple comparisons was made.

### Usage notes

Days are counted from the first dose and dosing days are explicit, so the tables can be passed to nonlinear mixed-effects software such as NONMEM, Monolix or nlmixr2^22, 23^ without re-alignment. We ask users to score all three tasks with the released split list, to report both study sets, intervals and completion, and to state which studies and which information from outside a split’s training data they used. A method proposed for dose or schedule selection should be compared with the dose rules as well as with interpolation. Results should be resampled over articles as well as studies. Two tumour series can belong to one mouse, and survival tables should not be joined to volume series. The benchmark is for research and teaching, not for clinical or regulatory decisions.

### Use of large language models

This work was done by the authors together with a cohort of large language models, among them Claude Opus 5.5 (Anthropic) and GPT-6.2 Astra (OpenAI), with the authors in the loop throughout: they set the questions, the rules and the tests, directed each step, double-checked the results, and reviewed records drawn by lot against their sources without seeing the recorded values. Under this direction the models searched the literature and the data repositories, curated the study records and checked every study twice, wrote the code (parser, pipeline, split generator, scorer, engine, figures and tables) and the proofs of Appendix F, which are machine-checked in Lean 4, and drafted the manuscript. Work done by one model was checked by a model of the other family where possible, and a separate model agent kept the independent studies apart from everyone developing a method and scored the model-based methods on them. The authors take full responsibility for the dataset, the code and this article.

## Ethics

No new animal experiments were performed. The published data used here were obtained by their authors under the ethical approvals stated in the publications.

## Data and code availability

Xenolith PX version 1.0.0 will be deposited at Zenodo on publication (https://doi.org/10.5281/zenodo.25018149). The compilation is licensed under CC BY 4.0.^16^ Each study keeps the licence of its source, CC BY 4.0 or CC0 1.0,^17^ and the spreadsheet Supplementary Data 1 gives the full citation and DOI of every source article and dataset. Source data for the figures and tables are provided with this paper.

The pipeline that downloads the source files and rebuilds the tables, the split generator, the scorer and the simple references will be deposited with the dataset (https://doi.org/10.5281/zenodo.25018149) under the MIT licence, together with the split lists, predictions and scores shown here under CC BY 4.0. The frozen prediction files of every method scored on the independent set are released with the dataset. Openhagen Engine and the network are proprietary and not released. The scored run used the engine at commits 8f2584da2 (fits) and d5b5cf637 (answers) of the authors’ repository, and network weights with SHA-256 `f1217f32c2a8c4c485ab15492be95369415814749d2ba3416d72b01acf6cc8dc`. Independent evaluators can request controlled access to the frozen models, without their code.

## Supporting information

Supplementary Data 1: source articles and citations

Source Data: data behind the figures

## Acknowledgements and funding

We thank all the authors whose openly published studies make up Xenolith PX. Their dedication to sharing their data under open licences is the foundation on which this benchmark is built. The work was supported by Openhagen Inc.

## Author contributions

A.B.L.: conceptualization, methodology, software, data curation, formal analysis, investigation, validation (check of records against the sources), visualization, writing and project administration. Y.M.: methodology (biological and pharmacological conventions), validation (judgement of unclear source records and check of records against the sources) and writing (review and editing).

## Appendix

The appendix gives the full tables behind the article: where every study comes from, what it contains, how it was curated and how every method scored; when an average tumour volume exists; and how the independent set was held.

### A Search and selection of the studies

This section shows how 326 studies were found, which queries were used and which candidates were left out. Methods describes the four sources in words.

**Figure A1.**
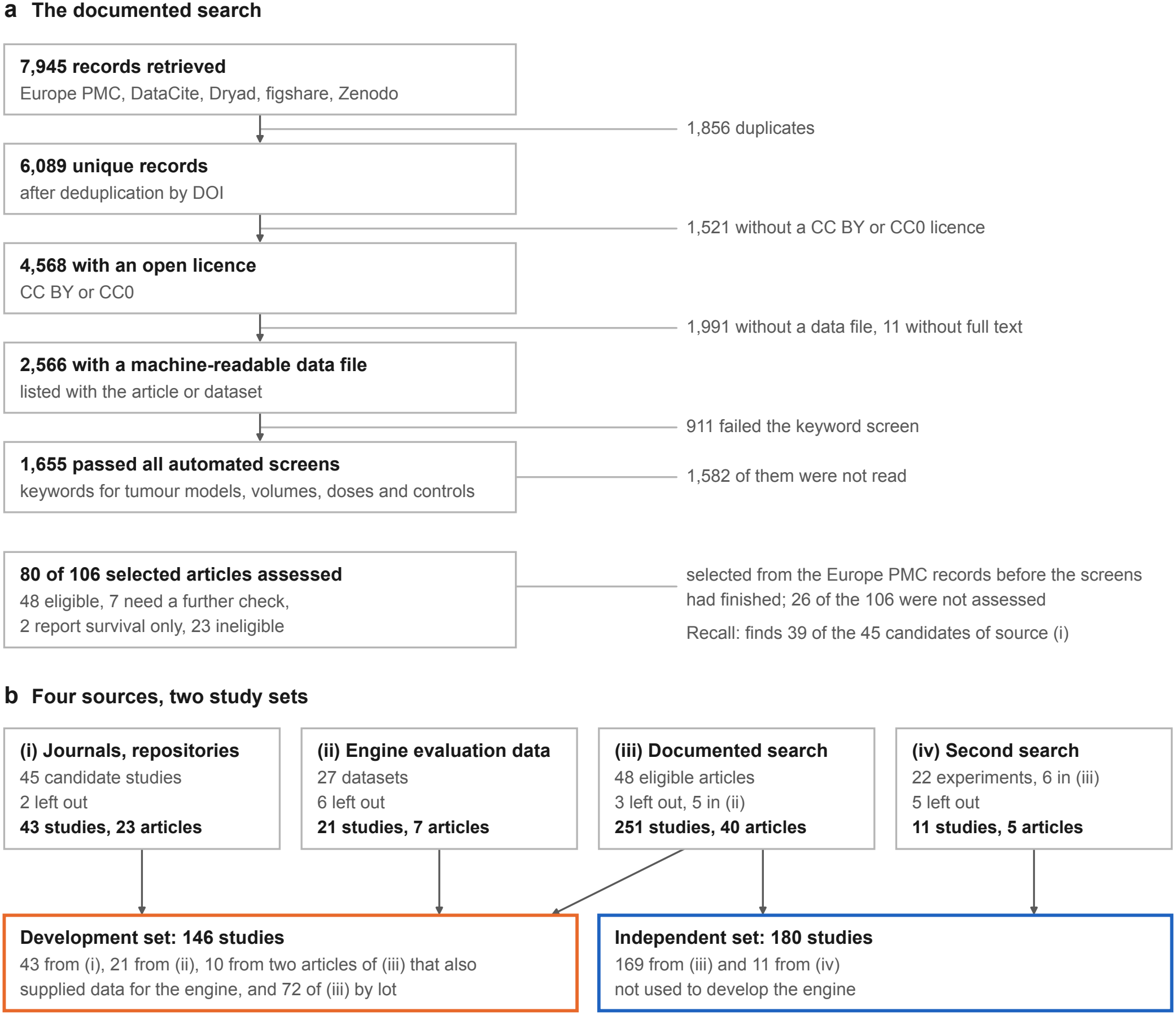
From the searches to the 326 studies and the two study sets. **a**, The documented search, run on 6 December 2026 after the studies of source (i) had been curated. The articles for assessment were a ranked subset of Europe PMC records in journals with source-data policies, selected before the automated screens had finished, so some of them fail those screens. The licence and description of most figshare items were taken from DataCite. **b**, The four sources of the studies. A study is one tumour model in one experiment of one article.

The 106 articles for assessment were the 100 with the highest rank among 1,987 Europe PMC records in journals with source-data policies, and 6 others chosen beforehand. The rank gave three points each for being found by the schedule query (T1) and by the pharmacokinetic query (T2), one for the general query (E5) and one for publication in 2021 or later. An article was eligible when it reported a mouse efficacy experiment with a control arm; tumour volumes at three or more times in a data file, per animal or as means with an error measure; the compound, dose, route and schedule of every treated arm; and data under CC BY or CC0. Of the 23 ineligible articles, 16 had no machine-readable file with tumour volumes, 6 had spreadsheets without tumour volumes, and 1 was not an efficacy study.

**Table A1.**
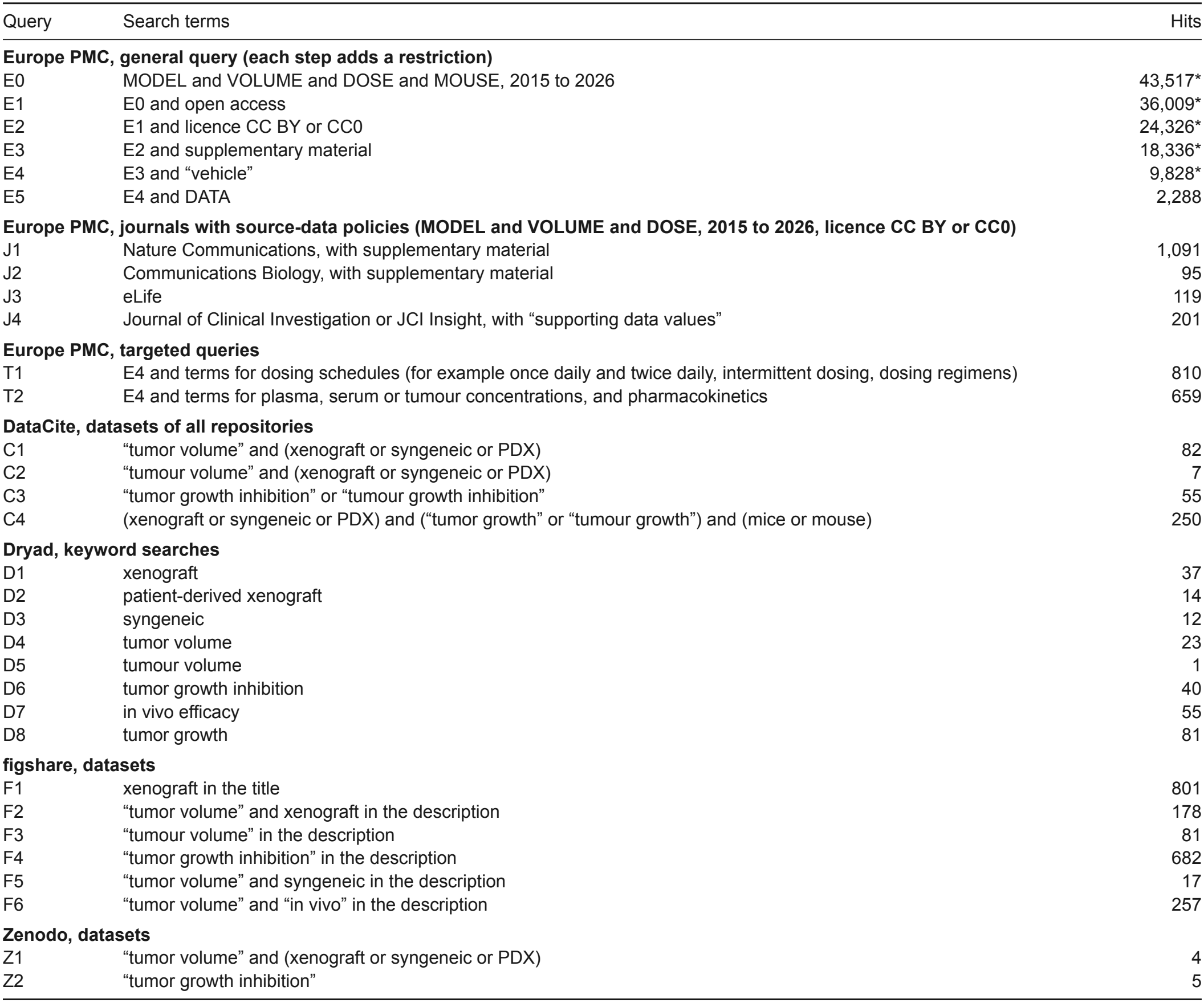
Queries of the documented search and their hits on 6 December 2026. MODEL, xenograft(s), patient-derived xenograft, PDX or syngeneic. VOLUME, “tumor volume” or “tumour volume”, singular or plural. DOSE, “mg/kg” or “mg kg”. MOUSE, mice or mouse. DATA, source data, supporting data values, raw data, individual tumour volumes, underlying data or data values. *, counted but not retrieved; the other queries returned 7,945 records. figshare reports no totals, so its hits are the items returned.

| Query | Search terms | Hits |
|---|---|---|
| **Europe PMC, general query (each step adds a restriction)** |  |  |
| E0 | MODEL and VOLUME and DOSE and MOUSE, 2015 to 2026 | 43,517* |
| E1 | E0 and open access | 36,009* |
| E2 | E1 and licence CC BY or CC0 | 24,326* |
| E3 | E2 and supplementary material | 18,336* |
| E4 | E3 and “vehicle” | 9,828* |
| E5 | E4 and DATA | 2,288 |
| **Europe PMC, journals with source-data policies (MODEL and VOLUME and DOSE, 2015 to 2026, licence CC BY or CC0)** |  |  |
| J1 | Nature Communications, with supplementary material | 1,091 |
| J2 | Communications Biology, with supplementary material | 95 |
| J3 | eLife | 119 |
| J4 | Journal of Clinical Investigation or JCI Insight, with “supporting data values” | 201 |
| **Europe PMC, targeted queries** |  |  |
| T1 | E4 and terms for dosing schedules (for example once daily and twice daily, intermittent dosing, dosing regimens) | 810 |
| T2 | E4 and terms for plasma, serum or tumour concentrations, and pharmacokinetics | 659 |
| **DataCite, datasets of all repositories** |  |  |
| C1 | “tumor volume” and (xenograft or syngeneic or PDX) | 82 |
| C2 | “tumour volume” and (xenograft or syngeneic or PDX) | 7 |
| C3 | “tumor growth inhibition” or “tumour growth inhibition” | 55 |
| C4 | (xenograft or syngeneic or PDX) and (“tumor growth” or “tumour growth”) and (mice or mouse) | 250 |
| **Dryad, keyword searches** |  |  |
| D1 | xenograft | 37 |
| D2 | patient-derived xenograft | 14 |
| D3 | syngeneic | 12 |
| D4 | tumor volume | 23 |
| D5 | tumour volume | 1 |
| D6 | tumor growth inhibition | 40 |
| D7 | in vivo efficacy | 55 |
| D8 | tumor growth | 81 |
| **figshare, datasets** |  |  |
| F1 | xenograft in the title | 801 |
| F2 | “tumor volume” and xenograft in the description | 178 |
| F3 | “tumour volume” in the description | 81 |
| F4 | “tumor growth inhibition” in the description | 682 |
| F5 | “tumor volume” and syngeneic in the description | 17 |
| F6 | “tumor volume” and “in vivo” in the description | 257 |
| **Zenodo, datasets** |  |  |
| Z1 | “tumor volume” and (xenograft or syngeneic or PDX) | 4 |
| Z2 | “tumor growth inhibition” | 5 |

**Table A2.** Candidates left out. Candidates of source (ii), the datasets on which Openhagen Engine had been evaluated, and of source (iv), the second literature search; and the 36 studies of source (iii) that were prepared and left out after the checks. The 69 further experiments that were not eligible are in the spreadsheet Supplementary Data 1.

| Source | Experiment or study | Article DOI | Reason |
|---|---|---|---|
| Second search | Palbociclib and hydroxychloroquine, PANC-1 | 10.1038/s41467-020-17996-7 | Values of each visit are sorted without animal identity, the days are text, and no means or spreads are deposited |
| Second search | PCL-CP/DOX/pre-siiRhom nanoparticles, 4T1 | 10.1038/s41467-023-44572-6 | The day of the first dose is not stated and not marked in the figure |
| Second search | PI-3065 in the diet, B16F10-OVA | 10.1038/s41586-022-04685-2 | The start of the diet is given as day 1 or day 5 without assignment to this experiment, and the control group size differs between figure and file |
| Second search | AM-1882 and AM-5308, OVCAR-3 | 10.1038/s43018-023-00699-5 | The measurement day appears only in merged header cells over alternating weight and volume columns, which the loader does not read |
| Second search | AM-1882 and AM-5308, CAL-51 | 10.1038/s43018-023-00699-5 | As the OVCAR-3 experiment of the same article |
| Engine evaluation data | AZD7648, FaDu ATM-knockout | 10.1007/s10928-025-09962-x | The licence forbids derivatives and commercial use |
| Engine evaluation data | VLS-1272, HCC15 | 10.1038/s41467-024-55300-z | The licence forbids derivatives and commercial use |
| Engine evaluation data | VLS-1272, OVCAR-3 | 10.1038/s41467-024-55300-z | The licence forbids derivatives and commercial use |
| Engine evaluation data | Untreated growth, Lewis lung carcinoma | 10.1371/journal.pcbi.1003800 | No treated arm |
| Engine evaluation data | Untreated growth, LM2-4 breast carcinoma | 10.1371/journal.pcbi.1007178 | No treated arm |
| Engine evaluation data | Warfarin concentrations and prothrombin activity in humans | – | Not a tumour study |
| Documented search | dkfz608_h209_ip | 10.1038/s41467-026-71608-4 | The treated arm was divided into partial and full responders after the outcome was known, and only the means of the two subgroups are deposited. |
| Documented search | rpt04402_trametinib_a549_qod_po | 10.1172/jci193790 | The source marks 159 measurements of 13 treated mice without saying why. |
| Documented search | phenformin_polyic_blapachone_mdamb231_ip | 10.1038/s41467-021-23396-2 | Two figures show the same control and phenformin tumours with starting days that differ by one visit; which one is right cannot be established. |
| Documented search | phenformin_polyic_mt4788mito_ip | 10.1038/s41467-021-23396-2 | Without its combination arms the study has no treated arm with a stated schedule. |
| Documented search | olaparib_temozolomide_mast118_po, olaparib_temozolomide_mast139_po, olaparib_temozolomide_mast39_po, olaparib_temozolomide_msk82489_po | 10.1038/s41467-025-66632-9 | Without its combination arms the study has no treated arm with a stated schedule. |
| Documented search | cfi400945_venetoclax_tmd8_po | 10.1038/s41467-023-37216-2 | The columns of the table do not follow one mouse over time, and the survival table does not fit the volumes. |
| Documented search | alpelisib_apm_po, alpelisib_apmfgfr_po, inavolisib_apm_po | 10.1038/s41467-026-72544-z | Too few visits or arms for any of the three tasks. |
| Documented search | lenvatinib_antipd1_rec2_po | 10.1038/s41467-026-72544-z | Two figures disagree on the lenvatinib arm and on readings of the control arm. |
| Documented search | e7_5fu_a2780_ip | 10.7554/elife.73862 | Too few visits or arms for any of the three tasks. |
| Documented search | ytp75_dabrafenib_trametinib_5238hx_po | 10.1038/s43018-024-00754-9 | Without its combination arms the study has no treated arm with a stated schedule. |
| Documented search | antipd1_ytn16_sgnc_lvnc_ip, antipd1_ytn16_sgnc_lvscaf1_ip, antipd1_ytn16_sgsox13_lvnc_ip, antipd1_ytn16_sgsox13_lvscaf1_ip, ike_cisplatin_snu484_lvnc_ip, ike_cisplatin_snu484_lvsox13_ip, ike_cisplatin_snu668_lvnc_ip, ike_cisplatin_snu668_lvsox13_ip, ike_snu668_lvnc_sgnc_ip, ike_snu668_lvsox13_sgnc_ip, ike_snu668_lvsox13_sgscaf1_ip, zanamivir_snu668_shnc_ip | 10.1038/s41467-024-48307-z | Three visits after the first dose and one dose and schedule per drug: none of the three tasks can be built. |
| Documented search | mank101_antictla4_ct26_it | 10.1172/jci.insight.168224 | The visits at which volumes were measured cannot be identified. |
| Documented search | navitoclax_wm4351_po | 10.1038/s41467-026-74691-9 | Without the combination arms three visits after day 0 are left, too few for a forecast. |
| Documented search | dabrafenib_trametinib_nilotinib_yumm17_po, dabrafenib_trametinib_nilotinib_yumm<sup>3</sup>3_po, dabrafenib_trametinib_nilotinib_yumm52_po | 10.1038/s41467-026-76864-y | Without its combination arms the study has no treated arm with a stated schedule. |
| Documented search | baq13np_ht29_iv, baq13np_napabucasin_pcsc_iv | 10.1038/s41467-020-18399-4 | Mice carry several tumours without a key to the animals, so only the means of the arms could be used. |
| Documented search | gne7883_msto211h_sc | 10.1038/s43018-023-00577-0 | Three visits after the first dose and one dose per drug: none of the three tasks can be built. |
| Documented search | snx631_rv1dko_cas_po | 10.1172/jci176709 | Three visits after the first dose and one dose per drug: none of the three tasks can be built. |

The documented search finds 39 of the 45 candidates of source (i) (21 of 24 articles or datasets). The six it misses come from three articles: one never uses the phrase “tumour volume”, one contains neither “vehicle” nor a data-availability term, and one contains no data-availability term. In the articles curated last, 69 further experiments were not eligible; the spreadsheet Supplementary Data 1 lists all of them with the reason.

### B The 326 studies

This section lists every study, so that a reader can find the models, compounds and regimens of interest. The same information, with all dosing days and source cells, is in the data package, and the spreadsheet Supplementary Data 1 adds full citations and cell-line identifiers.

**Figure B1.**
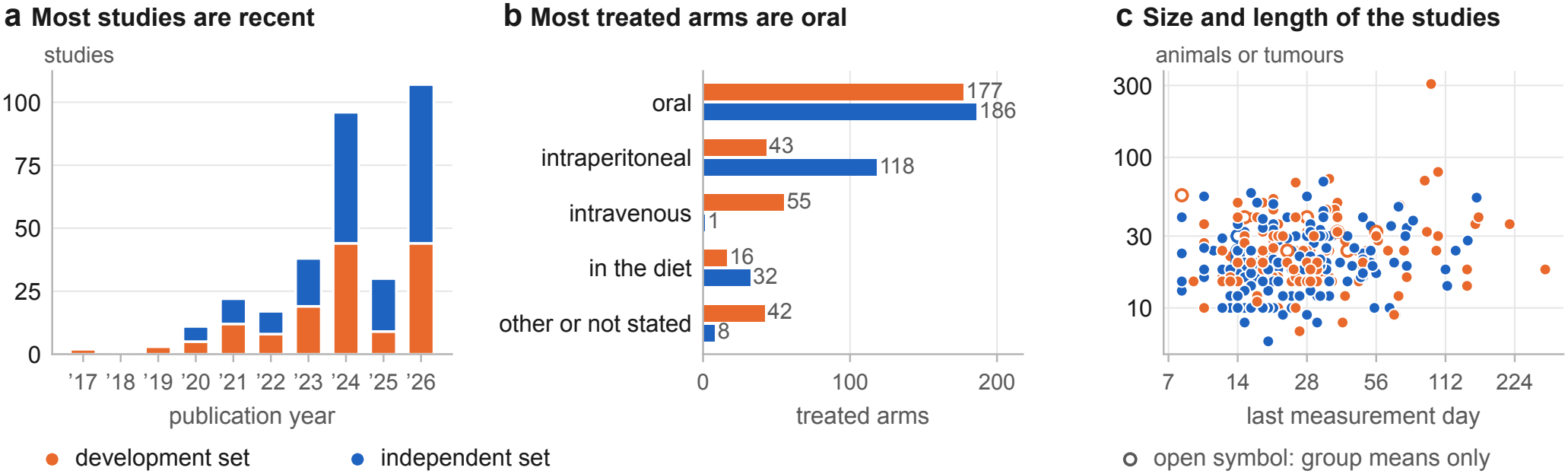
Publication years, routes and size of the studies. **a**, Studies by publication year of the source article. **b**, Treated arms by route of administration. **c**, Number of animals (or tumours) against the last measurement day after the first dose, one symbol per study, on logarithmic axes; for group means the stated number of animals is used.

**Table B1.** The studies, their treatments and their study set. Source: first author, year and DOI of the article; data are under CC BY 4.0 unless marked CC0 1.0. Treated arms: compound, doses, route and schedule; every study also has a control arm. QD, once daily; BID, twice daily; Q2D or QOD, Q3D, Q4D, every 2, 3 or 4 days; QW, BIW, TIW, once, twice, three times weekly; Q2W, Q3W, every 2 or 3 weeks; qdx5, five days per week; MTD, maximum tolerated dose; LDM, low-dose metronomic; CTX140 1q6d, 140 mg/kg cyclophosphamide every 6 days; iv, intravenous; ip, intraperitoneal; sc, subcutaneous; diet, mixed into the chow. *n*, series (animals or tumours) with at least one volume; ^†^ group means only, *n* is the stated number of animals (adagrasib_sw837lt_po, with *n* = 307, has 300 treated animals and 7 controls). PK, drug concentrations available. Set: D, development set (b, Openhagen Engine was designed and tuned on the study; e, the engine was evaluated on it during its development; a, from an article that also supplied development data; p, from an article whose drug concentrations were used for a module of the engine; l, assigned to development by lot); I, independent set.

| Study | Source | Tumour model | Treated arms | *n* | PK | Set |
|---|---|---|---|---|---|---|
| a947_calu6_iv | Cantley et al. (2022)<br>10.1038/s41467-022-34562-5 | Human cell line; Calu-6 SMARCA4 wild-type lung carcinoma | **A947** 40 mg/kg iv, Q2W (every other week) | 20 | – | D, e |
| a947_hcc2302_iv | Cantley et al. (2022)<br>10.1038/s41467-022-34562-5 | Human cell line; HCC2302 SMARCA4-mutant NSCLC | **A947** 40 mg/kg iv, Q2W (every other week) | 20 | – | D, e |
| a947_hcc515_iv | Cantley et al. (2022)<br>10.1038/s41467-022-34562-5 | Human cell line; HCC515 SMARCA4-mutant NSCLC | **A947** 40 mg/kg iv, Q2W (every other week) | 20 | yes | D, e |
| ab3fa_b16f10_ip | Zhou et al. (2024)<br>10.1038/s41467-024-52685-9 | Syngeneic; B16F10 melanoma | **Ab3 (rat anti-mouse PD-L1 antibody)** 2.5 mg/kg ip, every other day, 5 doses<br>**Ab3-FA (folate-conjugated Ab3, Ab3-FA-25x)** 2.5 mg/kg ip, every other day, 5 doses | 24 | yes | I |
| acbi2_a549_po | Kofink et al. (2022)<br>10.1038/s41467-022-33430-6 | Human cell line; A549 NSCLC (SMARCA4-deficient) | **ACBI2** 80 mg/kg oral, QD | 20 | yes | D, e |
| adagrasib_h2122_po | Thatikonda et al. (2024)<br>10.1038/s43018-024-00800-6 | Human cell line; NCI-H2122 non-small cell lung cancer (KRAS G12C) | **BI-3406** 50 mg/kg oral, BID, 5 days per week (qdx5)<br>**adagrasib** 100 mg/kg oral, QD, 5 days per week (qdx5)<br>**TNO155** 10 mg/kg oral, BID, 5 days per week (qdx5) | 28 | yes | D, a |
| adagrasib_h2122b_po | Thatikonda et al. (2024)<br>10.1038/s43018-024-00800-6 | Human cell line; NCI-H2122 non-small cell lung cancer (KRAS G12C) | **adagrasib** 100 mg/kg oral, QD | 24 | – | D, a |
| adagrasib_h358_po | Thatikonda et al. (2024)<br>10.1038/s43018-024-00800-6 | Human cell line; NCI-H358 non-small cell lung cancer (KRAS G12C) | **BI-3406** 50 mg/kg oral, BID<br>**TNO155** 10 mg/kg oral, BID<br>**adagrasib** 100 mg/kg oral, QD | 40 | – | D, a |
| adagrasib_sw837_po | Thatikonda et al. (2024)<br>10.1038/s43018-024-00800-6 | Human cell line; SW837 colorectal cancer (KRAS G12C) | **BI-3406** 50 mg/kg oral, BID, 5 days per week (qdx5)<br>**adagrasib** 100 mg/kg oral, QD, 5 days per week (qdx5)<br>**cetuximab** 20 mg/kg ip, every 3 or 4 days (twice weekly) | 28 | – | D, a |
| adagrasib_sw837lt_po | Thatikonda et al. (2024)<br>10.1038/s43018-024-00800-6 | Human cell line; SW837 colorectal cancer (KRAS G12C) | **adagrasib** 50 mg/kg oral, QD, 5 days on / 2 days off, long term | 307 | – | D, a |
| adavosertib_cetuximab_hca46r_po | Buzo et al. (2026)<br>10.1038/s44321-026-00434-4<br>CC0 1.0 | Human cell line; HCA46 colorectal carcinoma, made resistant to cetuximab | **cetuximab** 10 mg/kg ip, BIW (twice weekly) for 28 days<br>**adavosertib** 60 mg/kg oral, BID for 28 days | 24 | – | D, l |
| adavosertib_dabrafenib_cetuximab_ht29r_po | Buzo et al. (2026)<br>10.1038/s44321-026-00434-4<br>CC0 1.0 | Human cell line; HT29 colorectal carcinoma (BRAF V600E), made resistant to dabrafenib + cetuximab | **adavosertib** 60 mg/kg oral, BID for 28 days | 16 | – | D, l |
| adavosertib_hca46_po | Buzo et al. (2026)<br>10.1038/s44321-026-00434-4<br>CC0 1.0 | Human cell line; HCA46 colorectal carcinoma, parental | **adavosertib** 60 mg/kg oral, BID for 28 days | 16 | – | D, l |
| adavosertib_ht29_po | Buzo et al. (2026)<br>10.1038/s44321-026-00434-4<br>CC0 1.0 | Human cell line; HT29 colorectal carcinoma (BRAF V600E), parental | **adavosertib** 60 mg/kg oral, BID for 28 days | 16 | – | D, l |
| agi5198_trf060134_po | Chatila et al. (2023)<br>10.1038/s41467-022-35592-9 | PDX; TRF060134 colitis-associated cancer PDX (IDH1 R132C, ileal) | **AGI-5198** 50 mg/kg oral, BID, 5 days per week | 20 | – | I |
| ait102_tc32_ip | Kaufman et al. (2026)<br>10.1038/s41467-026-69488-9 | Human cell line; TC32 Ewing sarcoma (EWS::FLI1) | **AIT-102 (EC8042)** 40, 50 mg/kg (total over a 7-day continuous infusion; basis inferred) ip, continuous i.p. infusion over 7 days (osmotic pump) | 34 | – | I |
| alpelisib_lenvatinib_apmr_po | Cheng et al. (2026)<br>10.1038/s41467-026-72544-z | GEMM-derived transplant; APM-R serous-like endometrial carcinoma (APM made resistant to alpelisib by long-term treatment) | **alpelisib (BYL719)** 20 mg/kg oral, QD, every day<br>**lenvatinib** 10 mg/kg oral, QD, every day | 24 | – | D, l |
| alpelisib_lenvatinib_hec1a_po | Cheng et al. (2026)<br>10.1038/s41467-026-72544-z | Human cell line; HEC-1-A endometrial carcinoma (PIK3CA-mutant, sensitive to alpelisib) | **alpelisib (BYL719)** 20 mg/kg oral, QD, every day<br>**lenvatinib** 10 mg/kg oral, QD, every day | 18 | – | D, l |
| alpelisib_lenvatinib_hec1ar_po | Cheng et al. (2026)<br>10.1038/s41467-026-72544-z | Human cell line; HEC-1-A R endometrial carcinoma (PIK3CA-mutant, made resistant to alpelisib) | **alpelisib (BYL719)** 20 mg/kg oral, QD, every day<br>**lenvatinib** 10 mg/kg oral, QD, every day | 14 | – | D, l |
| alpelisib_lenvatinib_sngm_po | Cheng et al. (2026)<br>10.1038/s41467-026-72544-z | Human cell line; SNG-M endometrial carcinoma (PIK3CA-mutant, intrinsically resistant to alpelisib) | **alpelisib (BYL719)** 20 mg/kg oral, QD, every day<br>**lenvatinib** 10 mg/kg oral, QD, every day | 30 | – | D, l |
| alpelisib_olaparib_temozolomide_mast139r1_po | Yang et al. (2025)<br>10.1038/s41467-025-66632-9 | PDX; MAST139-R1 fusion-negative rhabdomyosarcoma (made resistant to olaparib + temozolomide in mice) | **alpelisib** 50 mg/kg oral, QD, 5 days on / 16 days off | 12 | – | I |
| alpelisib_olaparib_temozolomide_mast39r1_po | Yang et al. (2025)<br>10.1038/s41467-025-66632-9 | PDX; MAST39-R1 fusion-negative rhabdomyosarcoma (made resistant to olaparib + temozolomide in mice) | **alpelisib** 50 mg/kg oral, QD, 5 days on / 16 days off | 12 | – | I |
| alpelisib_pemigatinib_sngm_po | Cheng et al. (2026)<br>10.1038/s41467-026-72544-z | Human cell line; SNG-M endometrial carcinoma (PIK3CA-mutant, intrinsically resistant to alpelisib) | **alpelisib (BYL719)** 20 mg/kg oral, QD, every day<br>**pemigatinib** 1 mg/kg oral, QD, every day | 24 | – | D, l |
| alpelisib_rec1_po | Cheng et al. (2026)<br>10.1038/s41467-026-72544-z | GEMM-derived transplant; Rec1 recurrent serous-like endometrial carcinoma (from APM after PIK3CA H1047R withdrawal) | **alpelisib (BYL719)** 20 mg/kg oral, QD, every day | 16 | – | D, l |
| alpelisib_rec9_po | Cheng et al. (2026)<br>10.1038/s41467-026-72544-z | GEMM-derived transplant; Rec9 recurrent serous-like endometrial carcinoma (from APM after PIK3CA H1047R withdrawal) | **alpelisib (BYL719)** 20 mg/kg oral, QD, every day | 16 | – | D, l |
| alpelisib_trametinib_apmr_po | Cheng et al. (2026)<br>10.1038/s41467-026-72544-z | GEMM-derived transplant; APM-R serous-like endometrial carcinoma (APM made resistant to alpelisib by long-term treatment) | **alpelisib (BYL719)** 20 mg/kg oral, QD, every day<br>**trametinib (GSK1120212)** 1 mg/kg oral, QD, every day | 18 | – | D, l |
| am1882_am5308_ovcar8_ip | Payton et al. (2024)<br>10.1038/s43018-023-00699-5 | Human cell line; OVCAR-8 high-grade serous ovarian cancer (chromosomally unstable) | **AM-5308** 25, 50 mg/kg ip, QD x 18 consecutive days<br>**AM-1882** 50, 100 mg/kg ip, QD x 18 consecutive days | 50 | yes | I |
| am9022_jimt1_po | Payton et al. (2024)<br>10.1038/s43018-023-00699-5 | Human cell line; JIMT-1 basal-like breast cancer | **AM-9022** 30, 100 mg/kg oral, QD x 21 consecutive days | 30 | yes | I |
| am9022_ovcar3_po | Payton et al. (2024)<br>10.1038/s43018-023-00699-5 | Human cell line; OVCAR-3 high-grade serous ovarian cancer (chromosomally unstable) | **AM-9022** 30 mg/kg oral, QD x 18 consecutive days | 20 | yes | I |
| antipd1_b16f10sgnc_ip | Yu et al. (2024)<br>10.1038/s41467-024-55006-2 | Syngeneic; B16F10 melanoma (murine) transduced with a non-targeting control gRNA (sgNC) | **anti-PD-1 antibody (BioXcell BE0146)** 100 µg/mouse ip, Q3D | 18 | – | I |
| avutometinib_vs4718_jh2055_po | Wang et al. (2026)<br>10.1172/jci201331 | PDX; JH-2-055 MPNST PDX (chromosome 8 diploid) | **avutometinib** 0.3 mg/kg oral, QD, 5 days on / 2 days off<br>**VS-4718** 50 mg/kg oral, BID, 5 days on / 2 days off | 24 | – | I |
| avutometinib_vs4718_mn2_po | Wang et al. (2026)<br>10.1172/jci201331 | PDX; MN2 MPNST PDX (NF1-associated, chromosome 8 gain) | **avutometinib** 0.3 mg/kg oral, QD, 5 days on / 2 days off<br>**VS-4718** 50 mg/kg oral, BID, 5 days on / 2 days off | 18 | – | I |
| avutometinib_vs4718_wu225_po | Wang et al. (2026)<br>10.1172/jci201331 | PDX; WU-225 MPNST PDX (NF1-associated, chromosome 8 gain) | **avutometinib** 0.3 mg/kg oral, QD, 5 days on / 2 days off<br>**VS-4718** 50 mg/kg oral, BID, 5 days on / 2 days off | 21 | – | I |
| avutometinib_vs4718_wu487_po | Wang et al. (2026)<br>10.1172/jci201331 | PDX; WU-487 MPNST PDX (chromosome 8 diploid) | **avutometinib** 0.3 mg/kg oral, QD, 5 days on / 2 days off<br>**VS-4718** 50 mg/kg oral, BID, 5 days on / 2 days off | 17 | – | I |
| az6421_ctc174_po | Hayhow et al. (2024)<br>10.1038/s42003-024-06238-x | PDX; CTC174 ER+/PR+ HER2- breast cancer PDX (ESR1 D538G), estrogen-independent | **AZ’6421** 100 mg/kg oral, BID; 30 mg/kg oral, QD | 24 | yes | D, b |
| azd0466_ocily10_iv | Patterson et al. (2021)<br>10.1038/s42003-020-01631-8 | Human cell line; OCI-LY10 diffuse large B-cell lymphoma | **acalabrutinib** 12.5 mg/kg, BID for 3 weeks<br>**AZD0466** 103 mg/kg iv, QW x3 | 24 | – | D, p |
| azd0466_rs411_iv | Patterson et al. (2021)<br>10.1038/s42003-020-01631-8 | Human cell line; RS4;11 acute lymphoblastic leukaemia (BCL-2 dependent) | **AZD0466** 10, 34, 103 mg/kg iv, QW | 24<sup>†</sup> | yes | D, p |
| azd0466_rs411b_iv | Patterson et al. (2021)<br>10.1038/s42003-020-01631-8 | Human cell line; RS4;11 acute lymphoblastic leukaemia (BCL-2 dependent) | **AZD4320** 10 mg/kg iv, QW x3<br>**SPL-8932 (AZD4320-dendrimer conjugate)** 20 mg/kg AZD4320-equivalent iv, QW x3<br>**AZD0466 (SPL-8977)** 20 mg/kg AZD4320-equivalent iv, QW x3 | 16 | – | D, p |
| azd0466_sudhl4_iv | Patterson et al. (2021)<br>10.1038/s42003-020-01631-8 | Human cell line; SU-DHL-4 germinal-centre B-cell diffuse large B-cell lymphoma | **AZD0466** 172 mg/kg iv, QW x5<br>**rituximab** 10 mg/kg, QW x5 | 18<sup>†</sup> | – | D, p |
| azd4320_rs411_iv | Patterson et al. (2021)<br>10.1038/s42003-020-01631-8 | Human cell line; RS4;11 acute lymphoblastic leukaemia (BCL-2 dependent) | **SPL-8931 (AZD4320-dendrimer conjugate)** 10 mg/kg AZD4320-equivalent iv, single<br>**SPL-8932 (AZD4320-dendrimer conjugate)** 10 mg/kg AZD4320-equivalent iv, single<br>**SPL-8933 (AZD4320-dendrimer conjugate)** 10 mg/kg AZD4320-equivalent iv, single<br>**AZD4320** 10 mg/kg iv, single | 30<sup>†</sup> | yes | D, p |
| azd5991_wm4380r_iv | Vashisht Gopal et al. (2026)<br>10.1038/s41467-026-74691-9 | PDX; WM4380_R melanoma PDX (BRAF V600E; from a patient progressing on dabrafenib + pembrolizumab) | **AZD5991** 30 mg/kg iv, QW, with a pause | 16 | – | I |
| baq13np_miapaca2_iv | Ma et al. (2020)<br>10.1038/s41467-020-18399-4 | Human cell line; MIA PaCa-2 pancreatic carcinoma | **Lys05** 20 mg/kg ip, Q3D<br>**Lys05 (liposomal)** 20 mg/kg iv, Q3D<br>**BAQ12 nanoparticles** 20 mg/kg iv, Q3D<br>**BAQ13 nanoparticles** 20 mg/kg iv, Q3D | 30 | – | D, l |
| basroparib_sw620_po | Kwon et al. (2026)<br>10.1002/1878-0261.70209<br>CC0 1.0 | Human cell line; SW620 colorectal adenocarcinoma (KRAS G12V), 1e7 cells s.c. flank | **basroparib** 10 mg/kg oral, QD<br>**trametinib** 0.5 mg/kg oral, QD | 24 | – | D, b |
| basroparib_sw620tramr_po | Kwon et al. (2026)<br>10.1002/1878-0261.70209<br>CC0 1.0 | Human cell line; trametinib-resistant SW620 CRC (KRAS G12V): 1e7 cells s.c. flank, ~4 weeks escalating oral trametinib up to 0.5 mg/kg/d until regrowth, then re-randomised | **basroparib** 10 mg/kg oral, QD<br>**trametinib** 0.5 mg/kg oral, QD | 15 | – | D, b |
| bi894999_ty82_po | Tontsch-Grunt et al. (2022)<br>10.1038/s41416-022-01815-5 | Human cell line; Ty-82 NUT carcinoma (BRD4-NUT) | **BI 894999** 2 mg/kg oral, BID, every day; 4 mg/kg oral, QD, every day; 12 mg/kg QD for 7 days, then 5 days without dosing + 8 mg/kg QD from day 12; 8 mg/kg once every 7 days + 3.3 mg/kg QD on the days between the 8 mg/kg doses; 8 mg/kg once every 14 days + 3.3 mg/kg QD on days 1-6 and 15-16 after each 8 mg/kg dose, 7 days without dosing between<br>**EX00013894** 2 mg/kg once every 7 days + 1 mg/kg once every 3 days from day 14 | 58 | – | I |
| brequinar_b16f10_ip | Mullen et al. (2024)<br>10.7554/elife.87292 | Syngeneic; B16F10 melanoma | **brequinar** 10 mg/kg ip, QD; last actual injection unspecified | 10 | – | I |
| brequinar_dt2216_hpac_ip | Zhang et al. (2025)<br>10.1038/s41467-025-61242-x | Human cell line; HPAC | **brequinar** 10 mg/kg ip, Tue/Thu/Sat for 3 weeks<br>**DT2216** 15 mg/kg ip, Mon/Fri for 3 weeks | 21 | – | I |
| brequinar_dt2216_kpcy6694c2_ip | Zhang et al. (2025)<br>10.1038/s41467-025-61242-x | Syngeneic; KPCY 6694 C2 | **brequinar** 10 mg/kg ip, Tue/Thu/Sat for 3 weeks<br>**DT2216** 15 mg/kg ip, Mon/Fri for 3 weeks | 36 | – | I |
| brequinar_dt2216_patu8902_ip | Zhang et al. (2025)<br>10.1038/s41467-025-61242-x | Human cell line; PaTu-8902 | **brequinar** 10 mg/kg ip, Tue/Thu/Sat for 3 weeks<br>**DT2216** 15 mg/kg ip, Mon/Fri for 3 weeks | 39 | – | I |
| brequinar_patu8902_bclxlko_ip | Zhang et al. (2025)<br>10.1038/s41467-025-61242-x | Human cell line; PaTu-8902 BCL-XL KO | **brequinar** 10 mg/kg ip, Tue/Thu/Sat for 3 weeks | 17 | – | I |
| brequinar_patu8902_nt_ip | Zhang et al. (2025)<br>10.1038/s41467-025-61242-x | Human cell line; PaTu-8902 non-targeting | **brequinar** 10 mg/kg ip, Tue/Thu/Sat for 3 weeks | 14 | – | I |
| ca170_ct26_po | Sasikumar et al. (2021)<br>10.1038/s42003-021-02191-1 | Syngeneic; CT26 colon carcinoma | **CA-170** 10 mg/kg oral, QD<br>**docetaxel** 1, 10 mg/kg ip, QD | 36 | – | D, b |
| ca170_mc38scid_po | Sasikumar et al. (2021)<br>10.1038/s42003-021-02191-1 | Murine cell line; MC38 colon carcinoma in immunodeficient host | **CA-170** 10 mg/kg oral, QD | 22 | – | D, b |
| carboplatin_olaparib_hbcx17gap_ip | Abraham et al. (2025)<br>10.1038/s41467-025-59151-0 | PDX; HBCx-17 TNBC | **carboplatin** 50 mg/kg ip, single<br>**olaparib** 100 mg/kg oral, QD x28 | 28 | – | D, l |
| ceralasertib_anticd8_a20_po | Hardaker et al. (2024)<br>10.1038/s41467-024-45996-4 | Syngeneic; A20 B-cell lymphoma | **ceralasertib (AZD6738)** 25 mg/kg oral, BID, 7 days on / 7 days off, two cycles<br>**anti-mouse CD8 (YTS 169.4, depleting)** 10 mg/kg ip, 1 day before ceralasertib, then on days 1, 2, 8 and 15 of the ceralasertib regimen | 44 | – | I |
| ceralasertib_anticd8_ct26c_po | Hardaker et al. (2024)<br>10.1038/s41467-024-45996-4 | Syngeneic; CT26 colon carcinoma | **ceralasertib (AZD6738)** 25 mg/kg oral, BID, 7 days on / 7 days off, two cycles; 25 mg/kg oral, BID every day for 28 days<br>**anti-mouse CD8 (YTS 169.4, depleting)** 10 mg/kg ip, depleting antibody course (first dose on day 0 or on day 8; the dosing days differ between the two arms) | 55 | – | I |
| ceralasertib_antiifnar1_ct26d_po | Hardaker et al. (2024)<br>10.1038/s41467-024-45996-4 | Syngeneic; CT26 colon carcinoma | **ceralasertib (AZD6738)** 25 mg/kg oral, BID, 7 days on / 7 days off, two cycles<br>**anti-mouse IFNAR1 (MAR1-5A3)** 5 mg/kg ip, 1 day before ceralasertib, then three times weekly for 4 weeks<br>**anti-mouse CD8 (YTS 169.4, depleting)** 10 mg/kg ip, 1 day before ceralasertib, then on days 1, 2, 8 and 15 of the ceralasertib regimen | 40 | – | I |
| ceralasertib_antipdl1_4t1_po | Hardaker et al. (2024)<br>10.1038/s41467-024-45996-4 | Syngeneic; 4T1 breast carcinoma | **anti-mouse PD-L1 (10F.9G2)** 10 mg/kg ip, twice weekly (every 3-4 days), 4 doses recorded (4-6 stated)<br>**ceralasertib (AZD6738)** 25 mg/kg oral, BID, 7 days on / 7 days off, two cycles | 33 | – | I |
| ceralasertib_antipdl1_4t1low_po | Hardaker et al. (2024)<br>10.1038/s41467-024-45996-4 | Syngeneic; 4T1 breast carcinoma | **anti-mouse PD-L1 (10F.9G2)** 10 mg/kg ip, twice weekly (every 3-4 days), 4 doses recorded (4-6 stated)<br>**ceralasertib (AZD6738)** 6.25 mg/kg oral, BID, 7 days on / 7 days off, two cycles | 30 | – | I |
| ceralasertib_antipdl1_a20_po | Hardaker et al. (2024)<br>10.1038/s41467-024-45996-4 | Syngeneic; A20 B-cell lymphoma | **anti-mouse PD-L1 (10F.9G2)** 10 mg/kg ip, twice weekly (every 3-4 days), 4 doses recorded (4-6 stated)<br>**ceralasertib (AZD6738)** 25 mg/kg oral, BID, 7 days on / 7 days off, two cycles | 35 | – | I |
| ceralasertib_antipdl1_ct26_po | Hardaker et al. (2024)<br>10.1038/s41467-024-45996-4 | Syngeneic; CT26 colon carcinoma | **ceralasertib (AZD6738)** 25 mg/kg oral, BID, 7 days on / 7 days off, two cycles; 25 mg/kg oral, BID every day for 28 days<br>**anti-mouse PD-L1 (10F.9G2)** 10 mg/kg ip, twice weekly (every 3-4 days), 4 doses recorded (4-6 stated) | 40 | – | I |
| ceralasertib_antipdl1_mc38_po | Hardaker et al. (2024)<br>10.1038/s41467-024-45996-4 | Syngeneic; MC38 colon carcinoma | **anti-mouse PD-L1 (10F.9G2)** 10 mg/kg ip, twice weekly (every 3-4 days), 4 doses recorded (4-6 stated)<br>**ceralasertib (AZD6738)** 25 mg/kg oral, BID, 7 days on / 7 days off, two cycles | 30 | – | I |
| ceralasertib_antipdl1_mc38cd8dep_po | Hardaker et al. (2024)<br>10.1038/s41467-024-45996-4 | Syngeneic; MC38 colon carcinoma in CD8-depleted mice | **anti-mouse PD-L1 (10F.9G2)** 10 mg/kg ip, twice weekly (every 3-4 days), 4 doses recorded (4-6 stated)<br>**ceralasertib (AZD6738)** 6.25 mg/kg oral, BID, 7 days on / 7 days off, two cycles | 29 | – | I |
| ceralasertib_antipdl1_mc38ifnar1kobm_po | Hardaker et al. (2024)<br>10.1038/s41467-024-45996-4 | Syngeneic; MC38 colon carcinoma in mice reconstituted with IFNAR1-knockout (B6(Cg)-Ifnar1tm1.2Ees/J) bone marrow | **anti-mouse PD-L1 (10F.9G2)** 10 mg/kg ip, twice weekly (every 3-4 days), 4 doses recorded (4-6 stated)<br>**ceralasertib (AZD6738)** 6.25 mg/kg oral, BID, 7 days on / 7 days off, two cycles | 23 | – | I |
| ceralasertib_antipdl1_mc38low_po | Hardaker et al. (2024)<br>10.1038/s41467-024-45996-4 | Syngeneic; MC38 colon carcinoma | **anti-mouse PD-L1 (10F.9G2)** 10 mg/kg ip, twice weekly (every 3-4 days), 4 doses recorded (4-6 stated)<br>**ceralasertib (AZD6738)** 6.25 mg/kg oral, BID, 7 days on / 7 days off, two cycles | 69 | – | I |
| ceralasertib_antipdl1_mc38nude_po | Hardaker et al. (2024)<br>10.1038/s41467-024-45996-4 | Murine cell line; MC38 colon carcinoma | **anti-mouse PD-L1 (10F.9G2)** 10 mg/kg ip, twice weekly (every 3-4 days), 4 doses recorded (4-6 stated)<br>**ceralasertib (AZD6738)** 25 mg/kg oral, BID, 7 days on / 7 days off, two cycles | 34 | – | I |
| ceralasertib_antipdl1_mc38wtbm_po | Hardaker et al. (2024)<br>10.1038/s41467-024-45996-4 | Syngeneic; MC38 colon carcinoma in mice reconstituted with wild-type C57BL/6 bone marrow | **anti-mouse PD-L1 (10F.9G2)** 10 mg/kg ip, twice weekly (every 3-4 days), 4 doses recorded (4-6 stated)<br>**ceralasertib (AZD6738)** 6.25 mg/kg oral, BID, 7 days on / 7 days off, two cycles | 24 | – | I |
| ceralasertib_ct26b_po | Hardaker et al. (2024)<br>10.1038/s41467-024-45996-4 | Syngeneic; CT26 colon carcinoma | **ceralasertib (AZD6738)** 25 mg/kg oral, BID, 7 days on / 7 days off, two cycles; 25 mg/kg oral, BID every day for 28 days | 29 | – | I |
| ceralasertib_ct26nude_po | Hardaker et al. (2024)<br>10.1038/s41467-024-45996-4 | Murine cell line; CT26 colon carcinoma | **ceralasertib (AZD6738)** 25 mg/kg oral, BID, 7 days on / 7 days off, two cycles | 20 | – | I |
| ceralasertib_mc38ifnar1sabm_po | Hardaker et al. (2024)<br>10.1038/s41467-024-45996-4 | Syngeneic; MC38 colon carcinoma in mice reconstituted with IFNAR1 S526A (stabilised receptor) bone marrow | **ceralasertib (AZD6738)** 6.25 mg/kg oral, BID for 7 days | 17 | – | I |
| ceralasertib_mc38wtbm5e_po | Hardaker et al. (2024)<br>10.1038/s41467-024-45996-4 | Syngeneic; MC38 colon carcinoma in mice reconstituted with wild-type C57BL/6 bone marrow | **ceralasertib (AZD6738)** 6.25 mg/kg oral, BID for 7 days | 17 | – | I |
| ceritinib_cgm097_nb1643_po | Wang et al. (2017)<br>10.7554/eLife.17137 | Human cell line; NB-1643 neuroblastoma (ALK R1275Q, MYCN amp, TP53 WT) | **ceritinib** 50 mg/kg oral, QD<br>**CGM097** 50 mg/kg oral, QD | 15 | – | D, b |
| ceritinib_cgm097_shsy5y_po | Wang et al. (2017)<br>10.7554/eLife.17137 | Human cell line; SH-SY5Y neuroblastoma (ALK F1174L, TP53 WT) | **ceritinib** 50 mg/kg oral, QD<br>**CGM097** 50 mg/kg oral, QD | 12 | – | D, b |
| cfi400945_tmd8_po | Portelinha et al. (2023)<br>10.1038/s41467-023-37216-2 | Human cell line; TMD8 diffuse large B-cell lymphoma (ABC type) | **CFI-400945 (PLK4 inhibitor)** 1, 2 mg/kg oral, BID, 7 days per week for 3 weeks; 2, 6.5, 8.5 mg/kg oral, QD, 7 days per week for 3 weeks | 30 | – | I |
| cfi400945_venetoclax_pdx74251_po | Portelinha et al. (2023)<br>10.1038/s41467-023-37216-2 | PDX; PDX-74251-R1 diffuse large B-cell lymphoma (TP53 R158H, RB1 splice mutation) | **venetoclax** 100 mg/kg oral, QD, 5 days per week for 4 weeks<br>**CFI-400945 (PLK4 inhibitor)** 5 mg/kg oral, QD, 5 days per week for 4 weeks | 18 | – | I |
| cisplatin_fapdx2_ip | Grandis et al. (2026)<br>10.1172/JCI195334 | PDX; FA PDX 2 (Fanconi anemia-associated HNSCC PDX) | **cisplatin** 0.05, 0.5, 2.5, 5 mg/kg ip, QW | 50 | – | D, b |
| cisplatin_fapdx3_ip | Grandis et al. (2026)<br>10.1172/JCI195334 | PDX; FA PDX 3 (Fanconi anemia-associated HNSCC PDX) | **cisplatin** 0.05, 0.5, 2.5, 5 mg/kg ip, QW | 40 | – | D, b |
| cisplatin_olaparib_hbcx10_mixed | Abraham et al. (2025)<br>10.1038/s41467-025-59151-0 | PDX; HBCx-10 TNBC | **olaparib** 100 mg/kg, QD for 28 days<br>**cisplatin** 6 mg/kg, single | 32 | – | D, l |
| cisplatin_olaparib_hbcx17_mixed | Abraham et al. (2025)<br>10.1038/s41467-025-59151-0 | PDX; HBCx-17 TNBC | **olaparib** 100 mg/kg, QD for 28 days<br>**cisplatin** 6 mg/kg, single | 32<sup>†</sup> | – | D, l |
| cisplatin_olaparib_hbcx9_mixed | Abraham et al. (2025)<br>10.1038/s41467-025-59151-0 | PDX; HBCx-9 TNBC | **olaparib** 100 mg/kg, QD for 28 days<br>**cisplatin** 6 mg/kg, single | 32<sup>†</sup> | – | D, l |
| cm444_cm1758_ml2_ip | San José-Enériz et al. (2024)<br>10.1038/s41467-024-49784-y | Human cell line; ML-2 acute myeloid leukemia | **CM-444** 10 mg/kg ip, QD, five days on/two days off for 3 weeks<br>**CM-1758** 10 mg/kg ip, QD, five days on/two days off for 3 weeks | 24 | yes | I |
| cm444_cm1758_mv411_ip | San José-Enériz et al. (2024)<br>10.1038/s41467-024-49784-y | Human cell line; MV4-11 acute myeloid leukemia | **CM-444** 10 mg/kg ip, QD for 2 weeks<br>**CM-1758** 10 mg/kg ip, QD for 2 weeks | 29 | – | I |
| cpd11_h1568_po | Kofink et al. (2022)<br>10.1038/s41467-022-33430-6 | Human cell line; NCI-H1568 SMARCA4-deficient NSCLC | **compound 11** 30, 100 mg/kg oral, QD | 30 | yes | D, e |
| cpd6_h1568_sc | Kofink et al. (2022)<br>10.1038/s41467-022-33430-6 | Human cell line; NCI-H1568 SMARCA4-deficient NSCLC | **compound 6** 5 mg/kg sc, Treatment 1: d1-4 q3d, d6-8 q2d, d11-13 q2d; 5 mg/kg sc, Treatment 2: every 3 or 4 days | 30 | yes | D, e |
| crizotinib_a1129_po | Sung et al. (2021)<br>10.1038/s41523-021-00238-4<br>CC0 1.0 | GEMM-derived transplant; A1129: murine MMTV-Met-mt;Trp53fl/+;Cre spindloid mammary tumour cells (1e5) in 4th mammary fat pad | **crizotinib** 50 mg/kg oral, QD<br>**infigratinib** 30 mg/kg oral, QD | 27 | – | D, b |
| crizotinib_gcrc1915_po | Sung et al. (2021)<br>10.1038/s41523-021-00238-4<br>CC0 1.0 | PDX; GCRC1915 basal TNBC PDX (MET and FGFR1 co-expressing) in the 4th mammary fat pad, as fragments (methods) or dissociated cells (results, Fig. 7d) | **crizotinib** 50 mg/kg oral, QD<br>**infigratinib** 30 mg/kg oral, QD | 15 | – | D, b |
| cyclophosphamide_antipdl1_emt6cddp_ip | Khan et al. (2020)<br>10.1038/s41523-020-0171-1<br>CC0 1.0 | Syngeneic; EMT6-CDDP (cisplatin-resistant EMT6 variant) murine mammary carcinoma, orthotopic | **cyclophosphamide** LDM: single 150 mg/kg i.p. bolus + continuous daily in the drinking water (estimated 20 mg/kg/day); MTD: 150 mg/kg i.p. on day 1 of each 3-week cycle + 100 mg/kg i.p. every other day after the 150 mg/kg dose (cycle days 3 and 5); 140 mg/kg ip, CTX140 1q6d: 140 mg/kg i.p. every 6 days<br>**anti-PD-L1 (clone 6E11)** 5 mg/kg ip, twice weekly (BIW) | 30 | – | I |
| cyclophosphamide_emt6_ip | Khan et al. (2020)<br>10.1038/s41523-020-0171-1<br>CC0 1.0 | Syngeneic; EMT6/P (parental EMT6) murine mammary carcinoma, orthotopic | **cyclophosphamide** MTD: 150 mg/kg i.p. on day 1 of each 3-week cycle + 100 mg/kg i.p. every other day after the 150 mg/kg dose (cycle days 3 and 5); LDM: single 150 mg/kg i.p. bolus + continuous daily in the drinking water (estimated 20 mg/kg/day); 140 mg/kg ip, CTX140 1q6d: 140 mg/kg i.p. every 6 days | 19 | – | I |
| cyclophosphamide_emt6cddp_ip | Khan et al. (2020)<br>10.1038/s41523-020-0171-1<br>CC0 1.0 | Syngeneic; EMT6-CDDP (cisplatin-resistant EMT6 variant) murine mammary carcinoma, orthotopic | **cyclophosphamide** LDM: single 150 mg/kg i.p. bolus + continuous daily in the drinking water (estimated 20 mg/kg/day); MTD: 150 mg/kg i.p. on day 1 of each 3-week cycle + 100 mg/kg i.p. every other day after the 150 mg/kg dose (cycle days 3 and 5); 140 mg/kg ip, CTX140 1q6d: 140 mg/kg i.p. every 6 days | 20 | – | I |
| cyclophosphamide_emt6scidbeige_ip | Khan et al. (2020)<br>10.1038/s41523-020-0171-1<br>CC0 1.0 | Murine cell line; EMT6/P (parental EMT6) murine mammary carcinoma, orthotopic | **cyclophosphamide** MTD: 150 mg/kg i.p. on day 1 of each 3-week cycle + 100 mg/kg i.p. every other day after the 150 mg/kg dose (cycle days 3 and 5); LDM: single 150 mg/kg i.p. bolus + continuous daily in the drinking water (estimated 20 mg/kg/day); 140 mg/kg ip, CTX140 1q6d: 140 mg/kg i.p. every 6 days | 20 | – | I |
| cyclophosphamide_sp1ac2m2_ip | Khan et al. (2020)<br>10.1038/s41523-020-0171-1<br>CC0 1.0 | Syngeneic; SP1-AC2M2 murine mammary carcinoma (lung-metastasis-derived SP1 variant), orthotopic | **cyclophosphamide** MTD: 150 mg/kg i.p. on day 1 of each 3-week cycle + 100 mg/kg i.p. every other day after the 150 mg/kg dose (cycle days 3 and 5); LDM: single 150 mg/kg i.p. bolus + continuous daily in the drinking water (estimated 20 mg/kg/day); 140 mg/kg ip, CTX140 1q6d: 140 mg/kg i.p. every 6 days | 24 | – | I |
| d6_h1975_ip | Tang et al. (2021)<br>10.1038/s42003-021-02906-4 | Human cell line; NCI-H1975 NSCLC (EGFR L858R/T790M, erlotinib-resistant) | **erlotinib** 100 mg/kg ip, Q2D<br>**D6** 20, 40 mg/kg ip, Q2D | 16 | – | D, b |
| dabrafenib_5555_8hum_po | Henderson et al. (2023)<br>10.12688/f1000research.122987.2 | Murine cell line; 5555 murine melanoma (BRAF V600E; from C57BL/6 BRAF+/LSL-BRAFV600E;Tyr::CreERT2 mice), 3.5e6 cells s.c. one flank | **dabrafenib** 31.5 mg/kg oral, QD | 10 | – | D, b |
| dacomitinib_fapdx1_po | Grandis et al. (2026)<br>10.1172/JCI195334 | PDX; FA PDX 1 (Fanconi anemia-associated HNSCC PDX) | **dacomitinib** 1, 2.5, 5, 10 mg/kg oral, 5 days/week | 50 | – | D, b |
| debio1347_p0020135_po | Chatila et al. (2023)<br>10.1038/s41467-022-35592-9 | PDX; P-0020135 colitis-associated colorectal cancer PDX (FGFR2 amplification) | **Debio-1347** 60 mg/kg oral, QD | 10 | – | I |
| dhes0815a_fo5_iv | Lewis et al. (2024)<br>10.1038/s41467-023-44533-z | GEMM-derived transplant; MMTV-HER2 Founder 5 (Fo5) HER2-transgenic mammary tumour (HER2 IHC 3+) | **hu7C2-PBD (PBD dimer ADC)** 0.5, 1 mg/kg iv, single<br>**DHES0815A (hu7C2-PBD-monoamide)** 5, 10, 15 mg/kg iv, single<br>**hu7C2 (unconjugated antibody)** 15 mg/kg iv, single<br>**CD22-PBD (non-targeting control ADC)** 1 mg/kg iv, single<br>**CD22-PBD-monoamide (non-targeting control ADC)** 15 mg/kg iv, single | 72 | – | D, e |
| ds6051b_ctg0848_po | Katayama et al. (2019)<br>10.1038/s41467-019-11496-z | PDX; CTG-0848 NSCLC PDX (CD74-ROS1 fusion), Champions Oncology | **DS-6051b (taletrectinib)** 10, 30, 100 mg/kg oral, QD | 40<sup>†</sup> | – | D, b |
| ds6051b_hcc78_po | Katayama et al. (2019)<br>10.1038/s41467-019-11496-z | Human cell line; HCC78xe3 SLC34A2-ROS1-WT NSCLC (crizotinib-sensitive) | **crizotinib** 50, 100 mg/kg oral, QD<br>**DS-6051b (taletrectinib)** 50, 100 mg/kg oral, QD | 30 | – | D, b |
| ds6051b_km12_po | Katayama et al. (2019)<br>10.1038/s41467-019-11496-z | Human cell line; KM12 colorectal (TPM3-NTRK1 fusion) | **DS-6051b (taletrectinib)** 6.25, 12.5, 25, 50, 100, 200 mg/kg oral, QD | 56<sup>†</sup> | – | D, b |
| ec359_tm00089_ip | Li et al. (2021)<br>10.1038/s42003-021-02741-7 | PDX; TM00089 triple-negative breast cancer PDX (Jackson Laboratory) | **EC359** 5 mg/kg ip, TIW<br>**vorinostat** 100 mg/kg oral, 5 days/week | 18 | – | D, b |
| ec359_tm00098_ip | Li et al. (2021)<br>10.1038/s42003-021-02741-7 | PDX; TM00098 triple-negative breast cancer PDX (Jackson Laboratory) | **EC359** 5 mg/kg ip, TIW<br>**vorinostat** 100 mg/kg oral, 5 days/week | 24 | – | D, b |
| etc159_erlotinib_hpafii_po | Wadia et al. (2026)<br>10.1172/jci.insight.202630 | Human cell line; HPAF-II pancreatic ductal adenocarcinoma | **ETC-159** 10 mg/kg oral, QD<br>**erlotinib** 50 mg/kg oral, once daily (50 mg/kg/day) | 30 | – | D, l |
| etc159_erlotinib_hpafiiephako_po | Wadia et al. (2026)<br>10.1172/jci.insight.202630 | Human cell line; HPAF-II pancreatic ductal adenocarcinoma, EPHA2 knockout clone | **ETC-159** 10 mg/kg oral, QD<br>**erlotinib** 50 mg/kg oral, once daily (50 mg/kg/day) | 27 | – | D, l |
| etc159_hpafii_po | Wadia et al. (2026)<br>10.1172/jci.insight.202630 | Human cell line; HPAF-II pancreatic ductal adenocarcinoma | **ETC-159** 30 mg/kg oral, once daily (30 mg/kg/day) | 22 | – | D, l |
| etc159_hpafiiephako_po | Wadia et al. (2026)<br>10.1172/jci.insight.202630 | Human cell line; HPAF-II pancreatic ductal adenocarcinoma, EPHA2 knockout clone | **ETC-159** 30 mg/kg oral, once daily (30 mg/kg/day) | 24 | – | D, l |
| exarafenib_ctg1444_po | Manabe et al. (2026)<br>10.1038/s41467-026-69216-3 | PDX; CTG-1444 NSCLC PDX (BRAF G466V, class III; NRAS Q61R) | **exarafenib** 1.5, 3, 5, 10, 15 mg/kg oral, BID | 53 | – | D, e |
| exarafenib_ctg3703_po | Manabe et al. (2026)<br>10.1038/s41467-026-69216-3 | PDX; CTG-3703 NSCLC PDX (AGK-BRAF fusion; EGFR exon 19 deletion, after EGFR inhibitor progression) | **exarafenib** 10, 20 mg/kg oral, BID<br>**binimetinib** 2 mg/kg oral, BID | 24 | – | D, e |
| exarafenib_h1755_po | Manabe et al. (2026)<br>10.1038/s41467-026-69216-3 | Human cell line; NCI-H1755 NSCLC (BRAF G469A, class II) | **exarafenib** 10, 30 mg/kg oral, BID<br>**binimetinib** 3 mg/kg oral, BID | 36 | – | D, e |
| exarafenib_h2405_po | Manabe et al. (2026)<br>10.1038/s41467-026-69216-3 | Human cell line; NCI-H2405 NSCLC (BRAF L485_P490delinsY, class II) | **exarafenib** 1.5, 3, 10, 15 mg/kg oral, BID | 45 | yes | D, e |
| exarafenib_lun023_po | Manabe et al. (2026)<br>10.1038/s41467-026-69216-3 | PDX; LUN023 NSCLC PDX (BRAF D594N, class III) | **exarafenib** 1.5, 3, 5, 10 mg/kg oral, BID | 45 | – | D, e |
| exarafenib_lun037_po | Manabe et al. (2026)<br>10.1038/s41467-026-69216-3 | PDX; LUN037 NSCLC PDX (BRAF N581D, class III) | **exarafenib** 1.5, 3, 5, 10 mg/kg oral, BID | 45 | – | D, e |
| fgfr2bpab_baf3_iv | Chaturantabut et al. (2025)<br>10.1172/JCI182417 | Murine cell line; BaF3 FGFR2-PHGDH (murine pro-B, fusion-transformed) s.c., BALB/c scid (female) | **bpAb-B/D** 5, 15, 25 mg/kg iv, BIW<br>**bpAb-B/C** 5, 15, 25 mg/kg iv, BIW | 68 | yes | D, b |
| fgfr2bpab_icc137_iv | Chaturantabut et al. (2025)<br>10.1172/JCI182417 | Human cell line; ICC13-7 FGFR2-fusion intrahepatic cholangiocarcinoma (patient-derived cells) s.c., BALB/c scid (female) | **bpAb-B/D** 10, 30 mg/kg iv, BIW<br>**bpAb-B/C** 10, 30 mg/kg iv, BIW | 50 | – | D, b |
| g007lk_lgk974_p0009200_ip | Chatila et al. (2023)<br>10.1038/s41467-022-35592-9 | PDX; P-0009200 colitis-associated colorectal cancer PDX (Wnt pathway wild-type) | **G007-LK** 30 mg/kg ip, QD, 5 days per week<br>**LGK-974** 3 mg/kg oral, QD, 5 days per week | 15 | – | I |
| g007lk_lgk974_p0012110_ip | Chatila et al. (2023)<br>10.1038/s41467-022-35592-9 | PDX; P-0012110 colitis-associated colorectal cancer PDX (APC mutant) | **G007-LK** 30 mg/kg ip, QD, 5 days per week<br>**LGK-974** 3 mg/kg oral, QD, 5 days per week | 15 | – | I |
| g007lk_lgk974_p0017016_ip | Chatila et al. (2023)<br>10.1038/s41467-022-35592-9 | PDX; P-0017016 colitis-associated colorectal cancer PDX (Wnt pathway wild-type) | **G007-LK** 30 mg/kg ip, QD, 5 days per week<br>**LGK-974** 3 mg/kg oral, QD, 5 days per week | 15 | – | I |
| gilteritinib_nih3t3_clip1ltk_po | Mori et al. (2024)<br>10.1038/s42003-024-06116-6 | Murine cell line; NIH3T3 cells transduced with CLIP1-LTK L650F (lorlatinib-resistant fusion) | **lorlatinib** 10 mg/kg oral, QD<br>**gilteritinib** 30 mg/kg oral, QD | 18 | – | D, b |
| gne7883_h226_sc | Hagenbeek et al. (2023)<br>10.1038/s43018-023-00577-0 | Human cell line; NCI-H226 mesothelioma | **GNE-7883** 250 mg/kg sc, QD, 4 days on / 2 days off | 20 | – | D, l |
| gne7883_sotorasib_h358p_sc | Hagenbeek et al. (2023)<br>10.1038/s43018-023-00577-0 | Human cell line; NCI-H358-P NSCLC (KRAS G12C, parental, sotorasib-naive) | **sotorasib** 25 mg/kg oral, QD<br>**GNE-7883** 250 mg/kg sc, QD, 2 days on / 1 day off | 30 | – | D, l |
| gne7883_sotorasib_h358r_sc | Hagenbeek et al. (2023)<br>10.1038/s43018-023-00577-0 | Human cell line; NCI-H358-R NSCLC (KRAS G12C, made resistant to sotorasib in culture) | **sotorasib** 25 mg/kg oral, QD<br>**GNE-7883** 250 mg/kg sc, QD, 2 days on / 1 day off | 25 | – | D, l |
| gne7883_sotorasib_lu11786_sc | Hagenbeek et al. (2023)<br>10.1038/s43018-023-00577-0 | PDX; LU11786 NSCLC PDX (KRAS G12C) | **sotorasib** 50 mg/kg oral, QD<br>**GNE-7883** 250 mg/kg sc, QD, 2 days on / 1 day off | 15 | – | D, l |
| gne7883_sotorasib_lu5268_sc | Hagenbeek et al. (2023)<br>10.1038/s43018-023-00577-0 | PDX; LU5268 NSCLC PDX (KRAS G12C) | **sotorasib** 50 mg/kg oral, QD<br>**GNE-7883** 250 mg/kg sc, QD, 2 days on / 1 day off | 15 | – | D, l |
| gne7883_sotorasib_sw837_sc | Hagenbeek et al. (2023)<br>10.1038/s43018-023-00577-0 | Human cell line; SW837 colorectal carcinoma (KRAS G12C) | **sotorasib** 25 mg/kg oral, QD<br>**GNE-7883** 250 mg/kg sc, QD, 2 days on / 1 day off | 30 | – | D, l |
| gsk321_fsm3002_miapaca2_ip | Vaziri-Gohar et al. (2022)<br>10.1038/s43018-022-00393-y | Human cell line; MiaPaCa-2 pancreatic ductal adenocarcinoma (IDH1 wild-type) | **GSK321** 75 mg/kg ip, QD<br>**FSM-3-002** 75 mg/kg ip, QD | 15 | yes | I |
| hro761_hct116_po | Rodríguez Pérez et al. (2024)<br>10.1038/s41467-024-50178-3 | Human cell line; HCT-116 colorectal (MSI-H) | **HRO761** 15, 30, 90 mg/kg oral, QD | 32 | – | D, b |
| iag933_5938hx_po | Chapeau et al. (2024)<br>10.1038/s43018-024-00754-9 | PDX; 5938-HX triple-negative breast ductal carcinoma PDX (NF2 loss of function) | **IAG933** 200 mg/kg oral, QD | 10 | – | I |
| iag933_capmatinib_ebc1_po | Chapeau et al. (2024)<br>10.1038/s43018-024-00754-9 | Human cell line; EBC-1 MET-amplified squamous NSCLC | **capmatinib (INC280)** 25 mg/kg oral, QD<br>**IAG933** 240 mg/kg oral, QD | 18 | – | I |
| iag933_jdq443_2094hx_po | Chapeau et al. (2024)<br>10.1038/s43018-024-00754-9 | PDX; 2094-HX KRAS G12C NSCLC PDX | **JDQ443** 100 mg/kg oral, QD<br>**IAG933** 250 mg/kg oral, QD | 9 | – | I |
| iag933_jdq443_h2122_po | Chapeau et al. (2024)<br>10.1038/s43018-024-00754-9 | Human cell line; NCI-H2122 KRAS G12C NSCLC | **JDQ443** 100 mg/kg oral, QD<br>**IAG933** 240 mg/kg oral, QD | 18 | – | I |
| iag933_jdq443_tno155_h2122_po | Chapeau et al. (2024)<br>10.1038/s43018-024-00754-9 | Human cell line; NCI-H2122 KRAS G12C NSCLC | **JDQ443** 100 mg/kg oral, QD<br>**IAG933** 220 mg/kg oral, QD<br>**TNO155** 10 mg/kg oral, BID | 28 | – | I |
| iag933_ltt462_dabrafenib_ht29_po | Chapeau et al. (2024)<br>10.1038/s43018-024-00754-9 | Human cell line; HT-29 BRAF V600E colorectal carcinoma | **IAG933** 100 mg/kg oral, QD | 10 | – | I |
| iag933_msto211h_po | Chapeau et al. (2024)<br>10.1038/s43018-024-00754-9 | Human cell line; MSTO-211H mesothelioma (biphasic) | **IAG933** 20, 60, 240 mg/kg oral, QD | 17 | yes | I |
| iag933_nih3t3tazcamta1_po | Chapeau et al. (2024)<br>10.1038/s43018-024-00754-9 | Murine cell line; NIH-3T3 mouse fibroblasts expressing TAZ-CAMTA1 | **IAG933** 120, 240 mg/kg oral, QD | 18 | – | I |
| iag933_osimertinib_h1975_po | Chapeau et al. (2024)<br>10.1038/s43018-024-00754-9 | Human cell line; NCI-H1975 EGFR-mutant NSCLC | **osimertinib** 2.5 mg/kg oral, QD<br>**IAG933** 240 mg/kg oral, QD | 18 | – | I |
| imm40h_a498_ip | Li et al. (2023)<br>10.3389/fonc.2023.1240061 | Human cell line; A498 renal cell carcinoma s.c., CB17-SCID (female) | **IMM40H** 3, 10, 30 mg/kg ip, BIW | 24 | – | D, b |
| imm40h_u266b1_ip | Li et al. (2023)<br>10.3389/fonc.2023.1240061 | Human cell line; U266B1 multiple myeloma s.c., CB17-SCID (female) | **IMM40H** 0.3, 1, 3 mg/kg ip, QW | 32 | – | D, b |
| isb1442_raji_iv | Grandclément et al. (2024)<br>10.1038/s41467-024-46310-y | Human cell line; Raji Burkitt lymphoma (CD38 high) | **ISB 1442** 3 mg/kg sc, BIW; 3 mg/kg iv, BIW | 30 | yes | D, b |
| ivosidenib_h460_po | Vaziri-Gohar et al. (2022)<br>10.1038/s43018-022-00393-y | Human cell line; NCI-H460 non-small cell lung cancer (IDH1 wild-type) | **AG-120 (ivosidenib)** 150 mg/kg oral, BID | 10 | – | I |
| ivosidenib_hct116_po | Vaziri-Gohar et al. (2022)<br>10.1038/s43018-022-00393-y | Human cell line; HCT116 colorectal carcinoma (IDH1 wild-type) | **AG-120 (ivosidenib)** 150 mg/kg oral, BID | 8 | – | I |
| ivosidenib_kpck8484b6_po | Vaziri-Gohar et al. (2022)<br>10.1038/s43018-022-00393-y | Syngeneic; KPC K8484 murine pancreatic cancer cells (KrasG12D/+; Trp53R172H/+; Pdx1-Cre; IDH1 wild-type) | **AG-120 (ivosidenib)** 150 mg/kg oral, BID | 9 | – | I |
| ivosidenib_kpck8484nude_po | Vaziri-Gohar et al. (2022)<br>10.1038/s43018-022-00393-y | Murine cell line; KPC K8484 murine pancreatic cancer cells (KrasG12D/+; Trp53R172H/+; Pdx1-Cre; IDH1 wild-type) | **AG-120 (ivosidenib)** 150 mg/kg oral, BID | 6 | – | I |
| ivosidenib_miapaca2_po | Vaziri-Gohar et al. (2022)<br>10.1038/s43018-022-00393-y | Human cell line; MiaPaCa-2 pancreatic ductal adenocarcinoma (IDH1 wild-type) | **AG-120 (ivosidenib)** 150 mg/kg oral, BID | 16 | – | I |
| ivosidenib_panc1_po | Vaziri-Gohar et al. (2022)<br>10.1038/s43018-022-00393-y | Human cell line; PANC-1 pancreatic ductal adenocarcinoma (IDH1 wild-type) | **AG-120 (ivosidenib)** 150 mg/kg oral, BID | 10 | – | I |
| ivosidenib_tm01212_ip | Vaziri-Gohar et al. (2022)<br>10.1038/s43018-022-00393-y | PDX; TM01212 pancreatic cancer PDX (The Jackson Laboratory) | **AG-120 (ivosidenib)** 75 mg/kg ip, QD | 9 | – | I |
| jmt101_osimertinib_baf3insasv_iv | Zhao et al. (2023)<br>10.1038/s41467-023-39139-4 | Murine cell line; Ba/F3 expressing EGFR A767_V769dup (exon 20 insertion insASV) | **poziotinib** 0.5 mg/kg oral, QD<br>**afatinib** 15 mg/kg oral, QD<br>**osimertinib** 25 mg/kg oral, QD<br>**JMT101** 50 mg/kg iv, BIW | 40 | – | D, l |
| kt253_pdx48396_iv | Ananthapadmanabhan et al. (2026)<br>10.1172/JCI199049 | PDX; MCC PDX 48396 (Merkel cell carcinoma, WT p53) | **KT-253** 3, 10 mg/kg iv, Q3W; 10 mg/kg iv, QW<br>**DS-3032 (milademetan)** 30 mg/kg oral, QD 3 days on/11 off; 100 mg/kg oral, QD | 36 | – | D, b |
| kt253_pdx96712_iv | Ananthapadmanabhan et al. (2026)<br>10.1172/JCI199049 | PDX; MCC PDX 96712 (Merkel cell carcinoma, WT p53) | **KT-253** 3, 10 mg/kg iv, Q3W; 10 mg/kg iv, QW<br>**DS-3032 (milademetan)** 30 mg/kg oral, QD 3 days on/11 off; 100 mg/kg oral, QD | 36 | – | D, b |
| kt253_wagacdx_iv | Ananthapadmanabhan et al. (2026)<br>10.1172/JCI199049 | Human cell line; WaGa CDX (virus-positive MCC cell line, WT p53) | **KT-253** 3, 10 mg/kg iv, Q3W; 10 mg/kg iv, QW<br>**DS-3032 (milademetan)** 30 mg/kg oral, QD 3 days on/11 off; 100 mg/kg oral, QD | 48 | – | D, b |
| ld4172_b16f10_ip | Yu et al. (2024)<br>10.1038/s41467-024-55006-2 | Syngeneic; B16F10 melanoma (murine) | **anti-PD-1 antibody (BioXcell BE0146)** 100 µg/mouse ip, Q3D<br>**LD4172** 20 mg/kg ip, QD<br>**T2I (RIPK1 type II kinase inhibitor 1)** 20 mg/kg ip, QD | 32 | yes | I |
| ld4172_mc38_ip | Yu et al. (2024)<br>10.1038/s41467-024-55006-2 | Syngeneic; MC38 colon adenocarcinoma (murine) | **anti-PD-1 antibody (BioXcell BE0146)** 100 µg/mouse ip, Q3D<br>**LD4172** 20 mg/kg ip, QD | 24 | – | I |
| lenvatinib_anticd8_rec1_po | Cheng et al. (2026)<br>10.1038/s41467-026-72544-z | GEMM-derived transplant; Rec1 recurrent serous-like endometrial carcinoma (from APM after PIK3CA H1047R withdrawal) | **lenvatinib** 10 mg/kg oral, QD, every day | 12 | – | D, l |
| lenvatinib_antipd1_rec1_po | Cheng et al. (2026)<br>10.1038/s41467-026-72544-z | GEMM-derived transplant; Rec1 recurrent serous-like endometrial carcinoma (from APM after PIK3CA H1047R withdrawal) | **anti-mouse PD-1 (332.8H3)** 200 µg/mouse ip, every 3 days<br>**lenvatinib** 10 mg/kg oral, QD, every day | 28 | – | D, l |
| lunresertib_camonsertib_ovcar3_po | Xu et al. (2025)<br>10.1038/s41467-025-58183-w | Human cell line; OVCAR3 high-grade serous ovarian carcinoma (CCNE1-amplified) | **RP-6306 (lunresertib)** 12 mg/kg oral, BID, 3 days on / 4 days off<br>**RP-3500 (camonsertib)** 5 mg/kg oral, QD, 3 days on / 4 days off | 24 | – | I |
| lunresertib_camonsertib_wo19_po | Xu et al. (2025)<br>10.1038/s41467-025-58183-w | PDX; WO-19 high-grade serous ovarian carcinoma PDX (CCNE1-amplified, platinum-resistant) | **RP-6306 (lunresertib)** 5, 10 mg/kg oral, BID, days 1-5 of each week<br>**RP-3500 (camonsertib)** 5 mg/kg oral, QD, days 1-3 of each week | 23 | yes | I |
| lunresertib_camonsertib_wo77_po | Xu et al. (2025)<br>10.1038/s41467-025-58183-w | PDX; WO-77 high-grade serous ovarian carcinoma PDX (CCNE1-amplified, platinum-resistant) | **RP-6306 (lunresertib)** 5, 10 mg/kg oral, BID, days 1-5 of each week<br>**RP-3500 (camonsertib)** 5 mg/kg oral, QD, days 1-3 of each week | 24 | – | I |
| lunresertib_camonsertib_wu115_po | Xu et al. (2025)<br>10.1038/s41467-025-58183-w | PDX; WU-115 endometrial carcinoma PDX (CCNE1-amplified) | **RP-6306 (lunresertib)** 5, 10 mg/kg oral, BID, days 1-5 of each week<br>**RP-3500 (camonsertib)** 5 mg/kg oral, QD, days 1-3 of each week | 18 | – | I |
| m1i124_tmd8_ip | Kang et al. (2025)<br>10.1172/JCI164573 | Human cell line; TMD8 (ABC-DLBCL) | **M1i-124** 50 mg/kg ip, QD | 16 | yes | D, b |
| mank101_4t1_it | Battula et al. (2023)<br>10.1172/jci.insight.168224 | Syngeneic; 4T1 murine mammary carcinoma | **mANK-101 (mouse IL-12-ABP on aluminium hydroxide)** 5 µg/mouse intratumoral, single | 20 | – | D, l |
| mank101_a20_it | Battula et al. (2023)<br>10.1172/jci.insight.168224 | Syngeneic; A20 murine B-cell lymphoma | **aluminium hydroxide (Alhydrogel)** 50 µg/mouse intratumoral, 2 injections, 7 days apart<br>**mANK-101 (mouse IL-12-ABP on aluminium hydroxide)** 5 µg/mouse intratumoral, 2 injections, 7 days apart | 30 | – | D, l |
| mank101_antipd1_mc38dual_it | Battula et al. (2023)<br>10.1172/jci.insight.168224 | Syngeneic; MC38 murine colon adenocarcinoma, tumours on both flanks (injected right-flank tumour) | **mANK-101 (mouse IL-12-ABP on aluminium hydroxide)** 5 µg/mouse intratumoral, single, right-flank tumour only<br>**anti-mouse PD-1 antibody** 3 mg/kg ip, BIW | 30 | – | D, l |
| mank101_b16f10_it | Battula et al. (2023)<br>10.1172/jci.insight.168224 | Syngeneic; B16F10 murine melanoma | **mANK-101 (mouse IL-12-ABP on aluminium hydroxide)** 7.5 µg/mouse intratumoral, 2 injections, 7 days apart | 20 | – | D, l |
| mank101_b16f10dual_it | Battula et al. (2023)<br>10.1172/jci.insight.168224 | Syngeneic; B16F10 murine melanoma, tumours on both flanks (injected right-flank tumour) | **mANK-101 (mouse IL-12-ABP on aluminium hydroxide)** 5 µg/mouse intratumoral, 2 injections, 10 days apart, right-flank tumour only | 20 | – | D, l |
| mank101_ct26_it | Battula et al. (2023)<br>10.1172/jci.insight.168224 | Syngeneic; CT26 murine colorectal carcinoma | **mANK-101 (mouse IL-12-ABP on aluminium hydroxide)** 0.5, 2, 5 µg/mouse intratumoral, single; 5 µg/mouse intratumoral, Q7D x 5; 5 µg/mouse intratumoral, Q10D x 4; 5 µg/mouse intratumoral, Q14D x 3<br>**mouse IL-12 (wild-type, unanchored)** 5 µg/mouse intratumoral, single | 80 | – | D, l |
| mank101_ct26large_it | Battula et al. (2023)<br>10.1172/jci.insight.168224 | Syngeneic; CT26 murine colorectal carcinoma, large tumours (mean 285 mm<sup>3</sup> at first dose) | **mANK-101 (mouse IL-12-ABP on aluminium hydroxide)** 5 µg/mouse intratumoral, 2 injections, 10 days apart<br>**mANK-101 (mouse IL-12-ABP on aluminium hydroxide), formulation with 200 ug alum** 20 µg/mouse intratumoral, 2 injections, 10 days apart | 70 | – | D, l |
| mank101_mc38_it | Battula et al. (2023)<br>10.1172/jci.insight.168224 | Syngeneic; MC38 murine colon adenocarcinoma | **mANK-101 (mouse IL-12-ABP on aluminium hydroxide)** 5 µg/mouse intratumoral, single | 16 | – | D, l |
| metformin_acetate_lactate_hct116lcd_ip | Li et al. (2026)<br>10.1038/s41467-026-77051-9 | Human cell line; HCT116 colorectal carcinoma | **metformin** 200 mg/kg ip, Q2D | 10 | – | I |
| metformin_atgli_dgat1i_hct116hcd_ip | Li et al. (2026)<br>10.1038/s41467-026-77051-9 | Human cell line; HCT116 colorectal carcinoma, CD133+ cancer stem cells | **metformin** 200 mg/kg ip, Q2D<br>**ATGL inhibitor (HY-15859)** 10 mg/kg oral, Q2D<br>**A922500 (DGAT1 inhibitor)** 3 mg/kg oral, Q2D | 20 | – | I |
| metformin_c646_hct116hcd_ip | Li et al. (2026)<br>10.1038/s41467-026-77051-9 | Human cell line; HCT116 colorectal carcinoma | **metformin** 200 mg/kg ip, Q2D | 10 | – | I |
| metformin_c646_hct116hcdb_ip | Li et al. (2026)<br>10.1038/s41467-026-77051-9 | Human cell line; HCT116 colorectal carcinoma | **metformin** 200 mg/kg ip, Q2D | 10 | – | I |
| metformin_c646_hct116lcd_ip | Li et al. (2026)<br>10.1038/s41467-026-77051-9 | Human cell line; HCT116 colorectal carcinoma | **metformin** 200 mg/kg ip, Q2D | 10 | – | I |
| metformin_ct26hcd_ip | Li et al. (2026)<br>10.1038/s41467-026-77051-9 | Syngeneic; CT26 colorectal carcinoma | **metformin** 200 mg/kg ip, Q2D | 10 | – | I |
| metformin_ct26lcd_ip | Li et al. (2026)<br>10.1038/s41467-026-77051-9 | Syngeneic; CT26 colorectal carcinoma | **metformin** 200 mg/kg ip, Q2D | 10 | – | I |
| metformin_hct116d30_ip | Li et al. (2026)<br>10.1038/s41467-026-77051-9 | Human cell line; HCT116 colorectal carcinoma | **metformin** 200 mg/kg ip, Q2D | 10 | – | I |
| metformin_hct116hcd_ip | Li et al. (2026)<br>10.1038/s41467-026-77051-9 | Human cell line; HCT116 colorectal carcinoma | **metformin** 200 mg/kg ip, Q2D | 10 | – | I |
| metformin_hct116hcdb_ip | Li et al. (2026)<br>10.1038/s41467-026-77051-9 | Human cell line; HCT116 colorectal carcinoma | **metformin** 200 mg/kg ip, Q2D | 10 | – | I |
| metformin_hct116hcdc_ip | Li et al. (2026)<br>10.1038/s41467-026-77051-9 | Human cell line; HCT116 colorectal carcinoma | **metformin** 200 mg/kg ip, Q2D | 10 | – | I |
| metformin_hct116lcd_ip | Li et al. (2026)<br>10.1038/s41467-026-77051-9 | Human cell line; HCT116 colorectal carcinoma | **metformin** 200 mg/kg ip, Q2D | 10 | – | I |
| metformin_hct116lcdb_ip | Li et al. (2026)<br>10.1038/s41467-026-77051-9 | Human cell line; HCT116 colorectal carcinoma | **metformin** 200 mg/kg ip, Q2D | 10 | – | I |
| metformin_hct116ldhahigh_ip | Li et al. (2026)<br>10.1038/s41467-026-77051-9 | Human cell line; HCT116 colorectal carcinoma, CD133+ cancer stem cells, LDHA overexpression (high LDHA) | **metformin** 200 mg/kg ip, Q2D | 10 | – | I |
| metformin_hct116ldhahighb_ip | Li et al. (2026)<br>10.1038/s41467-026-77051-9 | Human cell line; HCT116 colorectal carcinoma, CD133+ cancer stem cells, high LDHA | **metformin** 200 mg/kg ip, Q2D | 10 | – | I |
| metformin_hct116ldhakdhcd_ip | Li et al. (2026)<br>10.1038/s41467-026-77051-9 | Human cell line; HCT116 colorectal carcinoma, CD133+ cancer stem cells, LDHA knockdown (low LDHA) | **metformin** 200 mg/kg ip, Q2D | 10 | – | I |
| metformin_hct116ldhalow_ip | Li et al. (2026)<br>10.1038/s41467-026-77051-9 | Human cell line; HCT116 colorectal carcinoma, CD133+ cancer stem cells, LDHA knockdown (low LDHA) | **metformin** 200 mg/kg ip, Q2D | 10 | – | I |
| metformin_hct116ldhamedium_ip | Li et al. (2026)<br>10.1038/s41467-026-77051-9 | Human cell line; HCT116 colorectal carcinoma, CD133+ cancer stem cells, vector control (medium LDHA) | **metformin** 200 mg/kg ip, Q2D | 10 | – | I |
| metformin_hct116ldhaoelcd_ip | Li et al. (2026)<br>10.1038/s41467-026-77051-9 | Human cell line; HCT116 colorectal carcinoma, CD133+ cancer stem cells, LDHA overexpression (high LDHA) | **metformin** 200 mg/kg ip, Q2D | 10 | – | I |
| metformin_hct116shcd36hcd_ip | Li et al. (2026)<br>10.1038/s41467-026-77051-9 | Human cell line; HCT116 colorectal carcinoma, CD36 knockdown (shCD36) | **metformin** 200 mg/kg ip, Q2D | 12 | – | I |
| metformin_hct116shnchcd_ip | Li et al. (2026)<br>10.1038/s41467-026-77051-9 | Human cell line; HCT116 colorectal carcinoma, shNC control cells | **metformin** 200 mg/kg ip, Q2D | 12 | – | I |
| metformin_hct116water_ip | Li et al. (2026)<br>10.1038/s41467-026-77051-9 | Human cell line; HCT116 colorectal carcinoma | **metformin** 200 mg/kg ip, Q2D | 10 | – | I |
| metformin_lactate_hct116lcd_ip | Li et al. (2026)<br>10.1038/s41467-026-77051-9 | Human cell line; HCT116 colorectal carcinoma, CD133+ cancer stem cells | **metformin** 200 mg/kg ip, Q2D<br>**sodium lactate** 1680 mg/kg ip, Q2D | 15 | – | I |
| metformin_nac_hct116ldhalowb_ip | Li et al. (2026)<br>10.1038/s41467-026-77051-9 | Human cell line; HCT116 colorectal carcinoma, CD133+ cancer stem cells, low LDHA | **metformin** 200 mg/kg ip, Q2D | 10 | – | I |
| metformin_sw620hcd_ip | Li et al. (2026)<br>10.1038/s41467-026-77051-9 | Human cell line; SW620 colorectal carcinoma | **metformin** 200 mg/kg ip, Q2D | 10 | – | I |
| metformin_sw620lcd_ip | Li et al. (2026)<br>10.1038/s41467-026-77051-9 | Human cell line; SW620 colorectal carcinoma | **metformin** 200 mg/kg ip, Q2D | 10 | – | I |
| milademetan_mkl1_po | Ananthapadmanabhan et al. (2022)<br>10.1172/jci.insight.160513 | Human cell line; MKL-1 Merkel cell carcinoma s.c., NSG (female) | **milademetan** 25, 50, 100 mg/kg oral, QD | 33 | – | D, b |
| milademetan_pdx48396_po | Ananthapadmanabhan et al. (2022)<br>10.1172/jci.insight.160513 | PDX; Merkel cell carcinoma PDX 48396 s.c. | **milademetan** 50, 100 mg/kg oral, QD | 24 | – | D, b |
| mithramycin_tc32_ip | Kaufman et al. (2026)<br>10.1038/s41467-026-69488-9 | Human cell line; TC32 Ewing sarcoma (EWS::FLI1) | **mithramycin** 0.6 mg/kg ip, QD x7 (i.p. bolus); 4.2 mg/kg (total, continuous infusion over 7 days) ip, continuous i.p. infusion over 7 days (osmotic pump, 0.6 mg/kg/day) | 35 | – | I |
| mk0752_mcf7_po | Albain et al. (2026)<br>10.1172/jci.insight.172506 | Human cell line; MCF-7 ER+ breast carcinoma, control siRNA | **MK-0752** 75 mg/kg oral, QD, 3 days on / 4 days off, 4 weeks | 32 | – | D, l |
| mk0752_mcf7daxxkd_po | Albain et al. (2026)<br>10.1172/jci.insight.172506 | Human cell line; MCF-7 ER+ breast carcinoma, DAXX siRNA | **MK-0752** 75 mg/kg oral, QD, 3 days on / 4 days off, 4 weeks | 32 | – | D, l |
| mtx531_alpelisib_kpc65671_po | Whitehead et al. (2024)<br>10.1038/s43018-024-00781-6 | Syngeneic; KPC 65-671 murine pancreatic carcinoma (Kras, Trp53, Pdx1-Cre) | **alpelisib** 50 mg/kg oral, QD<br>**MTX-531** 100 mg/kg oral, QD | 24 | – | D, l |
| mtx531_cal27_po | Whitehead et al. (2024)<br>10.1038/s43018-024-00781-6 | Human cell line; CAL-27 HNSCC (PIK3CA wild type, EGFR amplified) | **MTX-531** 10, 100 mg/kg oral, QD | 18 | – | D, l |
| mtx531_cal33_po | Whitehead et al. (2024)<br>10.1038/s43018-024-00781-6 | Human cell line; CAL-33 HNSCC (PIK3CA H1047R) | **MTX-531** 25, 100 mg/kg oral, QD | 15 | yes | D, l |
| mtx531_cal33adv_po | Whitehead et al. (2024)<br>10.1038/s43018-024-00781-6 | Human cell line; CAL-33 HNSCC (PIK3CA H1047R), advanced tumours (about 500 mm<sup>3</sup> at first dose) | **MTX-531** 100 mg/kg oral, QD | 20 | – | D, l |
| mtx531_erlotinib_alpelisib_nci944545_po | Whitehead et al. (2024)<br>10.1038/s43018-024-00781-6 | PDX; NCI 944545-341-R HNSCC PDX (PIK3CA H1047R, HPV negative) | **MTX-531** 100 mg/kg oral, QD | 16 | – | D, l |
| mtx531_nci245127_po | Whitehead et al. (2024)<br>10.1038/s43018-024-00781-6 | PDX; NCI 245127-232-R HNSCC PDX (PIK3CA mutant) | **MTX-531** 100 mg/kg oral, QD | 12 | – | D, l |
| mtx531_nci354836_po | Whitehead et al. (2024)<br>10.1038/s43018-024-00781-6 | PDX; NCI 354836-022-R HNSCC PDX (PIK3CA mutant) | **MTX-531** 100 mg/kg oral, QD | 10 | – | D, l |
| mtx531_nci455876_po | Whitehead et al. (2024)<br>10.1038/s43018-024-00781-6 | PDX; NCI 455876-151-R HNSCC PDX (PIK3CA mutant) | **MTX-531** 100 mg/kg oral, QD | 16 | – | D, l |
| mtx531_nci848979_po | Whitehead et al. (2024)<br>10.1038/s43018-024-00781-6 | PDX; NCI 848979-319-R HNSCC PDX (PIK3CA mutant) | **MTX-531** 100 mg/kg oral, QD | 16 | – | D, l |
| mtx531_nci848979b_po | Whitehead et al. (2024)<br>10.1038/s43018-024-00781-6 | PDX; NCI 848979-319-R HNSCC PDX (PIK3CA mutant) | **MTX-531** 150 mg/kg oral, QD | 10 | – | D, l |
| mtx531_nci944545_po | Whitehead et al. (2024)<br>10.1038/s43018-024-00781-6 | PDX; NCI 944545-341-R HNSCC PDX (PIK3CA H1047R, HPV negative) | **MTX-531** 100 mg/kg oral, QD | 12 | – | D, l |
| mtx531_sotorasib_b8239_po | Whitehead et al. (2024)<br>10.1038/s43018-024-00781-6 | PDX; B8239 colorectal PDX (KRAS G12C, PIK3CA H1047R) | **sotorasib (AMG-510)** 100 mg/kg oral, QD<br>**MTX-531** 100 mg/kg oral, QD | 15 | – | D, l |
| mtx531_sotorasib_b8324_po | Whitehead et al. (2024)<br>10.1038/s43018-024-00781-6 | PDX; B8324 colorectal PDX (KRAS G12C, PIK3CA E542K; from a patient after sotorasib and panitumumab) | **sotorasib (AMG-510)** 100 mg/kg oral, QD<br>**MTX-531** 100 mg/kg oral, QD | 15 | – | D, l |
| mtx531_sotorasib_miapaca2_po | Whitehead et al. (2024)<br>10.1038/s43018-024-00781-6 | Human cell line; MIA PaCa-2 pancreatic carcinoma (KRAS G12C) | **sotorasib (AMG-510)** 100 mg/kg oral, QD<br>**MTX-531** 100 mg/kg oral, QD | 15 | – | D, l |
| mtx531_sotorasib_nci135848_po | Whitehead et al. (2024)<br>10.1038/s43018-024-00781-6 | PDX; NCI 135848-042-T colorectal PDX (KRAS G12C, MTOR S2215F, ERBB2 S310F) | **sotorasib (AMG-510)** 100 mg/kg oral, QD<br>**MTX-531** 100 mg/kg oral, QD | 15 | – | D, l |
| mtx531_trametinib_cn0375f725_po | Whitehead et al. (2024)<br>10.1038/s43018-024-00781-6 | PDX; NCI CN0375-F725 colorectal PDX (KRAS A146T) | **trametinib** 1 mg/kg oral, QD<br>**MTX-531** 100 mg/kg oral, QD | 15 | – | D, l |
| mtx531_trametinib_umcrc14929_po | Whitehead et al. (2024)<br>10.1038/s43018-024-00781-6 | PDX; UM-CRC 14-929 colorectal PDX (BRAF V600E) | **trametinib** 1 mg/kg oral, QD<br>**MTX-531** 100 mg/kg oral, QD | 15 | – | D, l |
| navitoclax_wm3903r_po | Vashisht Gopal et al. (2026)<br>10.1038/s41467-026-74691-9 | PDX; WM3903_R melanoma PDX (BRAF V600E; from a patient progressing on vemurafenib) | **navitoclax** 75 mg/kg diet, continuous in diet (average daily intake)<br>**venetoclax** 75 mg/kg diet, continuous in diet (average daily intake) | 20 | – | I |
| navitoclax_wm3908r_po | Vashisht Gopal et al. (2026)<br>10.1038/s41467-026-74691-9 | PDX; WM3908_R melanoma PDX (BRAF V600E; from a patient progressing on vemurafenib) | **navitoclax** 75 mg/kg diet, continuous in diet (average daily intake)<br>**venetoclax** 75 mg/kg diet, continuous in diet (average daily intake) | 18 | – | I |
| navitoclax_wm3960r_po | Vashisht Gopal et al. (2026)<br>10.1038/s41467-026-74691-9 | PDX; WM3960_R melanoma PDX (BRAF V600E; from a patient progressing on dabrafenib + trametinib) | **navitoclax** 75 mg/kg diet, continuous in diet (average daily intake)<br>**venetoclax** 75 mg/kg diet, continuous in diet (average daily intake) | 18 | – | I |
| navitoclax_wm3960rlt_po | Vashisht Gopal et al. (2026)<br>10.1038/s41467-026-74691-9 | PDX; WM3960_R melanoma PDX (BRAF V600E; from a patient progressing on dabrafenib + trametinib) | **navitoclax** 75 mg/kg diet, continuous in diet (average daily intake) | 18 | – | I |
| navitoclax_wm3960rmcl1_po | Vashisht Gopal et al. (2026)<br>10.1038/s41467-026-74691-9 | Human cell line; WM3960_R-MCL1, melanoma cells derived from the PDX WM3960_R, overexpressing MCL1 (BRAF V600E) | **navitoclax** 75 mg/kg diet, continuous in diet (average daily intake) | 15 | – | I |
| navitoclax_wm3960rvec_po | Vashisht Gopal et al. (2026)<br>10.1038/s41467-026-74691-9 | Human cell line; WM3960_R-vec, melanoma cells derived from the PDX WM3960_R, vector control (BRAF V600E) | **navitoclax** 75 mg/kg diet, continuous in diet (average daily intake) | 12 | – | I |
| navitoclax_wm3965r_po | Vashisht Gopal et al. (2026)<br>10.1038/s41467-026-74691-9 | PDX; WM3965_R melanoma PDX (BRAF V600E; from a patient progressing on vemurafenib) | **navitoclax** 75 mg/kg diet, continuous in diet (average daily intake) | 12 | – | I |
| navitoclax_wm3983r_po | Vashisht Gopal et al. (2026)<br>10.1038/s41467-026-74691-9 | PDX; WM3983_R melanoma PDX (BRAF V600K; from a patient progressing on vemurafenib) | **navitoclax** 75 mg/kg diet, continuous in diet (average daily intake) | 18 | – | I |
| navitoclax_wm4008r_po | Vashisht Gopal et al. (2026)<br>10.1038/s41467-026-74691-9 | PDX; WM4008_R melanoma PDX (BRAF V600K; from a patient progressing on dabrafenib) | **navitoclax** 75 mg/kg diet, continuous in diet (average daily intake) | 17 | – | I |
| navitoclax_wm4061_po | Vashisht Gopal et al. (2026)<br>10.1038/s41467-026-74691-9 | PDX; WM4061 melanoma PDX (BRAF V600E; from a patient without prior targeted therapy) | **navitoclax** 75 mg/kg diet, continuous in diet (average daily intake) | 12 | – | I |
| navitoclax_wm4070r_po | Vashisht Gopal et al. (2026)<br>10.1038/s41467-026-74691-9 | PDX; WM4070_R melanoma PDX (BRAF V600K; from a patient progressing on vemurafenib) | **navitoclax** 75 mg/kg diet, continuous in diet (average daily intake)<br>**venetoclax** 75 mg/kg diet, continuous in diet (average daily intake) | 19 | – | I |
| navitoclax_wm4200r_po | Vashisht Gopal et al. (2026)<br>10.1038/s41467-026-74691-9 | PDX; WM4200_R melanoma PDX (BRAF V600E; from a patient progressing on vemurafenib + trametinib) | **navitoclax** 75 mg/kg diet, continuous in diet (average daily intake) | 20 | – | I |
| navitoclax_wm4249r_po | Vashisht Gopal et al. (2026)<br>10.1038/s41467-026-74691-9 | PDX; WM4249_R melanoma PDX (BRAF V600E; from a patient progressing on vemurafenib) | **navitoclax** 75 mg/kg diet, continuous in diet (average daily intake) | 13 | – | I |
| navitoclax_wm4262r_po | Vashisht Gopal et al. (2026)<br>10.1038/s41467-026-74691-9 | PDX; WM4262_R melanoma PDX (BRAF V600E; from a patient progressing on dabrafenib + trametinib) | **navitoclax** 75 mg/kg diet, continuous in diet (average daily intake)<br>**venetoclax** 75 mg/kg diet, continuous in diet (average daily intake) | 19 | – | I |
| navitoclax_wm4376_po | Vashisht Gopal et al. (2026)<br>10.1038/s41467-026-74691-9 | PDX; WM4376 melanoma PDX (BRAF V600E; from a patient without prior targeted therapy) | **navitoclax** 75 mg/kg diet, continuous in diet (average daily intake) | 12 | – | I |
| navitoclax_wm4380r_po | Vashisht Gopal et al. (2026)<br>10.1038/s41467-026-74691-9 | PDX; WM4380_R melanoma PDX (BRAF V600E; from a patient progressing on dabrafenib + pembrolizumab) | **navitoclax** 75 mg/kg diet, continuous in diet (average daily intake)<br>**venetoclax** 75 mg/kg diet, continuous in diet (average daily intake) | 18 | – | I |
| nhwd870_h526_po | Yin et al. (2020)<br>10.1038/s41467-020-15290-0 | Human cell line; NCI-H526 small-cell lung cancer | **NHWD-870** 0.75, 1.5, 3 mg/kg oral, QD x 21 days; 1.5 mg/kg oral, BID x 21 days<br>**NHWD-551 (BMS-986158)** 3 mg/kg oral, QD x 21 days | 36 | – | I |
| olomorasib_el3187_po | Peng et al. (2026)<br>10.1038/s41467-026-72650-y | PDX; EL3187 KRAS G12C NSCLC patient-derived xenograft | **olomorasib (LY3537982)** 1, 3, 10 mg/kg oral, BID x 28 days | 20 | – | D, e |
| olomorasib_h1373_po | Peng et al. (2026)<br>10.1038/s41467-026-72650-y | Human cell line; NCI-H1373 KRAS G12C NSCLC | **olomorasib (LY3537982)** 5, 10 mg/kg oral, BID x 28 days; 30 mg/kg oral, QD x 28 days | 24 | – | D, e |
| olomorasib_h358_po | Peng et al. (2026)<br>10.1038/s41467-026-72650-y | Human cell line; NCI-H358 KRAS G12C NSCLC | **olomorasib (LY3537982)** 5, 10, 30 mg/kg oral, BID x 28 days | 24 | – | D, e |
| olomorasib_miapaca2_po | Peng et al. (2026)<br>10.1038/s41467-026-72650-y | Human cell line; MIA PaCa-2 KRAS G12C pancreatic cancer | **olomorasib (LY3537982)** 5, 10, 30 mg/kg oral, BID x 28 days | 24 | – | D, e |
| olomorasib_sw1463_po | Peng et al. (2026)<br>10.1038/s41467-026-72650-y | Human cell line; SW1463 KRAS G12C colorectal cancer | **olomorasib (LY3537982)** 5, 10, 30 mg/kg oral, BID x 28 days | 24 | – | D, e |
| pav617_a549_ip | Lingappa et al. (2024)<br>10.1098/rsob.240210<br>CC0 1.0 | Human cell line; A549 NSCLC, 1e6 cells in Matrigel s.c. left flank | **PAV-617** 10 mg/kg ip, QD<br>**gemcitabine** 100 mg/kg ip, BIW | 18 | – | D, b |
| pav951_a549_iv | Lingappa et al. (2024)<br>10.1098/rsob.240210<br>CC0 1.0 | Human cell line; A549 NSCLC, 1e6 cells in Matrigel s.c. left flank | **PAV-951** 1.5 mg/kg iv, QD<br>**gemcitabine** 100 mg/kg iv, BIW | 18 | – | D, b |
| pav951_ht29_iv | Lingappa et al. (2024)<br>10.1098/rsob.240210<br>CC0 1.0 | Human cell line; HT-29 CRC, 5e6 cells in Matrigel s.c. left flank | **PAV-951** 3 mg/kg iv, TIW<br>**irinotecan** 60 mg/kg ip, Q4D | 18 | – | D, b |
| pclx001_dlbcl3pdx_sc | Beauchamp et al. (2020)<br>10.1038/s41467-020-18998-1 | PDX; DLBCL3 diffuse large B-cell lymphoma PDX (chemo-refractory patient) | **PCLX-001 (zelenirstat)** 20 mg/kg sc, QD; 50 mg/kg sc, QD 9 on / 3 off / 9 on | 24 | – | D, b |
| pclx001_dohh2_sc | Beauchamp et al. (2020)<br>10.1038/s41467-020-18998-1 | Human cell line; DOHH2 B-cell (follicular/transformed) lymphoma | **PCLX-001 (zelenirstat)** 10, 20 mg/kg sc, QD; 50 mg/kg sc, Q2D | 40<sup>†</sup> | – | D, b |
| pemigatinib_antipd1_rec1_po | Cheng et al. (2026)<br>10.1038/s41467-026-72544-z | GEMM-derived transplant; Rec1 recurrent serous-like endometrial carcinoma (from APM after PIK3CA H1047R withdrawal) | **anti-mouse PD-1 (332.8H3)** 200 µg/mouse ip, every 3 days<br>**pemigatinib** 1 mg/kg oral, QD, every day | 24 | – | D, l |
| peptide2012_b16f10_ip | Reyes et al. (2025)<br>10.1038/s41467-025-57196-9 | Syngeneic; B16F10 melanoma | **peptide 2012 (stapled paxillin LD2 mimetic)** 20 mg/kg ip, QD for 20 days | 16 | – | I |
| pf07293623_enzalutamide_lucap176_po | Mishra et al. (2026)<br>10.1172/jci199838 | PDX; LuCaP 176 | **PF-07293623** 50 mg/kg oral, BID for 30 days<br>**enzalutamide** 10 mg/kg oral, QD for 30 days | 22 | – | I |
| pf07293623_lucap35cs_po | Mishra et al. (2026)<br>10.1172/jci199838 | PDX; LuCaP 35CS | **PF-07293623** 50 mg/kg oral, BID for 30 days | 13 | – | I |
| phenformin_antipd1_mt4788_ip | Totten et al. (2021)<br>10.1038/s41467-021-23396-2 | Syngeneic; MT4788 breast cancer (MMTV-PyMT derived) | **phenformin** 50 mg/kg ip, QD, every day<br>**anti-mouse PD-1 (RMP1-14)** 100 µg/mouse ip, every 3 days | 25 | – | I |
| phenformin_mt4788b_ip | Totten et al. (2021)<br>10.1038/s41467-021-23396-2 | Syngeneic; MT4788 breast cancer (MMTV-PyMT derived) | **phenformin** 50 mg/kg ip, QD, every day | 13 | – | I |
| phenformin_mt4788cd8ko_ip | Totten et al. (2021)<br>10.1038/s41467-021-23396-2 | Syngeneic; MT4788 breast cancer (MMTV-PyMT derived) in CD8-/- mice | **phenformin** 50 mg/kg ip, QD, every day | 23 | – | I |
| phenformin_mt4788ifngko_ip | Totten et al. (2021)<br>10.1038/s41467-021-23396-2 | Syngeneic; MT4788 breast cancer (MMTV-PyMT derived) in IFNg-/- mice | **phenformin** 50 mg/kg ip, QD, every day | 15 | – | I |
| phenformin_polyic_4t1537_ip | Totten et al. (2021)<br>10.1038/s41467-021-23396-2 | Syngeneic; 4T1-537 breast cancer | **phenformin** 50 mg/kg ip, QD, every day<br>**polyIC (high molecular weight)** 50 µg/mouse ip, every 2 days from 2 days before phenformin | 26 | – | I |
| phenformin_polyic_mt4788_ip | Totten et al. (2021)<br>10.1038/s41467-021-23396-2 | Syngeneic; MT4788 breast cancer (MMTV-PyMT derived) | **phenformin** 50 mg/kg ip, QD, every day<br>**polyIC (high molecular weight)** 50 µg/mouse ip, every 2 days from 2 days before phenformin | 55 | – | I |
| phenformin_polyic_mt4788dose_ip | Totten et al. (2021)<br>10.1038/s41467-021-23396-2 | Syngeneic; MT4788 breast cancer (MMTV-PyMT derived) | **phenformin** 50 mg/kg ip, QD, every day | 16 | – | I |
| phenformin_polyic_mt4788stat1ko_ip | Totten et al. (2021)<br>10.1038/s41467-021-23396-2 | Syngeneic; MT4788-STAT1-KO breast cancer (MMTV-PyMT derived) | **phenformin** 50 mg/kg ip, QD, every day<br>**polyIC (high molecular weight)** 50 µg/mouse ip, every 2 days from 2 days before phenformin | 24 | – | I |
| phenformin_polyic_mt4788stat1wt_ip | Totten et al. (2021)<br>10.1038/s41467-021-23396-2 | Syngeneic; MT4788-STAT1-WT breast cancer (MMTV-PyMT derived) | **phenformin** 50 mg/kg ip, QD, every day<br>**polyIC (high molecular weight)** 50 µg/mouse ip, every 2 days from 2 days before phenformin | 24 | – | I |
| phenformin_vsv_mt4788_ip | Totten et al. (2021)<br>10.1038/s41467-021-23396-2 | Syngeneic; MT4788 breast cancer (MMTV-PyMT derived) | **phenformin** 50 mg/kg ip, QD, every day | 15 | – | I |
| pralatrexate_rh28_ip | Zimmerman et al. (2026)<br>10.1038/s41467-026-73749-y | Human cell line; RH28 (human fusion-positive rhabdomyosarcoma cell line) | **vincristine** 1 mg/kg ip, QW<br>**pralatrexate** 60 mg/kg ip, BIW, 2 weeks on / 1 week off, 3 cycles | 14 | – | I |
| pralatrexate_rh30_ip | Zimmerman et al. (2026)<br>10.1038/s41467-026-73749-y | Human cell line; RH30 (human fusion-positive rhabdomyosarcoma cell line) | **vincristine** 1 mg/kg ip, QW<br>**pralatrexate** 60 mg/kg ip, BIW, 2 weeks on / 1 week off | 15 | – | I |
| pralatrexate_rh4_ip | Zimmerman et al. (2026)<br>10.1038/s41467-026-73749-y | Human cell line; RH4 (human fusion-positive rhabdomyosarcoma cell line) | **5-fluorouracil** 67 mg/kg ip, QW<br>**raltitrexed** 7.5 mg/kg ip, QD, 5 days on / 2 days off, 2 weeks<br>**pralatrexate** 60 mg/kg ip, BIW<br>**vincristine** 1 mg/kg ip, QW | 47 | – | I |
| pralatrexate_vinorelbine_rh28_ip | Zimmerman et al. (2026)<br>10.1038/s41467-026-73749-y | Human cell line; RH28 (human fusion-positive rhabdomyosarcoma cell line) | **pralatrexate** 60 mg/kg ip, BIW (Mon, Thu) in even weeks<br>**vinorelbine** 10 mg/kg ip, QW (Mon); 10 mg/kg ip, QW (Mon) in odd weeks | 38 | – | I |
| pralsetinib_baf3_kif5bret_po | Miyazaki et al. (2023)<br>10.1038/s43018-023-00630-y | Murine cell line; Ba/F3 expressing KIF5B-RET (wild type) (engineered murine pro-B cells) | **vepafestinib (TAS0953/HM06)** 50 mg/kg oral, BID<br>**pralsetinib** 3, 10, 30, 60 mg/kg oral, BID | 30<sup>†</sup> | – | I |
| quisinostat_u87_ip | Lo Cascio et al. (2023)<br>10.1172/jci.insight.167081 | Human cell line; U87 (U87-MG) glioblastoma cell line | **quisinostat** 10 mg/kg ip, TIW (Monday, Wednesday, Friday)<br>**ionising radiation** 2 Gy flank irradiation, 2 Gy fractions Monday, Wednesday, Friday in the first week only (6 Gy in total) | 30 | yes | I |
| rly01_hct15_ip | Shen et al. (2025)<br>10.1172/JCI185278 | Human cell line; HCT15 colorectal (KRAS G13D) s.c., athymic nude (male) | **RLY01** 25, 50 mg/kg ip, QD | 18 | – | D, b |
| rly01_kras_g12v_pdx_ip | Shen et al. (2025)<br>10.1172/JCI185278 | PDX; KRAS G12V colon PDX s.c., athymic nude (male) | **RLY01** 25, 50 mg/kg ip, QD | 21 | – | D, b |
| rp1664_cogn424x_po | Soria-Bretones et al. (2026)<br>10.1038/s41467-026-74061-5 | PDX; COG-N-424x neuroblastoma patient-derived xenograft (17q gain) | **RP-1664** 100, 225, 450 ppm in diet (mg RP-1664 per kg chow) diet, in diet, continuous for 6 weeks, then two cycles of 1 week on / 1 week off | 24 | – | D, e |
| rp1664_mcf7_po | Soria-Bretones et al. (2026)<br>10.1038/s41467-026-74061-5 | Human cell line; MCF7 ER+ breast carcinoma (TRIM37 gain, TP53 wild-type), estradiol-supplemented | **RP-1664** 300, 600 ppm in diet (mg RP-1664 per kg chow) diet, continuous in diet; 600 ppm in diet (mg RP-1664 per kg chow) diet, in diet, 7 days on / 7 days off; 600 ppm in diet (mg RP-1664 per kg chow) diet, in diet, 14 days on / 7 days off | 30 | – | D, e |
| rpt04402_a549_po | Raines et al. (2025)<br>10.1172/jci193790 | Human cell line; A549 KRAS-mutant NSCLC, empty-vector (EV) control line | **RPT04402 (440-2)** 10, 100 mg/kg oral, QD | 30 | – | I |
| rpt04402_a549_qod_po | Raines et al. (2025)<br>10.1172/jci193790 | Human cell line; A549 KRAS-mutant NSCLC | **RPT04402 (440-2)** 100, 300 mg/kg oral, QOD | 25 | – | I |
| rpt04402_a549b56ako_po | Raines et al. (2025)<br>10.1172/jci193790 | Human cell line; A549 KRAS-mutant NSCLC, PP2A B56alpha (PPP2R5A) knockout (CRISPR/Cas9) | **RPT04402 (440-2)** 10, 100 mg/kg oral, QD | 27 | – | I |
| rpt04402_adagrasib_h358_po | Raines et al. (2025)<br>10.1172/jci193790 | Human cell line; NCI-H358 KRAS G12C NSCLC | **adagrasib** 30 mg/kg oral, QD<br>**RPT04402 (440-2)** 1, 5, 10 mg/kg oral, QD | 54 | – | I |
| rpt04402_h441_po | Raines et al. (2025)<br>10.1172/jci193790 | Human cell line; NCI-H441 KRAS-mutant NSCLC | **RPT04402 (440-2)** 10, 30 mg/kg oral, QD | 30 | – | I |
| rpt04402_h460_po | Raines et al. (2025)<br>10.1172/jci193790 | Human cell line; NCI-H460 KRAS-mutant NSCLC | **RPT04402 (440-2)** 10 mg/kg oral, QD | 19 | – | I |
| rpt04402_trametinib_a549_po | Raines et al. (2025)<br>10.1172/jci193790 | Human cell line; A549 KRAS-mutant NSCLC | **trametinib** 1 mg/kg oral, QD<br>**RPT04402 (440-2)** 30 mg/kg oral, QD | 28 | – | I |
| sar877_ct26hpdl1_iv | Pratumchai et al. (2026)<br>10.1172/jci.insight.198701 | Syngeneic; CT26-huPD-L1 colon carcinoma | **SAR’877** 0.5, 1, 3, 6, 12 mg/kg iv, single | 36 | – | D, b |
| selpercatinib_baf3_kif5bret_po | Miyazaki et al. (2023)<br>10.1038/s43018-023-00630-y | Murine cell line; Ba/F3 expressing KIF5B-RET (wild type) (engineered murine pro-B cells) | **vepafestinib (TAS0953/HM06)** 50 mg/kg oral, BID<br>**selpercatinib** 3, 10, 30, 100 mg/kg oral, BID | 30<sup>†</sup> | – | I |
| sns101m2_mc38_ip | Thisted et al. (2024)<br>10.1038/s41467-024-47256-x | Syngeneic; MC38 colon adenocarcinoma in human VISTA knock-in mice | **anti-mouse PD-1 (RMP1-14)** 1 mg/kg ip, BIW (twice weekly) for 3 weeks<br>**SNS-101-m2** 10, 30 mg/kg ip, TIW (three times weekly) for 3 weeks | 40 | – | D, e |
| snx6316_j000077451_po | Li et al. (2024)<br>10.1172/jci176709 | PDX; J000077451 CRPC PDX (AR-positive; brain metastasis, The Jackson Laboratory) | **SNX631-6** 500 ppm in diet (mg SNX631-6 per kg chow) diet, continuous in diet | 8 | – | D, l |
| snx6316_myccapcrfvb_cas_po | Li et al. (2024)<br>10.1172/jci176709 | Syngeneic; MYC-CaP-CR castration-resistant, MYC-driven murine prostate cancer | **SNX631-6** 500 ppm in diet (mg SNX631-6 per kg chow) diet, continuous in diet | 18 | – | D, l |
| snx6316_myccapcrfvb_intact_po | Li et al. (2024)<br>10.1172/jci176709 | Syngeneic; MYC-CaP-CR castration-resistant, MYC-driven murine prostate cancer | **SNX631-6** 500 ppm in diet (mg SNX631-6 per kg chow) diet, continuous in diet | 20 | – | D, l |
| snx6316_myccapcrnsg_po | Li et al. (2024)<br>10.1172/jci176709 | Murine cell line; MYC-CaP-CR castration-resistant, MYC-driven murine prostate cancer | **SNX631-6** 500 ppm in diet (mg SNX631-6 per kg chow) diet, continuous in diet | 30 | – | D, l |
| snx631_cg0509_po | Li et al. (2024)<br>10.1172/jci176709 | PDX; CG0509 CRPC PDX (AR-positive) | **SNX631** 500 ppm in diet (mg SNX631 per kg chow) diet, continuous in diet | 18 | – | D, l |
| snx631_rv1luc_cas_po | Li et al. (2024)<br>10.1172/jci176709 | Human cell line; 22Rv1-Luc (Rv1-Luc) castration-resistant prostate cancer | **SNX631** 30 mg/kg oral, BID | 20 | – | D, l |
| snx631_rv1luc_intact_po | Li et al. (2024)<br>10.1172/jci176709 | Human cell line; 22Rv1-Luc (Rv1-Luc) castration-resistant prostate cancer | **SNX631** 30 mg/kg oral, BID | 11 | – | D, l |
| snx631_rv1wt_cas_po | Li et al. (2024)<br>10.1172/jci176709 | Human cell line; 22Rv1 (Rv1-WT) castration-resistant prostate cancer | **SNX631** 500 ppm in diet (mg SNX631 per kg chow) diet, continuous in diet | 20 | – | D, l |
| snx631_rv1wt_intact_po | Li et al. (2024)<br>10.1172/jci176709 | Human cell line; 22Rv1 (Rv1-WT) castration-resistant prostate cancer | **SNX631** 500 ppm in diet (mg SNX631 per kg chow) diet, continuous in diet | 20 | – | D, l |
| snx631_rv1wtnude_sol_po | Li et al. (2024)<br>10.1172/jci176709 | Human cell line; 22Rv1 (Rv1-WT) castration-resistant prostate cancer | **SNX631** 30 mg/kg oral, QD; 15, 30 mg/kg oral, BID | 40 | – | D, l |
| snx631_rv1wtnude_susp_po | Li et al. (2024)<br>10.1172/jci176709 | Human cell line; 22Rv1 (Rv1-WT) castration-resistant prostate cancer | **SNX631** 25, 50 mg/kg oral, BID; 50 mg/kg oral, QD | 40 | – | D, l |
| snx631_sm0310_cas_po | Li et al. (2024)<br>10.1172/jci176709 | PDX; SM0310 CRPC PDX (AR-positive) | **SNX631** 500 ppm in diet (mg SNX631 per kg chow) diet, continuous in diet | 9 | – | D, l |
| snx631_sm0310_intact_po | Li et al. (2024)<br>10.1172/jci176709 | PDX; SM0310 CRPC PDX (AR-positive) | **SNX631** 500 ppm in diet (mg SNX631 per kg chow) diet, continuous in diet | 18 | – | D, l |
| stock2s26016_sw480_ip | Sato et al. (2020)<br>10.1038/s42003-020-01386-2 | Human cell line; SW480 colorectal carcinoma (APC-mutant) | **STOCK2S-26016** 5 mg/kg ip, BIW | 10 | – | D, b |
| tipifarnib_osimertinib_lu0387_po | Figarol et al. (2024)<br>10.1038/s41467-024-49360-4 | PDX; LU0387 NSCLC PDX (EGFR exon 20 insertion) | **osimertinib** 25 mg/kg oral, QD, 5 days per week | 16 | – | I |
| tno155_iacs13909_miapaca2_po | Miao et al. (2024)<br>10.1172/JCI177142 | Human cell line; MIA PaCa-2 pancreatic ductal adenocarcinoma (KRAS G12C) | **TNO155** 50 mg/kg oral, BID<br>**IACS-13909** 50 mg/kg oral, QD<br>**chloroquine** 50 mg/kg oral, QD | 49 | – | I |
| trametinib_a375_8hum_po | Henderson et al. (2023)<br>10.12688/f1000research.122987.2 | Human cell line; A375 human melanoma (BRAF V600E), 5e6 cells s.c. one flank | **trametinib** 0.3524 mg/kg oral, QD | 7 | – | D, b |
| trametinib_a549_po | Raines et al. (2025)<br>10.1172/jci193790 | Human cell line; A549 KRAS-mutant NSCLC, empty-vector (EV) control line | **trametinib** 1 mg/kg oral, QD | 20 | – | I |
| trametinib_a549lcmt1ko_po | Raines et al. (2025)<br>10.1172/jci193790 | Human cell line; A549 KRAS-mutant NSCLC, LCMT1 knockout (CRISPR/Cas9, gRNA #1) | **trametinib** 1 mg/kg oral, QD | 18 | – | I |
| trametinib_chloroquine_tno155_miapaca2_po | Miao et al. (2024)<br>10.1172/JCI177142 | Human cell line; MIA PaCa-2 pancreatic ductal adenocarcinoma (KRAS G12C) | **trametinib** 0.25 mg/kg oral, QD | 16 | – | I |
| trametinib_cisplatin_dfci112_mixed | Ogino et al. (2026)<br>10.1172/jci.insight.197008 | Human cell line; DFCI112F / DFCI112Ad 4:1 transformed SCLC | **trametinib** 1 mg/kg oral, QD; nominal through final reported visit<br>**cisplatin** 4 mg/kg ip, QW; nominal through final reported visit | 24<sup>†</sup> | – | D, l |
| trametinib_navitoclax_wm4224_po | Vashisht Gopal et al. (2026)<br>10.1038/s41467-026-74691-9 | PDX; WM4224 melanoma PDX (NRAS Q61R; from a patient without prior targeted therapy) | **navitoclax** 75 mg/kg diet, continuous in diet (average daily intake)<br>**trametinib** 1 mg/kg diet, continuous in diet (average daily intake) | 30 | – | I |
| trametinib_navitoclax_wm4257_po | Vashisht Gopal et al. (2026)<br>10.1038/s41467-026-74691-9 | PDX; WM4257 melanoma PDX (NRAS Q61K; from a patient without prior targeted therapy) | **navitoclax** 75 mg/kg diet, continuous in diet (average daily intake)<br>**trametinib** 1 mg/kg diet, continuous in diet (average daily intake) | 18 | – | I |
| trametinib_navitoclax_wm4339_po | Vashisht Gopal et al. (2026)<br>10.1038/s41467-026-74691-9 | PDX; WM4339 melanoma PDX (BRAF wild-type; from a patient without prior targeted therapy) | **navitoclax** 75 mg/kg diet, continuous in diet (average daily intake)<br>**trametinib** 1 mg/kg diet, continuous in diet (average daily intake) | 19 | – | I |
| trametinib_nilotinib_osummer12_po | Tripathi et al. (2026)<br>10.1038/s41467-026-76864-y | Syngeneic; OSUMMER.12 melanoma (Nras Q61R/Q61R) | **trametinib** 0.85 mg/kg oral, QD | 13 | – | I |
| trametinib_tno155_iacs13909_hct116_po | Miao et al. (2024)<br>10.1172/JCI177142 | Human cell line; HCT 116 colorectal carcinoma (KRAS G13D) | **TNO155** 40 mg/kg oral, BID<br>**IACS-13909** 40 mg/kg oral, QD<br>**trametinib** 0.25 mg/kg oral, QD | 33 | – | I |
| trametinib_tno155_iacs13909_miapaca2_po | Miao et al. (2024)<br>10.1172/JCI177142 | Human cell line; MIA PaCa-2 pancreatic ductal adenocarcinoma (KRAS G12C) | **TNO155** 40 mg/kg oral, BID<br>**IACS-13909** 40 mg/kg oral, QD<br>**trametinib** 0.25 mg/kg oral, QD | 21 | – | I |
| trametinib_venetoclax_wm4257mcl1_po | Vashisht Gopal et al. (2026)<br>10.1038/s41467-026-74691-9 | Human cell line; WM4257-MCL1, melanoma cells derived from the PDX WM4257, overexpressing MCL1 (NRAS Q61K) | **venetoclax** 75 mg/kg diet, continuous in diet (average daily intake)<br>**trametinib** 1 mg/kg diet, continuous in diet (average daily intake) | 19 | – | I |
| trametinib_venetoclax_wm4257vec_po | Vashisht Gopal et al. (2026)<br>10.1038/s41467-026-74691-9 | Human cell line; WM4257-vec, melanoma cells derived from the PDX WM4257, vector control (NRAS Q61K) | **venetoclax** 75 mg/kg diet, continuous in diet (average daily intake)<br>**trametinib** 1 mg/kg diet, continuous in diet (average daily intake) | 21 | – | I |
| vepafestinib_baf3_kif5bret_po | Miyazaki et al. (2023)<br>10.1038/s43018-023-00630-y | Murine cell line; Ba/F3 expressing KIF5B-RET (wild type) (engineered murine pro-B cells) | **vepafestinib (TAS0953/HM06)** 12.5, 25, 50 mg/kg oral, BID | 24<sup>†</sup> | – | I |
| vepafestinib_baf3_kif5bretg810r_highdose_po | Miyazaki et al. (2023)<br>10.1038/s43018-023-00630-y | Murine cell line; Ba/F3 expressing KIF5B-RET G810R (solvent front mutation) (engineered murine pro-B cells) | **vepafestinib (TAS0953/HM06)** 50 mg/kg oral, BID<br>**selpercatinib** 30 mg/kg oral, BID<br>**pralsetinib** 30 mg/kg oral, BID | 20<sup>†</sup> | – | I |
| vepafestinib_baf3_kif5bretg810r_lowdose_po | Miyazaki et al. (2023)<br>10.1038/s43018-023-00630-y | Murine cell line; Ba/F3 expressing KIF5B-RET G810R (solvent front mutation) (engineered murine pro-B cells) | **vepafestinib (TAS0953/HM06)** 10 mg/kg oral, BID<br>**selpercatinib** 10 mg/kg oral, BID<br>**pralsetinib** 10 mg/kg oral, BID | 20<sup>†</sup> | – | I |
| vepafestinib_eclc5_po | Miyazaki et al. (2023)<br>10.1038/s43018-023-00630-y | Human cell line; ECLC5 (ECLC5B) non-small cell lung cancer, TRIM33-RET fusion | **vandetanib** 100 mg/kg oral, QD<br>**vepafestinib (TAS0953/HM06)** 25, 50 mg/kg oral, BID; 50, 100 mg/kg oral, QD | 30 | – | I |
| vepafestinib_lc2ad_po | Miyazaki et al. (2023)<br>10.1038/s43018-023-00630-y | Human cell line; LC-2/ad non-small cell lung cancer, CCDC6-RET fusion | **vepafestinib (TAS0953/HM06)** 25, 50 mg/kg oral, BID; 50 mg/kg oral, QD | 22<sup>†</sup> | – | I |
| vepafestinib_luad0057as1_po | Miyazaki et al. (2023)<br>10.1038/s43018-023-00630-y | PDX; LUAD-0057AS1 lung adenocarcinoma PDX, CCDC6-RET fusion (from a patient with poor response to cabozantinib) | **vandetanib** 50 mg/kg oral, QD<br>**vepafestinib (TAS0953/HM06)** 50 mg/kg oral, BID; 100 mg/kg oral, QD<br>**cabozantinib** 30 mg/kg oral, QD | 40 | – | I |
| vepafestinib_luad0077as1_po | Miyazaki et al. (2023)<br>10.1038/s43018-023-00630-y | PDX; LUAD-0077AS1 lung adenocarcinoma PDX, KIF5B-RET fusion | **vepafestinib (TAS0953/HM06)** 50 mg/kg oral, BID; 100 mg/kg oral, QD<br>**pralsetinib** 15, 30 mg/kg oral, BID<br>**selpercatinib** 10 mg/kg oral, BID | 30 | – | I |
| vepafestinib_luad0087as2_po | Miyazaki et al. (2023)<br>10.1038/s43018-023-00630-y | PDX; LUAD-0087AS2 lung adenocarcinoma PDX, KIF5B-RET fusion | **vepafestinib (TAS0953/HM06)** 50 mg/kg oral, BID; 100 mg/kg oral, QD<br>**pralsetinib** 30 mg/kg oral, BID<br>**selpercatinib** 30 mg/kg oral, BID | 25 | – | I |
| vepafestinib_nih3t3_ccdc6ret_po | Miyazaki et al. (2023)<br>10.1038/s43018-023-00630-y | Murine cell line; NIH-3T3 expressing a CCDC6-RET fusion cDNA (engineered murine fibroblast) | **vandetanib** 100 mg/kg oral, QD<br>**vepafestinib (TAS0953/HM06)** 12.5, 25, 50 mg/kg oral, BID; 25, 50, 100 mg/kg oral, QD | 40 | – | I |
| wnkinh13_sw480_ip | Sato et al. (2020)<br>10.1038/s42003-020-01386-2 | Human cell line; SW480 colorectal carcinoma (APC-mutant) | **WNK inhibitor #13** 5, 10 mg/kg ip, BIW | 15 | – | D, b |
| ytp75_h292_po | Chapeau et al. (2024)<br>10.1038/s43018-024-00754-9 | Human cell line; NCI-H292 lung mucoepidermoid carcinoma (NF2 loss of function) | **YTP-75** 120, 240 mg/kg oral, QD | 15 | – | I |
| ytp75_msto211h_po | Chapeau et al. (2024)<br>10.1038/s43018-024-00754-9 | Human cell line; MSTO-211H mesothelioma (biphasic) | **YTP-75** 20, 250 mg/kg oral, QD | 16 | – | I |
| ytp75_msto211hb_po | Chapeau et al. (2024)<br>10.1038/s43018-024-00754-9 | Human cell line; MSTO-211H mesothelioma (biphasic) | **YTP-75** 60 mg/kg oral, QD | 12 | yes | I |
| ytp75_pxf1118_po | Chapeau et al. (2024)<br>10.1038/s43018-024-00754-9 | PDX; PXF1118 mesothelioma PDX (Charles River collection) | **YTP-75** 240 mg/kg oral, QD | 10 | – | I |
| ytp75_pxf1752_po | Chapeau et al. (2024)<br>10.1038/s43018-024-00754-9 | PDX; PXF1752 mesothelioma PDX (Charles River collection; NF2 altered) | **YTP-75** 240 mg/kg oral, QD | 10 | – | I |
| ytp75_pxf2197_po | Chapeau et al. (2024)<br>10.1038/s43018-024-00754-9 | PDX; PXF2197 mesothelioma PDX (Charles River collection; NF2 altered) | **YTP-75** 240 mg/kg oral, QD | 8 | – | I |
| ytp75_pxf2328_po | Chapeau et al. (2024)<br>10.1038/s43018-024-00754-9 | PDX; PXF2328 mesothelioma PDX (Charles River collection) | **YTP-75** 240 mg/kg oral, QD | 12 | – | I |
| ytp75_pxf537_po | Chapeau et al. (2024)<br>10.1038/s43018-024-00754-9 | PDX; PXF537 mesothelioma PDX (Charles River collection) | **YTP-75** 240 mg/kg oral, QD | 10 | – | I |
| ytp75_pxf541_po | Chapeau et al. (2024)<br>10.1038/s43018-024-00754-9 | PDX; PXF541 mesothelioma PDX (Charles River collection) | **YTP-75** 240 mg/kg oral, QD | 10 | – | I |
| ytp75_pxf680_po | Chapeau et al. (2024)<br>10.1038/s43018-024-00754-9 | PDX; PXF680 mesothelioma PDX (Charles River collection; NF2 altered) | **YTP-75** 240 mg/kg oral, QD | 10 | – | I |
| ytp75_trastuzumab_n87_po | Chapeau et al. (2024)<br>10.1038/s43018-024-00754-9 | Human cell line; NCI-N87 HER2-amplified gastric carcinoma | **trastuzumab** 20 mg/kg ip, twice per week (2QW)<br>**YTP-75** 240 mg/kg oral, QD | 22 | – | I |
| zen3694_decitabine_ltl331r_po | Storck et al. (2026)<br>10.1172/jci.insight.207543 | PDX; LTL331R neuroendocrine prostate cancer PDX | **ZEN-3694** 50 mg/kg oral, QD<br>**decitabine** 0.8 mg/kg, QD for 5 days, then 9 days off | 36 | – | I |
| zen3694_decitabine_tko_po | Storck et al. (2026)<br>10.1172/jci.insight.207543 | GEMM-derived transplant; TKO murine prostate cancer (Pten, Rb1 and Trp53 deleted), cell line from a genetically engineered mouse model | **ZEN-3694** 50 mg/kg oral, QD<br>**decitabine** 0.4 mg/kg, QD for 5 days, then 9 days off | 32 | – | I |

### C Files, curation statements and flags

This section lists the files of the data package and defines the two ways in which it records what a source does not state or leaves open. A curation statement says in plain language what was assumed or changed, and a flag marks the arms, animals or measurements that a qualification applies to. A flag never changes a value; the few changes made when values were read, such as unit conversions, are the statements of category `transform`.

**Table C1.** Files of the data package.

| File | Content |
|---|---|
| data/studies.csv | One row per study: source, licence, tumour model, host, compounds, design, study set and use in the tasks |
| data/arms.csv | One row per arm: compound, dose, route, schedule, dosing days, number of animals and source cells |
| data/tumour_volumes.csv | One row per measurement: study, arm, animal, day and volume; for group means also spread and group size |
| data/pk.csv | One row per concentration sample: dose group, time after dose, concentration, matrix and analyte |
| data/flags.csv | One row per flag on a study, arm, animal or measurement, with its reason, source and bearing on scoring |
| assumptions.csv | One row per curation statement, in plain language |
| CORRECTIONS.csv | One row per correction or added qualification: record before and after, source location and reason |
| splits/splits.csv | The split list of the three tasks |
| ATTRIBUTION.md | Full citation, licence statement and source address of every study |
| Other files | Data dictionary (README.md), datasheet, licence, citation file, example loader and checksums |

**Table C2.** Flag codes (file `data/flags.csv`, 1,481 rows), with the number of rows and of studies. The columns `value` and `note` carry the details of a flag, and `affects_scoring` says whether it bears on the scored measurements or on the dosing that a model should use. The two flags on tumour-size limits were set in the 283 studies of sources (ii) to (iv) only.

| Flag | Meaning | Rows | Studies |
|---|---|---|---|
| dosing_calendar_assumed | The arm’s dosing days, number of doses or last dose day are assumed or nominal; note says which parts the source documents | 199 | 105 |
| route_schedule_borrowed | The arm’s route and schedule are taken from another experiment of the same article | 15 | 6 |
| bid_interval_assumed | The hours between the doses of one day are assumed (value) | 1 | 1 |
| dose_conflict | The sources give different doses (value); note says which one arms.dose holds | 4 | 4 |
| treatment_stop_conflict | The sources give different end dates of treatment (value) | 5 | 3 |
| individual_dosing_exception | One animal’s dosing differs from its arm’s calendar | 4 | 3 |
| dosing_ended_at_endpoint | The animal reached the humane endpoint on day value, before its arm’s planned dosing ended; planned doses after that day were not given | 29 | 6 |
| pretreatment_history | The animals were treated before day 0 | 9 | 7 |
| control_regimen | What the control arm received, as the source states it (arms.csv leaves control dosing empty) | 18 | 18 |
| control_formulation_uncertain | Whether the control arm received the formulation of the treated arm(s) is uncertain | 4 | 4 |
| death_unassigned | A death the source records but does not assign to a series | 1 | 1 |
| survivor_identity_unresolved | An animal died but the source does not say which series it was, so which measurements come from live animals is unresolved | 3 | 3 |
| longitudinal_identity_unverified | Series are positions within a visit: the same animal on different days is not verified to be the same mouse | 14 | 7 |
| missingness_unattributed | Measurements stop without a recorded reason | 11 | 8 |
| baseline_not_measurable | The starting volumes of the arm are 0 (treatment began before a tumour could be measured) or conflict with the article’s account of measurable tumours; ratios to the starting volume are undefined | 32 | 12 |
| shared_baseline | Several arms carry identical day-0 values (value); they are not independent | 6 | 2 |
| not_in_published_mean | The source’s own group mean leaves these measurements out | 5 | 1 |
| published_mean_unavailable | The source gives no group mean on these days | 1 | 1 |
| blank_caliper_value_omitted | Source cells computed from blank caliper measurements (reading 0) are left out | 2 | 1 |
| n_mice | Series are tumours: the number of mice (value) | 29 | 14 |
| paired_tumours | Two series come from one mouse (left and right tumour); keep them together when splitting or resampling | 3 | 3 |
| mouse_pairing_unknown | Series are tumours, and the number of mice and the pairing of tumours to mice are not reported | 23 | 23 |
| identical_series | The series has the same volumes on the same days as another series of the article (value); the source does not say whether it is the same animal | 16 | 12 |
| n_animals_conflict | The sources give different group sizes (value) | 6 | 6 |
| day_origin_assumed | The alignment of day 0 with the first dose is assumed; value gives the native study day | 76 | 75 |
| terminal_sampling | How the terminal measurement relates to the last dose | 1 | 1 |
| host_conflict | The sources describe the host mice differently | 3 | 3 |
| implant_material_conflict | The sources describe the implanted material differently | 1 | 1 |
| pk_matrix_unverified | The sample matrix of the PK values is not stated in the source | 1 | 1 |
| pk_time_rounded | The deposited PK time is a rounded protocol time (value) | 1 | 1 |
| above_stated_size_limit | The volume is above the tumour-size limit the article states (value, mm<sup>3</sup>); the reading is kept as deposited | 695 | 83 |
| measured_after_size_limit | The same series was already above the stated size limit (value, mm<sup>3</sup>) at an earlier visit; the reading is kept as deposited | 83 | 15 |
| survival_volume_conflict | More series have a volume on these days than the source’s event table leaves under observation; which series is not identifiable | 22 | 7 |
| carried_forward_value_omitted | A probable carried-forward endpoint value (value, as deposited) is left out; that it repeats an earlier measurement is inferred | 47 | 5 |
| terminal_repeat | The series ends in identical non-zero readings (value), which may be carried forward; they are kept as deposited | 10 | 5 |
| value_inferred | The value in the field is inferred, not stated for this experiment (value) | 17 | 11 |
| regimen_detail_conflict | The sources describe the schedule or treatment duration differently (value); note says what the record follows | 4 | 4 |
| source_figure_conflict | The deposited table and the published figure disagree; the table is used | 56 | 10 |
| early_stop_toxicity | Animals of the arm stopped early because of toxicity, not because the tumour was controlled | 2 | 2 |
| shared_control_counted_once | The source plots the same control or comparator animals in several panels; they are in the tables once | 3 | 2 |
| pk_subject_identity_unknown | PK columns are positions within a time point; the source does not identify the same mouse across times or across tables | 8 | 6 |
| pk_time_unresolved | The sampling time is a range or the sources give different times (value) | 9 | 3 |
| pk_detection_limit_unknown | The source marks the sample as not detectable and gives no detection limit | 1 | 1 |
| phase_transition_possible | Some series may continue in a later treatment phase of the same experiment, which is not included | 1 | 1 |

**Table C3.** Categories of the 3,826 curation statements (file `assumptions.csv`), with the number of statements and of studies.

| Category | What the statements concern | Statements | Studies |
|---|---|---|---|
| design | Arms, randomisation, controls and group sizes | 794 | 286 |
| dosing | Dosing days, number of doses and end of dosing | 500 | 303 |
| dose | The dose or its unit | 84 | 83 |
| route | The route of administration | 15 | 15 |
| timing | Alignment of days with the first dose | 331 | 306 |
| identity | What a series is, and whether it can be followed over time | 514 | 285 |
| units | Units of volume, dose or concentration | 32 | 32 |
| data_quality | Unusual or inconsistent deposited values | 510 | 270 |
| pk | Drug concentrations: samples, times, matrix and subjects | 239 | 208 |
| source | Which file, sheet or figure a value comes from, and conflicts between sources | 206 | 150 |
| licence | How the licence of the data was established | 8 | 8 |
| transform | A change made to deposited values, such as a unit conversion | 234 | 210 |
| exclusion | A source arm or block that is not in the tables | 327 | 189 |
| not_stated | A field left empty because the source does not state it | 32 | 23 |
| All statements |  | 3,826 | 326 |

#### The second pass of the check

All findings were re-examined except 53 of the 73 findings on source (i) that concern documentation only, of which 20 were drawn at random.

#### A check by people

Sixty of the 326 studies were drawn by lot without replacement, in a fixed order and with a fixed seed (20261207), and for each of them one treated arm and three of its volumes. A.B.L. and Y.M. checked 30 records each, source first: they opened the article and its data file, wrote down the three volumes, the dosing and the day of the first dose, and opened our records, which stand on a separate page, only after all fields were filled. A record counts as wrong if one of the three entries is wrong; this rule was set on 7 December 2026, before any answer. None of the 60 records was wrong (Table C4). Y.M. also judged 15 cases in which a source is unclear or contradicts itself, with our reading in view. He agreed with our reading in 13. One study left the forecasting task because its controls were not measured after day 20. The last case concerned a study that is not in the benchmark: marks in its data file, which he read as significance levels, stand beside single mice from day 0 on, and the study stays out.

**Table C4.** Result of the check of 60 records drawn by lot. No record was wrong. One-sided 95% upper limit of the share of wrong records when none of *n* checked records is wrong, 1 − 0.05^1/*n*^. With *n* the number of records it assumes that errors in different records are independent. Records of one article share their sources and their curation, so an error can affect several of them; with *n* the number of different articles the limit is the share of articles with an error and is the more careful one. In parentheses, the upper end of the two-sided 95% interval.

| Records checked | Wrong | Different articles | Limit, records | Limit, articles |
|---|---|---|---|---|
| 60 | 0 | 40 | 5% (6%) | 7% (9%) |

### D Complete scores by task and study set

This section gives the scores of the simple references for all studies and for the two study sets. Intervals in parentheses or second lines are 95% bootstrap intervals over studies. Fold error and inhibition error (percentage points) are medians over studies; all other values are means over studies, unless stated otherwise. Values are rounded once, half up, from unrounded scores.

**Table D1.** Number of studies behind every measure. Studies with a score for interpolation. Volume, fold error and share within twofold; intervals, coverage, width and interval score. In the later course, studies with group means only have no score for intervals, and inhibition needs a control that grows enough and a value from every method.

| Set | Splits | Articles | Studies | Volume | Inhibition | Intervals |
|---|---|---|---|---|---|---|
| **Untested dose (leave-one-dose-out)** |  |  |  |  |  |  |
| Development set | 121 | 21 | 41 | 41 | 41 | 41 |
| Independent set | 53 | 8 | 20 | 20 | 20 | 20 |
| All studies | 174 | 29 | 61 | 61 | 61 | 61 |
| **Untested schedule (leave-one-schedule-out)** |  |  |  |  |  |  |
| Development set | 31 | 8 | 11 | 11 | 11 | 11 |
| Independent set | 26 | 7 | 13 | 13 | 13 | 13 |
| All studies | 57 | 15 | 24 | 24 | 24 | 24 |
| **Later course (early-to-late forecasting)** |  |  |  |  |  |  |
| Development set | 145 | 44 | 145 | 145 | 142 | 136 |
| Independent set | 178 | 31 | 178 | 178 | 168 | 172 |
| All studies | 323 | 75 | 323 | 323 | 310 | 308 |

**Table D2.** Two rules for the cutoff of the forecasting task, on the same studies. The rule used in this article takes the last visit at or before the midpoint of the control’s follow-up; the other takes the last visit at or before half of the planned dosing period (day 7 for single doses). The second rule gives no split in 5 of the 323 studies: in 2 the first visit comes after its cutoff, and in 3 the planned dosing is so long that no visit follows it. Both rules are therefore compared on the other 318 studies; the cutoff differs in 141 of them. C90, coverage of the 90% interval.

|  | Midpoint of follow-up |  |  | Half of the planned dosing |  |  |
| Method | Fold error | Inhibition error | C90 | Fold error | Inhibition error | C90 |
|---|---|---|---|---|---|---|
| Interpolation, plain mean | 1.59 (1.49 to 1.72) | 16.5 (14.4 to 17.7) | 0.61 | 1.54 (1.46 to 1.60) | 15.9 (13.6 to 17.8) | 0.62 |
| Interpolation, log-normal mean | 1.59 (1.49 to 1.72) | 16.3 (14.7 to 18.7) | 0.61 | 1.54 (1.46 to 1.60) | 15.5 (13.9 to 18.4) | 0.62 |
| Simple rules | 1.59 (1.49 to 1.72) | 13.1 (11.2 to 15.2) | 0.61 | 1.54 (1.46 to 1.60) | 12.6 (11.0 to 14.8) | 0.62 |
| Mixed-effects growth | 1.66 (1.57 to 1.81) | 16.1 (14.0 to 18.4) | 0.75 | 1.65 (1.54 to 1.77) | 15.7 (14.4 to 17.6) | 0.76 |
| Growth only | 2.01 (1.86 to 2.12) | 57.9 (54.0 to 65.0) | 0.55 | 1.99 (1.87 to 2.09) | 57.1 (53.8 to 62.3) | 0.58 |
| Last observation carried forward | 2.80 (2.56 to 2.97) | 15.0 (13.9 to 17.4) | 0.43 | 2.58 (2.42 to 2.91) | 14.5 (12.1 to 16.5) | 0.46 |

**Table D3.**
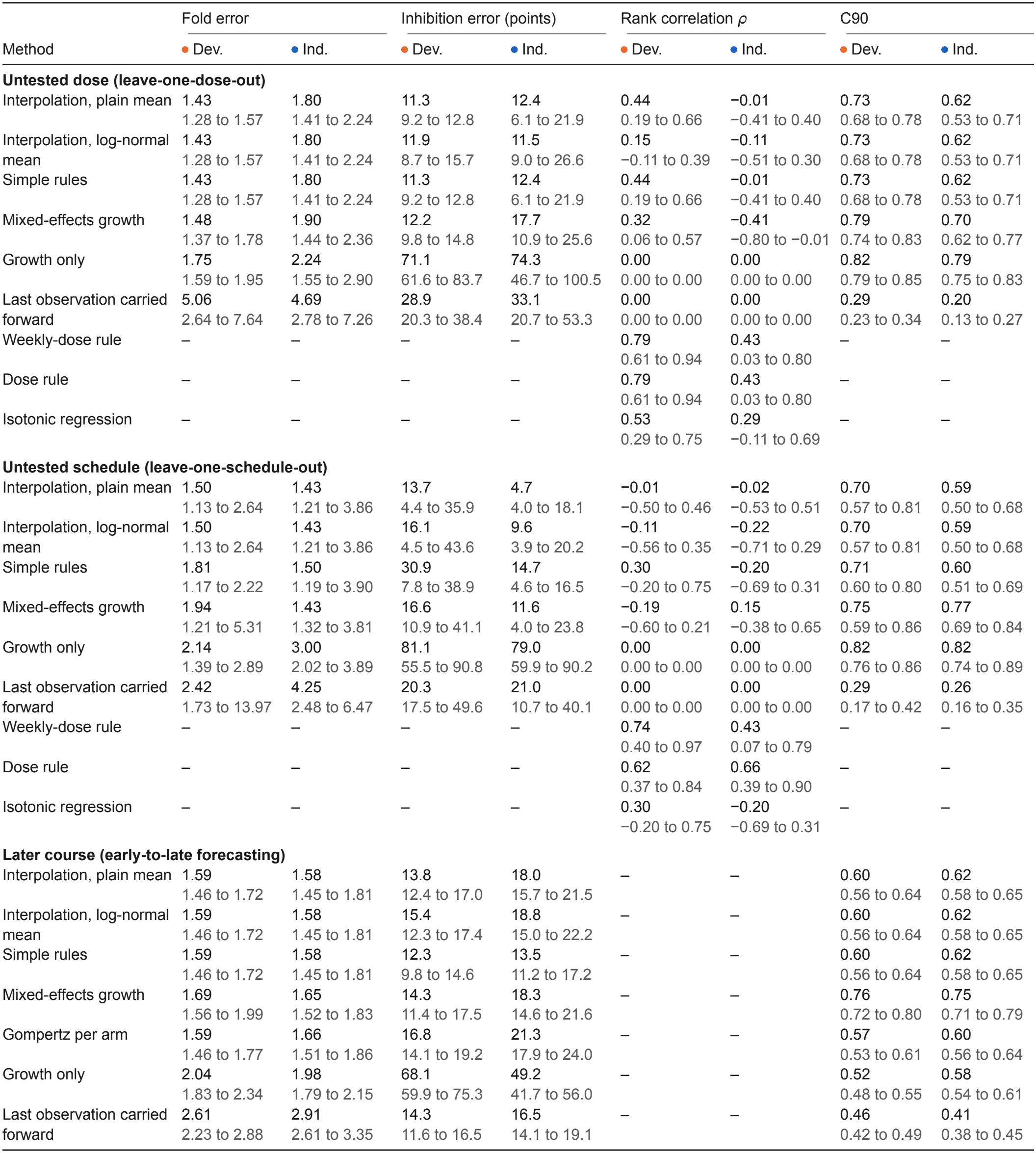
Accuracy and ranking in the two study sets. The values of Table 2, Fig. 3, Fig. 4a,b and Fig. 5, with their intervals (second lines). Dev., development set; ind., independent set. C90, share of observations inside the 90% prediction interval.

|  | Fold error |  | Inhibition error (points) |  | Rank correlation *ρ* |  | C90 |  |
| Method | • Dev. | • Ind. | • Dev. | • Ind. | • Dev. | • Ind. | • Dev. | • Ind. |
|---|---|---|---|---|---|---|---|---|
| **Untested dose (leave-one-dose-out)** |  |  |  |  |  |  |  |  |
| Interpolation, plain mean | 1.43<br>1.28 to 1.57 | 1.80<br>1.41 to 2.24 | 11.3<br>9.2 to 12.8 | 12.4<br>6.1 to 21.9 | 0.44<br>0.19 to 0.66 | −0.01<br>−0.41 to 0.40 | 0.73<br>0.68 to 0.78 | 0.62<br>0.53 to 0.71 |
| Interpolation, log-normal mean | 1.43<br>1.28 to 1.57 | 1.80<br>1.41 to 2.24 | 11.9<br>8.7 to 15.7 | 11.5<br>9.0 to 26.6 | 0.15<br>−0.11 to 0.39 | −0.11<br>−0.51 to 0.30 | 0.73<br>0.68 to 0.78 | 0.62<br>0.53 to 0.71 |
| Simple rules | 1.43<br>1.28 to 1.57 | 1.80<br>1.41 to 2.24 | 11.3<br>9.2 to 12.8 | 12.4<br>6.1 to 21.9 | 0.44<br>0.19 to 0.66 | −0.01<br>−0.41 to 0.40 | 0.73<br>0.68 to 0.78 | 0.62<br>0.53 to 0.71 |
| Mixed-effects growth | 1.48<br>1.37 to 1.78 | 1.90<br>1.44 to 2.36 | 12.2<br>9.8 to 14.8 | 17.7<br>10.9 to 25.6 | 0.32<br>0.06 to 0.57 | −0.41<br>−0.80 to −0.01 | 0.79<br>0.74 to 0.83 | 0.70<br>0.62 to 0.77 |
| Growth only | 1.75<br>1.59 to 1.95 | 2.24<br>1.55 to 2.90 | 71.1<br>61.6 to 83.7 | 74.3<br>46.7 to 100.5 | 0.00<br>0.00 to 0.00 | 0.00<br>0.00 to 0.00 | 0.82<br>0.79 to 0.85 | 0.79<br>0.75 to 0.83 |
| Last observation carried forward | 5.06<br>2.64 to 7.64 | 4.69<br>2.78 to 7.26 | 28.9<br>20.3 to 38.4 | 33.1<br>20.7 to 53.3 | 0.00<br>0.00 to 0.00 | 0.00<br>0.00 to 0.00 | 0.29<br>0.23 to 0.34 | 0.20<br>0.13 to 0.27 |
| Weekly-dose rule | – | – | – | – | 0.79<br>0.61 to 0.94 | 0.43<br>0.03 to 0.80 | – | – |
| Dose rule | – | – | – | – | 0.79<br>0.61 to 0.94 | 0.43<br>0.03 to 0.80 | – | – |
| Isotonic regression | – | – | – | – | 0.53<br>0.29 to 0.75 | 0.29<br>−0.11 to 0.69 | – | – |
| **Untested schedule (leave-one-schedule-out)** |  |  |  |  |  |  |  |  |
| Interpolation, plain mean | 1.50<br>1.13 to 2.64 | 1.43<br>1.21 to 3.86 | 13.7<br>4.4 to 35.9 | 4.7<br>4.0 to 18.1 | −0.01<br>−0.50 to 0.46 | −0.02<br>−0.53 to 0.51 | 0.70<br>0.57 to 0.81 | 0.59<br>0.50 to 0.68 |
| Interpolation, log-normal mean | 1.50<br>1.13 to 2.64 | 1.43<br>1.21 to 3.86 | 16.1<br>4.5 to 43.6 | 9.6<br>3.9 to 20.2 | −0.11<br>−0.56 to 0.35 | −0.22<br>−0.71 to 0.29 | 0.70<br>0.57 to 0.81 | 0.59<br>0.50 to 0.68 |
| Simple rules | 1.81<br>1.17 to 2.22 | 1.50<br>1.19 to 3.90 | 30.9<br>7.8 to 38.9 | 14.7<br>4.6 to 16.5 | 0.30<br>−0.20 to 0.75 | −0.20<br>−0.69 to 0.31 | 0.71<br>0.60 to 0.80 | 0.60<br>0.51 to 0.69 |
| Mixed-effects growth | 1.94<br>1.21 to 5.31 | 1.43<br>1.32 to 3.81 | 16.6<br>10.9 to 41.1 | 11.6<br>4.0 to 23.8 | −0.19<br>−0.60 to 0.21 | 0.15<br>−0.38 to 0.65 | 0.75<br>0.59 to 0.86 | 0.77<br>0.69 to 0.84 |
| Growth only | 2.14<br>1.39 to 2.89 | 3.00<br>2.02 to 3.89 | 81.1<br>55.5 to 90.8 | 79.0<br>59.9 to 90.2 | 0.00<br>0.00 to 0.00 | 0.00<br>0.00 to 0.00 | 0.82<br>0.76 to 0.86 | 0.82<br>0.74 to 0.89 |
| Last observation carried forward | 2.42<br>1.73 to 13.97 | 4.25<br>2.48 to 6.47 | 20.3<br>17.5 to 49.6 | 21.0<br>10.7 to 40.1 | 0.00<br>0.00 to 0.00 | 0.00<br>0.00 to 0.00 | 0.29<br>0.17 to 0.42 | 0.26<br>0.16 to 0.35 |
| Weekly-dose rule | – | – | – | – | 0.74<br>0.40 to 0.97 | 0.43<br>0.07 to 0.79 | – | – |
| Dose rule | – | – | – | – | 0.62<br>0.37 to 0.84 | 0.66<br>0.39 to 0.90 | – | – |
| Isotonic regression | – | – | – | – | 0.30<br>−0.20 to 0.75 | −0.20<br>−0.69 to 0.31 | – | – |
| **Later course (early-to-late forecasting)** |  |  |  |  |  |  |  |  |
| Interpolation, plain mean | 1.59<br>1.46 to 1.72 | 1.58<br>1.45 to 1.81 | 13.8<br>12.4 to 17.0 | 18.0<br>15.7 to 21.5 | – | – | 0.60<br>0.56 to 0.64 | 0.62<br>0.58 to 0.65 |
| Interpolation, log-normal mean | 1.59<br>1.46 to 1.72 | 1.58<br>1.45 to 1.81 | 15.4<br>12.3 to 17.4 | 18.8<br>15.0 to 22.2 | – | – | 0.60<br>0.56 to 0.64 | 0.62<br>0.58 to 0.65 |
| Simple rules | 1.59<br>1.46 to 1.72 | 1.58<br>1.45 to 1.81 | 12.3<br>9.8 to 14.6 | 13.5<br>11.2 to 17.2 | – | – | 0.60<br>0.56 to 0.64 | 0.62<br>0.58 to 0.65 |
| Mixed-effects growth | 1.69<br>1.56 to 1.99 | 1.65<br>1.52 to 1.83 | 14.3<br>11.4 to 17.5 | 18.3<br>14.6 to 21.6 | – | – | 0.76<br>0.72 to 0.80 | 0.75<br>0.71 to 0.79 |
| Gompertz per arm | 1.59<br>1.46 to 1.77 | 1.66<br>1.51 to 1.86 | 16.8<br>14.1 to 19.2 | 21.3<br>17.9 to 24.0 | – | – | 0.57<br>0.53 to 0.61 | 0.60<br>0.56 to 0.64 |
| Growth only | 2.04<br>1.83 to 2.34 | 1.98<br>1.79 to 2.15 | 68.1<br>59.9 to 75.3 | 49.2<br>41.7 to 56.0 | – | – | 0.52<br>0.48 to 0.55 | 0.58<br>0.54 to 0.61 |
| Last observation carried forward | 2.61<br>2.23 to 2.88 | 2.91<br>2.61 to 3.35 | 14.3<br>11.6 to 16.5 | 16.5<br>14.1 to 19.1 | – | – | 0.46<br>0.42 to 0.49 | 0.41<br>0.38 to 0.45 |

**Figure D1.**
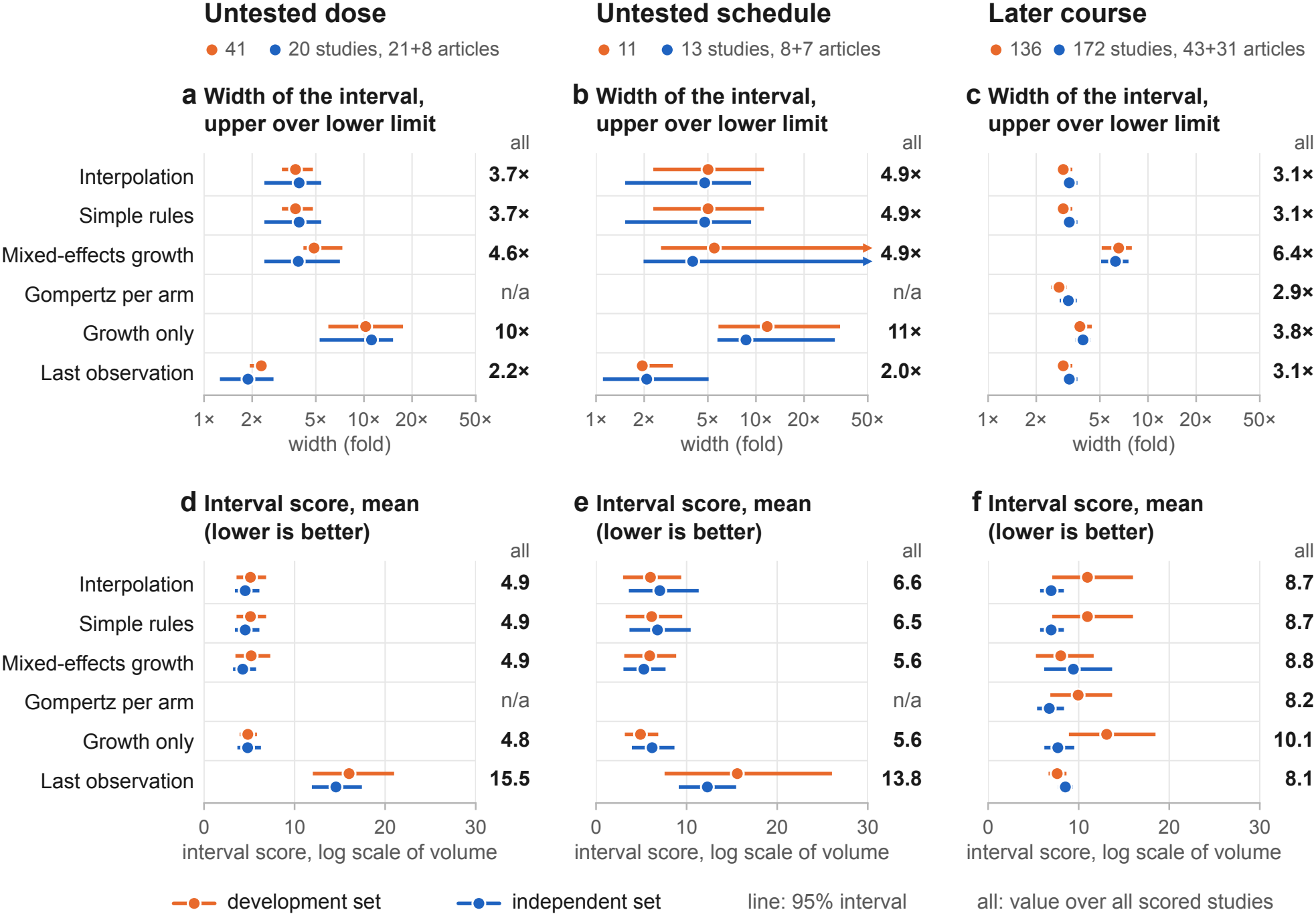
Width and score of the 90% prediction intervals in the two study sets. **a**–**c**, Median width, as the ratio of the upper to the lower limit (logarithmic axis; medians over studies). **d**–**f**, Interval score, which charges for width and for misses (means over studies; lower is better). Lines are 95% bootstrap intervals over studies; an arrowhead marks an interval that runs beyond the axis. Numbers on the right are the values over all scored studies.

**Table D4.** Fold error under two ways of counting a tumour that has nearly vanished. Smallest volume: observed and predicted medians below the study’s smallest positive volume count as that volume (the rule of all other tables). 5% of start: medians below 5% of the arm’s own median starting volume count as that 5%. Dev., development set; ind., independent set.

|  | ● Dev. |  | ● Ind. |  |
| Method | Smallest volume | 5% of start | Smallest volume | 5% of start |
|---|---|---|---|---|
| **Untested dose (leave-one-dose-out)** |  |  |  |  |
| Interpolation, plain mean | 1.43 (1.28 to 1.57) | 1.45 (1.29 to 1.58) | 1.80 (1.41 to 2.24) | 1.80 (1.50 to 2.24) |
| Interpolation, log-normal mean | 1.43 (1.28 to 1.57) | 1.45 (1.29 to 1.58) | 1.80 (1.41 to 2.24) | 1.80 (1.50 to 2.24) |
| Simple rules | 1.43 (1.28 to 1.57) | 1.45 (1.29 to 1.58) | 1.80 (1.41 to 2.24) | 1.80 (1.50 to 2.24) |
| Mixed-effects growth | 1.48 (1.37 to 1.78) | 1.48 (1.37 to 1.66) | 1.90 (1.44 to 2.36) | 1.90 (1.45 to 2.36) |
| Growth only | 1.75 (1.59 to 1.95) | 1.73 (1.50 to 1.93) | 2.24 (1.55 to 2.90) | 2.24 (1.55 to 3.01) |
| Last observation carried forward | 5.06 (2.64 to 7.64) | 5.06 (2.64 to 7.64) | 4.69 (2.78 to 7.26) | 4.93 (3.48 to 7.26) |
| **Untested schedule (leave-one-schedule-out)** |  |  |  |  |
| Interpolation, plain mean | 1.50 (1.13 to 2.64) | 1.50 (1.13 to 2.44) | 1.43 (1.21 to 3.86) | 1.67 (1.21 to 3.86) |
| Interpolation, log-normal mean | 1.50 (1.13 to 2.64) | 1.50 (1.13 to 2.44) | 1.43 (1.21 to 3.86) | 1.67 (1.21 to 3.86) |
| Simple rules | 1.81 (1.17 to 2.22) | 1.61 (1.17 to 2.13) | 1.50 (1.19 to 3.90) | 1.60 (1.19 to 3.90) |
| Mixed-effects growth | 1.94 (1.21 to 5.31) | 1.94 (1.21 to 5.72) | 1.43 (1.32 to 3.81) | 1.70 (1.32 to 3.81) |
| Growth only | 2.14 (1.39 to 2.89) | 1.86 (1.39 to 2.41) | 3.00 (2.02 to 3.89) | 3.00 (2.02 to 3.89) |
| Last observation carried forward | 2.42 (1.73 to 13.97) | 2.42 (1.73 to 13.97) | 4.25 (2.48 to 6.47) | 4.30 (2.48 to 6.47) |
| **Later course (early-to-late forecasting)** |  |  |  |  |
| Interpolation, plain mean | 1.59 (1.46 to 1.72) | 1.59 (1.51 to 1.75) | 1.58 (1.45 to 1.81) | 1.60 (1.45 to 1.81) |
| Interpolation, log-normal mean | 1.59 (1.46 to 1.72) | 1.59 (1.51 to 1.75) | 1.58 (1.45 to 1.81) | 1.60 (1.45 to 1.81) |
| Simple rules | 1.59 (1.46 to 1.72) | 1.59 (1.51 to 1.75) | 1.58 (1.45 to 1.81) | 1.60 (1.45 to 1.81) |
| Mixed-effects growth | 1.69 (1.56 to 1.99) | 1.75 (1.58 to 2.00) | 1.65 (1.52 to 1.83) | 1.71 (1.55 to 1.89) |
| Gompertz per arm | 1.59 (1.46 to 1.77) | 1.59 (1.46 to 1.77) | 1.66 (1.51 to 1.86) | 1.66 (1.52 to 1.88) |
| Growth only | 2.04 (1.83 to 2.34) | 2.05 (1.88 to 2.34) | 1.98 (1.79 to 2.15) | 2.01 (1.79 to 2.15) |
| Last observation carried forward | 2.61 (2.23 to 2.88) | 2.56 (2.40 to 2.87) | 2.91 (2.61 to 3.35) | 2.93 (2.65 to 3.37) |

**Table D5.** The independent set with and without one article. In one article with 26 studies, series of different experiments share long runs of equal readings, and the source does not say whether they are the same animals (Methods). The table gives the scores of the independent set with this article (with, 180 studies) and without it (without, 154 studies).

|  | Fold error |  | Inhibition error (points) |  | Rank correlation *ρ* |  | C90 |  |
| Method | with | without | with | without | with | without | with | without |
|---|---|---|---|---|---|---|---|---|
| **Untested dose (leave-one-dose-out)** 20 and 20 studies, 8 and 8 articles |  |  |  |  |  |  |  |  |
| Interpolation, plain mean | 1.80 | 1.80 | 12.4 | 12.4 | −0.01 | −0.01 | 0.62 | 0.62 |
| Interpolation, log-normal mean | 1.80 | 1.80 | 11.5 | 11.5 | −0.11 | −0.11 | 0.62 | 0.62 |
| Simple rules | 1.80 | 1.80 | 12.4 | 12.4 | −0.01 | −0.01 | 0.62 | 0.62 |
| Mixed-effects growth | 1.90 | 1.90 | 17.7 | 17.7 | −0.41 | −0.41 | 0.70 | 0.70 |
| Growth only | 2.24 | 2.24 | 74.3 | 74.3 | 0.00 | 0.00 | 0.79 | 0.79 |
| Last observation carried forward | 4.69 | 4.69 | 33.1 | 33.1 | 0.00 | 0.00 | 0.20 | 0.20 |
| Weekly-dose rule | – | – | – | – | 0.43 | 0.43 | – | – |
| Dose rule | – | – | – | – | 0.43 | 0.43 | – | – |
| Isotonic regression | – | – | – | – | 0.29 | 0.29 | – | – |
| **Untested schedule (leave-one-schedule-out)** 13 and 13 studies, 7 and 7 articles |  |  |  |  |  |  |  |  |
| Interpolation, plain mean | 1.43 | 1.43 | 4.7 | 4.7 | −0.02 | −0.02 | 0.59 | 0.59 |
| Interpolation, log-normal mean | 1.43 | 1.43 | 9.6 | 9.6 | −0.22 | −0.22 | 0.59 | 0.59 |
| Simple rules | 1.50 | 1.50 | 14.7 | 14.7 | −0.20 | −0.20 | 0.60 | 0.60 |
| Mixed-effects growth | 1.43 | 1.43 | 11.6 | 11.6 | 0.15 | 0.15 | 0.77 | 0.77 |
| Growth only | 3.00 | 3.00 | 79.0 | 79.0 | 0.00 | 0.00 | 0.82 | 0.82 |
| Last observation carried forward | 4.25 | 4.25 | 21.0 | 21.0 | 0.00 | 0.00 | 0.26 | 0.26 |
| Weekly-dose rule | – | – | – | – | 0.43 | 0.43 | – | – |
| Dose rule | – | – | – | – | 0.66 | 0.66 | – | – |
| Isotonic regression | – | – | – | – | −0.20 | −0.20 | – | – |
| **Later course (early-to-late forecasting)** 178 and 152 studies, 31 and 30 articles |  |  |  |  |  |  |  |  |
| Interpolation, plain mean | 1.58 | 1.72 | 18.0 | 19.3 | – | – | 0.62 | 0.61 |
| Interpolation, log-normal mean | 1.58 | 1.72 | 18.8 | 19.1 | – | – | 0.62 | 0.61 |
| Simple rules | 1.58 | 1.72 | 13.5 | 15.6 | – | – | 0.62 | 0.61 |
| Mixed-effects growth | 1.65 | 1.71 | 18.3 | 18.8 | – | – | 0.75 | 0.74 |
| Gompertz per arm | 1.66 | 1.73 | 21.3 | 21.2 | – | – | 0.60 | 0.59 |
| Growth only | 1.98 | 2.03 | 49.2 | 49.9 | – | – | 0.58 | 0.59 |
| Last observation carried forward | 2.91 | 2.63 | 16.5 | 18.4 | – | – | 0.41 | 0.47 |

**Table D6.** Dose task: accuracy by position of the held-out dose. Lowest and highest mean the lowest and highest dose of the compound at its schedule. At the lowest dose, interpolation lies between the control, placed one decade below the lowest dose on the dose axis, and the next dose in 61 of 69 splits. At the highest dose, the nearest lower arm is carried on unchanged in 63 of 68; in the other splits an arm of another schedule gives a second neighbour. Fold error and inhibition error with 95% intervals over studies; W2, share of arms within twofold.

|  | All studies |  |  | Independent studies |  |  |
| Method | Fold error | W2 | Inhibition error | Fold error | W2 | Inhibition error |
|---|---|---|---|---|---|---|
| **Between two tested doses** all: 37 splits in 25 studies from 16 articles; independent: 6 splits in 5 studies from 5 articles |  |  |  |  |  |  |
| Interpolation, plain mean | 1.26 (1.13 to 1.83) | 0.71 | 8.5 (4.2 to 13.6) | 1.46 (1.20 to 2.54) | 0.60 | 4.1 (0.9 to 38.8) |
| Interpolation, log-normal mean | 1.26 (1.13 to 1.83) | 0.71 | 8.9 (3.9 to 11.0) | 1.46 (1.20 to 2.54) | 0.60 | 9.6 (3.6 to 33.1) |
| Simple rules | 1.26 (1.13 to 1.83) | 0.71 | 8.5 (4.2 to 13.6) | 1.46 (1.20 to 2.54) | 0.60 | 4.1 (0.9 to 38.8) |
| Mixed-effects growth | 1.26 (1.17 to 1.61) | 0.83 | 9.9 (6.7 to 12.3) | 1.52 (1.17 to 11.23) | 0.80 | 11.8 (3.8 to 15.8) |
| Growth only | 1.59 (1.35 to 3.18) | 0.69 | 73.5 (56.6 to 83.7) | 1.42 (1.18 to 5.28) | 0.80 | 73.5 (24.0 to 126.3) |
| Last observation carried forward | 4.21 (3.03 to 7.04) | 0.23 | 28.9 (19.2 to 43.4) | 5.72 (4.05 to 12.88) | 0.00 | 26.5 (18.5 to 76.0) |
| **Lowest dose of its compound and schedule** all: 69 splits in 61 studies from 29 articles; independent: 24 splits in 20 studies from 8 articles |  |  |  |  |  |  |
| Interpolation, plain mean | 1.51 (1.35 to 1.65) | 0.74 | 12.8 (9.5 to 18.1) | 1.78 (1.46 to 2.14) | 0.63 | 10.4 (5.1 to 17.9) |
| Interpolation, log-normal mean | 1.51 (1.35 to 1.65) | 0.74 | 12.8 (6.4 to 19.0) | 1.78 (1.46 to 2.14) | 0.63 | 16.6 (4.8 to 29.4) |
| Simple rules | 1.51 (1.35 to 1.65) | 0.74 | 12.8 (9.5 to 18.1) | 1.78 (1.46 to 2.14) | 0.63 | 10.4 (5.1 to 17.9) |
| Mixed-effects growth | 1.48 (1.32 to 1.71) | 0.73 | 12.8 (10.9 to 17.8) | 1.70 (1.46 to 2.20) | 0.60 | 20.1 (7.8 to 30.4) |
| Growth only | 1.54 (1.40 to 1.80) | 0.66 | 51.9 (41.9 to 63.7) | 1.49 (1.37 to 2.17) | 0.65 | 57.2 (44.4 to 79.5) |
| Last observation carried forward | 5.08 (3.94 to 7.71) | 0.19 | 48.1 (36.3 to 58.1) | 4.21 (2.32 to 8.05) | 0.28 | 42.8 (20.5 to 55.6) |
| **Highest dose of its compound and schedule** all: 68 splits in 60 studies from 29 articles; independent: 23 splits in 19 studies from 8 articles |  |  |  |  |  |  |
| Interpolation, plain mean | 1.56 (1.36 to 1.91) | 0.66 | 12.1 (8.9 to 17.5) | 1.61 (1.29 to 2.98) | 0.59 | 13.9 (8.1 to 23.4) |
| Interpolation, log-normal mean | 1.56 (1.36 to 1.91) | 0.66 | 14.0 (9.2 to 21.1) | 1.61 (1.29 to 2.98) | 0.59 | 14.9 (8.1 to 28.0) |
| Simple rules | 1.56 (1.36 to 1.91) | 0.66 | 12.1 (8.9 to 17.5) | 1.61 (1.29 to 2.98) | 0.59 | 13.9 (8.1 to 23.4) |
| Mixed-effects growth | 1.73 (1.50 to 2.08) | 0.59 | 15.2 (10.3 to 17.8) | 1.73 (1.18 to 2.47) | 0.65 | 20.0 (11.6 to 25.5) |
| Growth only | 2.44 (1.96 to 2.82) | 0.39 | 87.7 (76.9 to 98.9) | 2.68 (1.26 to 5.35) | 0.29 | 84.8 (43.5 to 102.5) |
| Last observation carried forward | 4.00 (2.28 to 5.77) | 0.30 | 20.3 (15.6 to 25.4) | 5.38 (2.02 to 7.85) | 0.24 | 50.6 (15.2 to 57.7) |

**Table D7.** Accuracy and ranking over all studies, with completion. W2, share of held-out arms predicted within twofold; *ρ*, rank correlation. The last two columns give the arms for which the method returned a value, of the arms that can be scored, for the volume and for percent inhibition.

| Method | Fold error | W2 | Inhibition error | *ρ* | Arms, volume | Arms, inhib. |
|---|---|---|---|---|---|---|
| **Untested dose (leave-one-dose-out)** 174 splits in 61 studies |  |  |  |  |  |  |
| Interpolation, plain mean | 1.51 (1.36 to 1.76) | 0.69 (0.60 to 0.78) | 11.7 (9.2 to 12.9) | 0.29 (0.07 to 0.50) | 169/174 | 174/174 |
| Interpolation, log-normal mean | 1.51 (1.36 to 1.76) | 0.69 (0.60 to 0.78) | 11.9 (9.6 to 15.8) | 0.06 (−0.16 to 0.29) | 169/174 | 174/174 |
| Simple rules | 1.51 (1.36 to 1.76) | 0.69 (0.60 to 0.78) | 11.7 (9.2 to 12.9) | 0.29 (0.07 to 0.50) | 169/174 | 174/174 |
| Mixed-effects growth | 1.54 (1.42 to 1.88) | 0.68 (0.58 to 0.77) | 12.3 (10.2 to 17.0) | 0.08 (−0.15 to 0.31) | 174/174 | 174/174 |
| Growth only | 1.80 (1.70 to 2.19) | 0.56 (0.47 to 0.65) | 73.5 (63.6 to 83.7) | 0.00 (0.00 to 0.00) | 174/174 | 174/174 |
| Last observation carried forward | 4.75 (3.12 to 7.04) | 0.24 (0.16 to 0.32) | 30.1 (22.8 to 38.4) | 0.00 (0.00 to 0.00) | 174/174 | 174/174 |
| Weekly-dose rule | – | – | – | 0.67 (0.49 to 0.83) | – | – |
| Dose rule | – | – | – | 0.67 (0.49 to 0.83) | – | – |
| Isotonic regression | – | – | – | 0.45 (0.23 to 0.65) | – | – |
| **Untested schedule (leave-one-schedule-out)** 57 splits in 24 studies |  |  |  |  |  |  |
| Interpolation, plain mean | 1.46 (1.21 to 2.98) | 0.62 (0.46 to 0.77) | 8.3 (4.1 to 20.9) | −0.02 (−0.38 to 0.32) | 72/77 | 76/77 |
| Interpolation, log-normal mean | 1.46 (1.21 to 2.98) | 0.62 (0.46 to 0.77) | 10.8 (4.9 to 24.0) | −0.16 (−0.51 to 0.17) | 72/77 | 76/77 |
| Simple rules | 1.55 (1.19 to 2.17) | 0.67 (0.51 to 0.80) | 15.3 (5.7 to 22.9) | 0.05 (−0.33 to 0.40) | 72/77 | 76/77 |
| Mixed-effects growth | 1.68 (1.34 to 3.02) | 0.64 (0.48 to 0.80) | 13.6 (8.1 to 23.8) | −0.02 (−0.35 to 0.30) | 77/77 | 77/77 |
| Growth only | 2.31 (1.83 to 3.45) | 0.41 (0.28 to 0.55) | 80.4 (63.0 to 84.6) | 0.00 (0.00 to 0.00) | 77/77 | 76/77 |
| Last observation carried forward | 2.86 (2.21 to 5.72) | 0.34 (0.19 to 0.49) | 20.6 (17.0 to 37.0) | 0.00 (0.00 to 0.00) | 77/77 | 77/77 |
| Weekly-dose rule | – | – | – | 0.59 (0.30 to 0.82) | – | – |
| Dose rule | – | – | – | 0.64 (0.46 to 0.81) | – | – |
| Isotonic regression | – | – | – | 0.05 (−0.33 to 0.40) | – | – |
| **Later course (early-to-late forecasting)** 323 splits in 323 studies |  |  |  |  |  |  |
| Interpolation, plain mean | 1.59 (1.50 to 1.72) | 0.66 (0.62 to 0.69) | 16.6 (14.5 to 17.8) | – | 990/990 | 644/644 |
| Interpolation, log-normal mean | 1.59 (1.50 to 1.72) | 0.66 (0.62 to 0.69) | 16.5 (14.8 to 18.7) | – | 990/990 | 644/644 |
| Simple rules | 1.59 (1.50 to 1.72) | 0.66 (0.62 to 0.69) | 12.9 (11.4 to 15.1) | – | 990/990 | 644/644 |
| Mixed-effects growth | 1.66 (1.58 to 1.81) | 0.61 (0.57 to 0.66) | 16.1 (14.0 to 18.5) | – | 990/990 | 644/644 |
| Gompertz per arm | 1.62 (1.52 to 1.76) | 0.66 (0.62 to 0.69) | 18.6 (16.9 to 20.9) | – | 990/990 | 643/644 |
| Growth only | 2.01 (1.86 to 2.11) | 0.50 (0.46 to 0.54) | 58.1 (54.5 to 65.0) | – | 990/990 | 644/644 |
| Last observation carried forward | 2.79 (2.53 to 2.97) | 0.29 (0.25 to 0.33) | 15.0 (13.9 to 17.4) | – | 990/990 | 644/644 |

**Table D8.** Prediction intervals over all studies. C90, coverage of the 90% interval (nominal 0.90); C90 (≤1000-fold), coverage when intervals wider than 1000-fold count as misses; width, median ratio of the upper to the lower limit; >1000-fold, share of intervals wider than that; IS, interval score on the log scale (lower is better). Methods are compared by the mean of the study means, which is the proper score; the median of the study medians is given as a description.

| Method | C90 | C90 (≤1000-fold) | Width (fold) | >1000-fold | IS (mean) | IS (median) |
|---|---|---|---|---|---|---|
| **Untested dose (leave-one-dose-out)** 174 splits in 61 studies |  |  |  |  |  |  |
| Interpolation, plain mean | 0.70 (0.65 to 0.74) | 0.69 (0.64 to 0.74) | 3.7 | 0.007 | 4.94 (3.81 to 6.23) | 1.72 |
| Interpolation, log-normal mean | 0.70 (0.65 to 0.74) | 0.69 (0.64 to 0.74) | 3.7 | 0.007 | 4.94 (3.81 to 6.23) | 1.72 |
| Simple rules | 0.70 (0.65 to 0.74) | 0.69 (0.64 to 0.74) | 3.7 | 0.007 | 4.94 (3.81 to 6.23) | 1.72 |
| Mixed-effects growth | 0.76 (0.72 to 0.80) | 0.73 (0.69 to 0.78) | 4.6 | 0.028 | 4.90 (3.67 to 6.43) | 1.79 |
| Growth only | 0.81 (0.79 to 0.83) | 0.78 (0.73 to 0.82) | 10.5 | 0.033 | 4.83 (4.07 to 5.67) | 2.35 |
| Last observation carried forward | 0.26 (0.22 to 0.31) | 0.26 (0.22 to 0.31) | 2.2 | 0.000 | 15.54 (12.59 to 18.93) | 8.72 |
| **Untested schedule (leave-one-schedule-out)** 57 splits in 24 studies |  |  |  |  |  |  |
| Interpolation, plain mean | 0.64 (0.56 to 0.71) | 0.62 (0.53 to 0.69) | 4.9 | 0.028 | 6.56 (4.18 to 9.43) | 2.24 |
| Interpolation, log-normal mean | 0.64 (0.56 to 0.71) | 0.62 (0.53 to 0.69) | 4.9 | 0.028 | 6.56 (4.18 to 9.43) | 2.24 |
| Simple rules | 0.65 (0.58 to 0.72) | 0.62 (0.55 to 0.69) | 4.9 | 0.028 | 6.49 (4.33 to 9.12) | 2.16 |
| Mixed-effects growth | 0.76 (0.68 to 0.82) | 0.65 (0.56 to 0.74) | 4.9 | 0.125 | 5.57 (3.82 to 7.39) | 2.19 |
| Growth only | 0.82 (0.77 to 0.86) | 0.77 (0.68 to 0.85) | 11.0 | 0.053 | 5.60 (4.11 to 7.12) | 2.97 |
| Last observation carried forward | 0.27 (0.19 to 0.35) | 0.27 (0.19 to 0.35) | 2.0 | 0.000 | 13.80 (9.72 to 18.73) | 6.23 |
| **Later course (early-to-late forecasting)** 323 splits in 323 studies |  |  |  |  |  |  |
| Interpolation, plain mean | 0.61 (0.58 to 0.64) | 0.61 (0.58 to 0.63) | 3.1 | 0.004 | 8.73 (6.85 to 11.05) | 1.64 |
| Interpolation, log-normal mean | 0.61 (0.58 to 0.64) | 0.61 (0.58 to 0.63) | 3.1 | 0.004 | 8.73 (6.85 to 11.05) | 1.64 |
| Simple rules | 0.61 (0.58 to 0.64) | 0.61 (0.58 to 0.63) | 3.1 | 0.004 | 8.73 (6.85 to 11.05) | 1.64 |
| Mixed-effects growth | 0.75 (0.73 to 0.78) | 0.73 (0.70 to 0.76) | 6.4 | 0.039 | 8.80 (6.46 to 11.46) | 2.06 |
| Gompertz per arm | 0.59 (0.56 to 0.61) | 0.59 (0.56 to 0.61) | 2.9 | 0.002 | 8.16 (6.51 to 10.08) | 1.50 |
| Growth only | 0.55 (0.52 to 0.58) | 0.55 (0.52 to 0.57) | 3.8 | 0.003 | 10.08 (7.96 to 12.72) | 1.84 |
| Last observation carried forward | 0.43 (0.41 to 0.46) | 0.43 (0.41 to 0.46) | 3.1 | 0.004 | 8.13 (7.52 to 8.79) | 3.30 |

**Table D9.** Dose task: prediction intervals by position of the held-out dose, all studies. Columns as in Table D8.

| Method | C90 | C90 (≤1000-fold) | Width (fold) | >1000-fold | IS (mean) | IS (median) |
|---|---|---|---|---|---|---|
| **Lowest or highest dose (extrapolated)** 137 splits in 61 studies |  |  |  |  |  |  |
| Interpolation, plain mean | 0.69 (0.64 to 0.74) | 0.68 (0.63 to 0.73) | 3.6 | 0.005 | 5.16 (3.92 to 6.57) | 1.72 |
| Interpolation, log-normal mean | 0.69 (0.64 to 0.74) | 0.68 (0.63 to 0.73) | 3.6 | 0.005 | 5.16 (3.92 to 6.57) | 1.72 |
| Simple rules | 0.69 (0.64 to 0.74) | 0.68 (0.63 to 0.73) | 3.6 | 0.005 | 5.16 (3.92 to 6.57) | 1.72 |
| Mixed-effects growth | 0.75 (0.70 to 0.79) | 0.72 (0.67 to 0.77) | 4.6 | 0.029 | 5.16 (3.83 to 6.73) | 1.79 |
| Growth only | 0.79 (0.76 to 0.82) | 0.76 (0.71 to 0.80) | 10.4 | 0.033 | 5.22 (4.31 to 6.28) | 2.35 |
| Last observation carried forward | 0.25 (0.21 to 0.30) | 0.25 (0.21 to 0.30) | 2.2 | 0.000 | 15.56 (12.61 to 18.90) | 9.30 |
| **Dose between two tested doses (interpolated)** 37 splits in 25 studies |  |  |  |  |  |  |
| Interpolation, plain mean | 0.77 (0.68 to 0.84) | 0.76 (0.67 to 0.83) | 3.4 | 0.010 | 3.73 (2.38 to 5.64) | 1.66 |
| Interpolation, log-normal mean | 0.77 (0.68 to 0.84) | 0.76 (0.67 to 0.83) | 3.4 | 0.010 | 3.73 (2.38 to 5.64) | 1.66 |
| Simple rules | 0.77 (0.68 to 0.84) | 0.76 (0.67 to 0.83) | 3.4 | 0.010 | 3.73 (2.38 to 5.64) | 1.66 |
| Mixed-effects growth | 0.84 (0.79 to 0.89) | 0.83 (0.78 to 0.88) | 4.3 | 0.011 | 2.97 (2.32 to 3.73) | 1.56 |
| Growth only | 0.91 (0.88 to 0.94) | 0.87 (0.78 to 0.93) | 9.7 | 0.040 | 3.34 (2.61 to 4.13) | 2.27 |
| Last observation carried forward | 0.23 (0.15 to 0.31) | 0.23 (0.15 to 0.31) | 1.9 | 0.000 | 17.34 (11.80 to 24.28) | 9.95 |

**Table D10.** Ranking of arms held out together, all studies. Two treated arms of one compound and dose unit are held out together (pairs: 178 splits in 34 studies from 18 articles) or, as a sensitivity analysis, three (triples: 110 splits in 15 studies from 8 articles), and one fit predicts all of them. *ρ*, Spearman correlation within the split (equal to Kendall’s *τ*_*b*_ for pairs); top-1, share of a method’s predicted best arms that are observed best (a constant prediction scores 0.50 on pairs and 0.33 on triples). The Gompertz curve per arm does not apply.

|  | Pairs |  | Triples |  |  |
| Method | *ρ* (= *τ<sub>b</sub>*) | Top-1 | *ρ* | *τ<sub>b</sub>* | Top-1 |
|---|---|---|---|---|---|
| Weekly-dose rule | 0.74 (0.59 to 0.86) | 0.87 (0.80 to 0.93) | 0.88 (0.74 to 0.97) | 0.86 (0.72 to 0.95) | 0.86 (0.77 to 0.94) |
| Dose rule | 0.70 (0.57 to 0.81) | 0.85 (0.79 to 0.90) | 0.80 (0.66 to 0.92) | 0.78 (0.64 to 0.90) | 0.76 (0.64 to 0.89) |
| Isotonic regression | 0.63 (0.53 to 0.72) | 0.82 (0.77 to 0.86) | 0.69 (0.57 to 0.78) | 0.67 (0.55 to 0.76) | 0.70 (0.63 to 0.76) |
| Interpolation, plain mean | 0.67 (0.58 to 0.75) | 0.84 (0.79 to 0.87) | 0.69 (0.57 to 0.78) | 0.67 (0.55 to 0.76) | 0.70 (0.63 to 0.76) |
| Mixed-effects growth | 0.61 (0.50 to 0.71) | 0.80 (0.75 to 0.85) | 0.68 (0.56 to 0.77) | 0.66 (0.55 to 0.75) | 0.70 (0.63 to 0.76) |
| Growth only | 0.00 (0.00 to 0.00) | 0.50 (0.50 to 0.50) | 0.00 (0.00 to 0.00) | 0.00 (0.00 to 0.00) | 0.33 (0.33 to 0.33) |
| Last observation carried forward | 0.00 (0.00 to 0.00) | 0.50 (0.50 to 0.50) | 0.00 (0.00 to 0.00) | 0.00 (0.00 to 0.00) | 0.33 (0.33 to 0.33) |

**Table D11.** Ranking of pairs of arms held out together, by study set. Rank correlation; the values of Fig. 4c. Growth only and last observation carried forward score zero by construction.

| Method | ● Development set | ● Independent set | All studies |
|---|---|---|---|
| Studies and pairs | 28 studies, 137 pairs | 6 studies, 41 pairs | 34 studies, 178 pairs |
| Weekly-dose rule | 0.76 (0.61 to 0.89) | 0.64 (0.24 to 0.90) | 0.74 (0.59 to 0.86) |
| Dose rule | 0.72 (0.59 to 0.84) | 0.57 (0.20 to 0.88) | 0.70 (0.57 to 0.81) |
| Isotonic regression | 0.63 (0.54 to 0.72) | 0.63 (0.23 to 0.88) | 0.63 (0.53 to 0.72) |
| Interpolation, plain mean | 0.63 (0.54 to 0.72) | 0.85 (0.76 to 0.94) | 0.67 (0.58 to 0.75) |
| Mixed-effects growth | 0.61 (0.50 to 0.70) | 0.63 (0.23 to 0.88) | 0.61 (0.50 to 0.71) |

**Table D12.** Width and score of the prediction intervals in the two study sets. The values of Fig. D1. Width, median ratio of the upper to the lower limit; interval score as the mean of the study means (lower is better).

|  | Width (fold) |  | Interval score |  |
| Method | ● Dev. | ● Ind. | ● Dev. | ● Ind. |
|---|---|---|---|---|
| **Untested dose (leave-one-dose-out)** |  |  |  |  |
| Interpolation, plain mean | 3.7 (3.1 to 4.8) | 3.9 (2.4 to 5.4) | 5.13 (3.59 to 6.85) | 4.55 (3.41 to 6.11) |
| Interpolation, log-normal mean | 3.7 (3.1 to 4.8) | 3.9 (2.4 to 5.4) | 5.13 (3.59 to 6.85) | 4.55 (3.41 to 6.11) |
| Simple rules | 3.7 (3.1 to 4.8) | 3.9 (2.4 to 5.4) | 5.13 (3.59 to 6.85) | 4.55 (3.41 to 6.11) |
| Mixed-effects growth | 4.9 (4.2 to 7.3) | 3.9 (2.4 to 7.1) | 5.21 (3.47 to 7.32) | 4.27 (3.20 to 5.75) |
| Growth only | 10.2 (6.0 to 17.6) | 11.2 (5.3 to 15.2) | 4.84 (3.93 to 5.84) | 4.82 (3.69 to 6.28) |
| Last observation carried forward | 2.3 (1.9 to 2.5) | 1.9 (1.3 to 2.7) | 16.02 (12.01 to 20.99) | 14.56 (11.91 to 17.43) |
| **Untested schedule (leave-one-schedule-out)** |  |  |  |  |
| Interpolation, plain mean | 5.0 (2.3 to 11.2) | 4.8 (1.5 to 9.3) | 6.01 (2.98 to 9.40) | 7.04 (3.62 to 11.33) |
| Interpolation, log-normal mean | 5.0 (2.3 to 11.2) | 4.8 (1.5 to 9.3) | 6.01 (2.98 to 9.40) | 7.04 (3.62 to 11.33) |
| Simple rules | 5.0 (2.3 to 11.2) | 4.8 (1.5 to 9.3) | 6.14 (3.27 to 9.51) | 6.78 (3.69 to 10.45) |
| Mixed-effects growth | 5.5 (2.5 to 396.7) | 4.0 (2.0 to 61.5) | 5.92 (3.11 to 8.85) | 5.28 (3.02 to 7.67) |
| Growth only | 11.7 (5.8 to 33.6) | 8.7 (5.7 to 31.1) | 4.90 (3.18 to 6.87) | 6.19 (3.95 to 8.66) |
| Last observation carried forward | 1.9 (1.8 to 3.0) | 2.1 (1.1 to 5.1) | 15.60 (7.57 to 26.05) | 12.29 (9.13 to 15.47) |
| **Later course (early-to-late forecasting)** |  |  |  |  |
| Interpolation, plain mean | 3.0 (2.7 to 3.4) | 3.2 (3.0 to 3.6) | 10.97 (7.08 to 16.00) | 6.96 (5.74 to 8.36) |
| Interpolation, log-normal mean | 3.0 (2.7 to 3.4) | 3.2 (3.0 to 3.6) | 10.97 (7.08 to 16.00) | 6.96 (5.74 to 8.36) |
| Simple rules | 3.0 (2.7 to 3.4) | 3.2 (3.0 to 3.6) | 10.97 (7.08 to 16.00) | 6.96 (5.74 to 8.36) |
| Mixed-effects growth | 6.6 (5.1 to 7.9) | 6.3 (5.1 to 7.5) | 8.02 (5.28 to 11.66) | 9.42 (6.20 to 13.69) |
| Gompertz per arm | 2.8 (2.5 to 3.1) | 3.2 (2.8 to 3.6) | 9.94 (6.87 to 13.69) | 6.75 (5.41 to 8.38) |
| Growth only | 3.7 (3.4 to 4.5) | 3.9 (3.5 to 4.4) | 13.09 (8.92 to 18.48) | 7.70 (6.21 to 9.51) |
| Last observation carried forward | 3.0 (2.7 to 3.4) | 3.2 (3.0 to 3.6) | 7.63 (6.67 to 8.66) | 8.53 (7.73 to 9.35) |

**Table D13.** Missing answers. The fixed panel holds every held-out arm that can be scored, whatever a method returns: for the volume, an arm with a day on which at least half of its animals are measured; for inhibition, a treated arm for which the control grew enough. Fold and inhibition errors in the other tables use the arms that every method answered, so one method can remove an arm for all. The head lines give the size of the panel and the arms answered by all methods, for the volume and for inhibition. Missing, arms of the panel without an answer: a, the arms that the method uses were not followed to the day of scoring; b, the method has no mean volume on day 0, from which the change is counted; c, the method predicts no change of the control. Close, percent of arms within twofold (volume) or within 10 points (inhibition), each study weighted equally, on the arms that every method answered and on the whole panel with a miss for each missing answer.

|  | Volume |  |  | Inhibition |  |  |
| Method | Missing | Close, answered by all | Close, missing = miss | Missing | Close, answered by all | Close, missing = miss |
|---|---|---|---|---|---|---|
| **Untested dose (leave-one-dose-out)** panel: 174 and 174 arms in 61 studies; answered by all: 169 and 174 |  |  |  |  |  |  |
| Interpolation, plain mean | 5 (a) | 69 | 68 | 0 | 42 | 42 |
| Interpolation, log-normal mean | 5 (a) | 69 | 68 | 0 | 46 | 46 |
| Simple rules | 5 (a) | 69 | 68 | 0 | 42 | 42 |
| Mixed-effects growth | 0 | 68 | 67 | 0 | 40 | 40 |
| Growth only | 0 | 56 | 57 | 0 | 4 | 4 |
| Last observation carried forward | 0 | 24 | 24 | 0 | 18 | 18 |
| **Untested schedule (leave-one-schedule-out)** panel: 77 and 77 arms in 24 studies; answered by all: 72 and 75 |  |  |  |  |  |  |
| Interpolation, plain mean | 5 (a) | 62 | 59 | 1 (a) | 56 | 56 |
| Interpolation, log-normal mean | 5 (a) | 62 | 59 | 1 (a) | 54 | 51 |
| Simple rules | 5 (a) | 67 | 64 | 1 (a) | 46 | 48 |
| Mixed-effects growth | 0 | 64 | 60 | 0 | 40 | 40 |
| Growth only | 0 | 41 | 40 | 1 (c) | 3 | 3 |
| Last observation carried forward | 0 | 34 | 34 | 0 | 27 | 27 |
| **Later course (early-to-late forecasting)** panel: 990 and 644 arms in 323 studies; answered by all: 990 and 643 |  |  |  |  |  |  |
| Interpolation, plain mean | 0 | 66 | 66 | 0 | 37 | 37 |
| Interpolation, log-normal mean | 0 | 66 | 66 | 0 | 36 | 36 |
| Simple rules | 0 | 66 | 66 | 0 | 42 | 42 |
| Mixed-effects growth | 0 | 61 | 61 | 0 | 33 | 33 |
| Gompertz per arm | 0 | 66 | 66 | 1 (b) | 30 | 30 |
| Growth only | 0 | 50 | 50 | 0 | 11 | 11 |
| Last observation carried forward | 0 | 29 | 29 | 0 | 37 | 37 |

**Figure D2.**
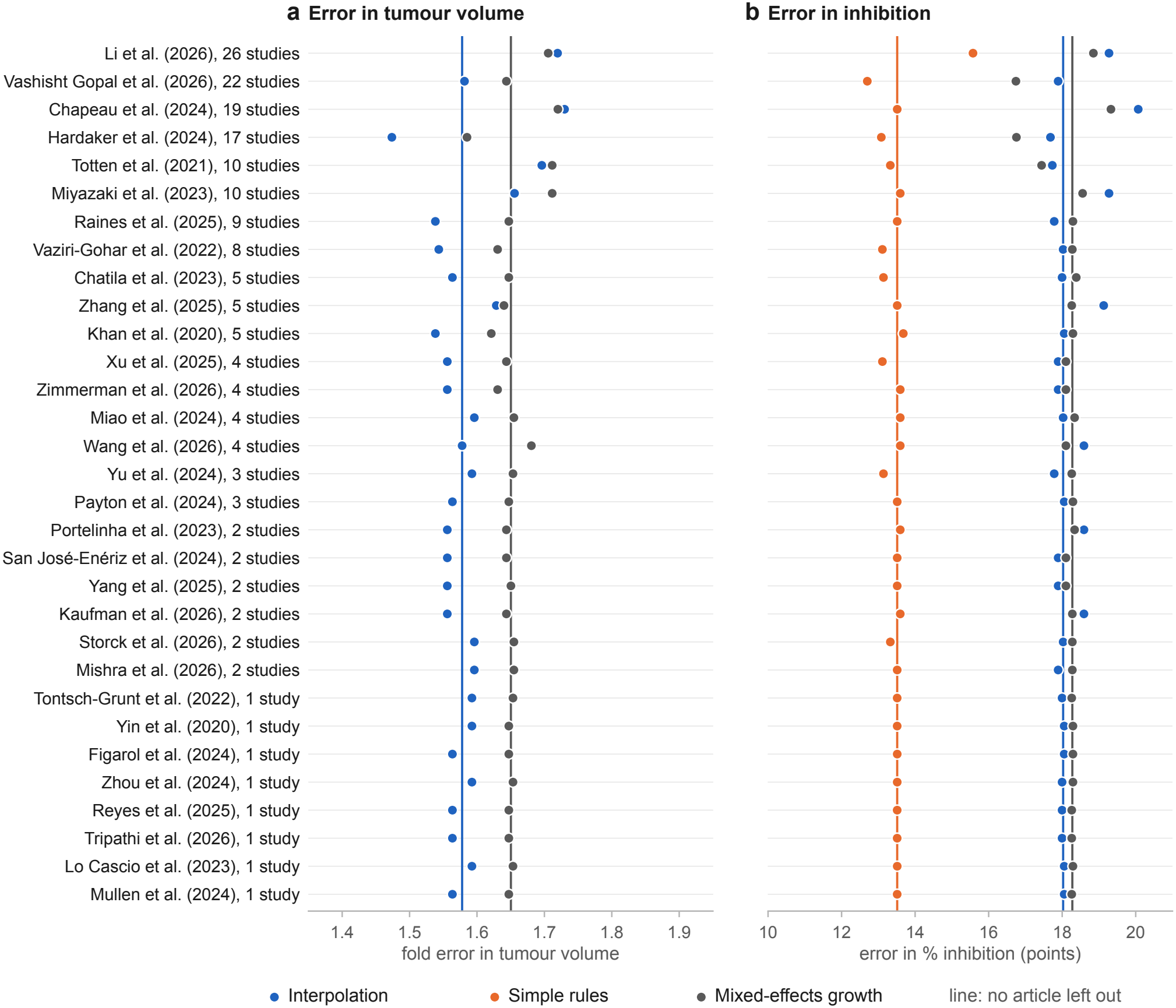
Influence of single articles on the independent forecasting task. Each point is the error over the independent studies without the article of its row; vertical lines mark the values with all 31 articles. **a**, Fold error in tumour volume; the simple rules have the volumes of interpolation. **b**, Error in percent inhibition. Articles are ordered by their number of studies. Without one article the fold error of interpolation lies between 1.47 and 1.73, and the inhibition error of the simple rules between 12.7 and 15.6 points.

**Table D14.** Studies that publish group summaries only. These 15 studies give one value per arm and day. The predicted median is compared with the published mean, for every method. They have no score for intervals and are never held out in the dose and schedule tasks.

| Tumour model | Compounds | Set | Published value | Published spread | DOI |
|---|---|---|---|---|---|
| RS4;11 acute lymphoblastic leukaemia (BCL-2 dependent) | AZD0466 | development | geometric mean | geometric standard error | 10.1038/s42003-020-01631-8 |
| SU-DHL-4 germinal-centre B-cell diffuse large B-cell lymphoma | AZD0466; rituximab | development | geometric mean | geometric standard error | 10.1038/s42003-020-01631-8 |
| RS4;11 acute lymphoblastic leukaemia (BCL-2 dependent) | SPL-8931 (AZD4320-dendrimer conjugate); SPL-8932 (AZD4320-dendrimer conjugate); SPL-8933 (AZD4320-dendrimer conjugate); AZD4320 | development | geometric mean | geometric standard error | 10.1038/s42003-020-01631-8 |
| CTG-0848 NSCLC PDX (CD74-ROS1 fusion), Champions Oncology | DS-6051b (taletrectinib) | development | arithmetic mean | standard error | 10.1038/s41467-019-11496-z |
| KM12 colorectal (TPM3-NTRK1 fusion) | DS-6051b (taletrectinib) | development | arithmetic mean | standard error | 10.1038/s41467-019-11496-z |
| DOHH2 B-cell (follicular/transformed) lymphoma | PCLX-001 (zelenirstat) | development | arithmetic mean | standard deviation | 10.1038/s41467-020-18998-1 |
| HBCx-17 TNBC | olaparib; cisplatin | development | arithmetic mean | standard error | 10.1038/s41467-025-59151-0 |
| HBCx-9 TNBC | olaparib; cisplatin | development | arithmetic mean | standard error | 10.1038/s41467-025-59151-0 |
| Ba/F3 expressing KIF5B-RET (wild type) (engineered murine pro-B cells) | vepafestinib (TAS0953/HM06); pralsetinib | independent | arithmetic mean | standard error | 10.1038/s43018-023-00630-y |
| Ba/F3 expressing KIF5B-RET (wild type) (engineered murine pro-B cells) | vepafestinib (TAS0953/HM06); selpercatinib | independent | arithmetic mean | standard error | 10.1038/s43018-023-00630-y |
| Ba/F3 expressing KIF5B-RET (wild type) (engineered murine pro-B cells) | vepafestinib (TAS0953/HM06) | independent | arithmetic mean | standard error | 10.1038/s43018-023-00630-y |
| Ba/F3 expressing KIF5B-RET G810R (solvent front mutation) (engineered murine pro-B cells) | vepafestinib (TAS0953/HM06); selpercatinib; pralsetinib | independent | arithmetic mean | standard error | 10.1038/s43018-023-00630-y |
| Ba/F3 expressing KIF5B-RET G810R (solvent front mutation) (engineered murine pro-B cells) | vepafestinib (TAS0953/HM06); selpercatinib; pralsetinib | independent | arithmetic mean | standard error | 10.1038/s43018-023-00630-y |
| LC-2/ad non-small cell lung cancer, CCDC6-RET fusion | vepafestinib (TAS0953/HM06) | independent | arithmetic mean | standard error | 10.1038/s43018-023-00630-y |
| DFCI112F / DFCI112Ad 4:1 transformed SCLC | trametinib; cisplatin | development | arithmetic mean | standard error | 10.1172/jci.insight.197008 |

**Table D15.**
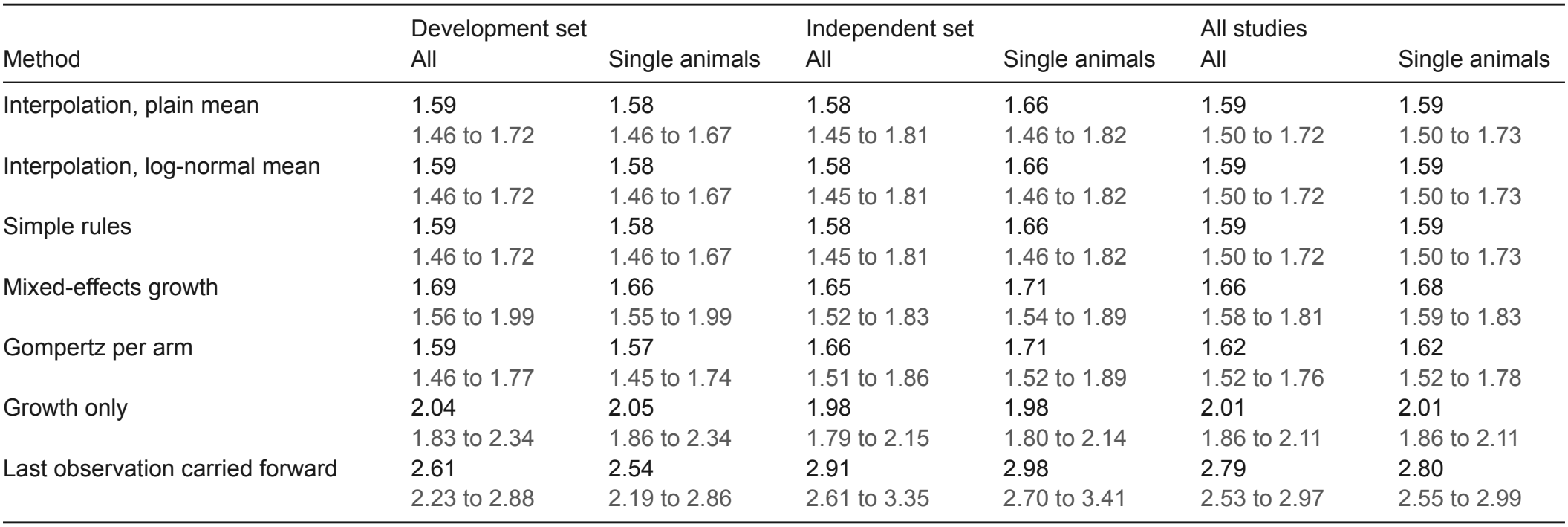
Forecasts with and without the studies that publish group summaries. Fold error in the later course with 95% intervals over studies. Single animals, the 136 development and 172 independent studies (308 in all) with a value for every animal. The inhibition error and the scores of the intervals do not change, because these studies have no such score.

|  | Development set |  | Independent set |  | All studies |  |
| Method | All | Single animals | All | Single animals | All | Single animals |
|---|---|---|---|---|---|---|
| Interpolation, plain mean | 1.59 | 1.58 | 1.58 | 1.66 | 1.59 | 1.59 |
|  | 1.46 to 1.72 | 1.46 to 1.67 | 1.45 to 1.81 | 1.46 to 1.82 | 1.50 to 1.72 | 1.50 to 1.73 |
| Interpolation, log-normal mean | 1.59 | 1.58 | 1.58 | 1.66 | 1.59 | 1.59 |
|  | 1.46 to 1.72 | 1.46 to 1.67 | 1.45 to 1.81 | 1.46 to 1.82 | 1.50 to 1.72 | 1.50 to 1.73 |
| Simple rules | 1.59 | 1.58 | 1.58 | 1.66 | 1.59 | 1.59 |
|  | 1.46 to 1.72 | 1.46 to 1.67 | 1.45 to 1.81 | 1.46 to 1.82 | 1.50 to 1.72 | 1.50 to 1.73 |
| Mixed-effects growth | 1.69 | 1.66 | 1.65 | 1.71 | 1.66 | 1.68 |
|  | 1.56 to 1.99 | 1.55 to 1.99 | 1.52 to 1.83 | 1.54 to 1.89 | 1.58 to 1.81 | 1.59 to 1.83 |
| Gompertz per arm | 1.59 | 1.57 | 1.66 | 1.71 | 1.62 | 1.62 |
|  | 1.46 to 1.77 | 1.45 to 1.74 | 1.51 to 1.86 | 1.52 to 1.89 | 1.52 to 1.76 | 1.52 to 1.78 |
| Growth only | 2.04 | 2.05 | 1.98 | 1.98 | 2.01 | 2.01 |
|  | 1.83 to 2.34 | 1.86 to 2.34 | 1.79 to 2.15 | 1.80 to 2.14 | 1.86 to 2.11 | 1.86 to 2.11 |
| Last observation carried forward | 2.61 | 2.54 | 2.91 | 2.98 | 2.79 | 2.80 |
|  | 2.23 to 2.88 | 2.19 to 2.86 | 2.61 to 3.35 | 2.70 to 3.41 | 2.53 to 2.97 | 2.55 to 2.99 |

#### How interpolation uses the starting volume

With the plain mean, interpolation predicts 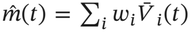 for a held-out arm, with the neighbours’ mean volumes 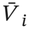 and weights that add up to 1. Its change from day 0 is then 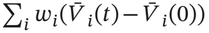, and its inhibition is the same weighted average of the neighbours’ inhibitions. This holds whatever the arms started from, because *m̂*(0) comes from the same curve; the starting volumes of the held-out arm itself are not used. Two neighbours without any effect therefore give 0%. For example, let the control and one neighbour grow from 100 to 500 mm^3^, the other neighbour from 200 to 600 mm^3^, and let the weights be equal: the curve runs from 150 to 550 mm^3^, and the inhibition is 100(1 − 400/400) = 0%. With the arm’s own start of 100 mm^3^ it would be 100(1 − 450/400) = −12.5%. The condition is that each neighbour’s mean on day 0 and on day *t* is taken over the same animals. The observed inhibition is computed from the animals measured on day *t*, so when animals of a neighbour have been lost by then, the prediction is no longer exactly the average of the neighbours’ observed inhibitions. The scorer’s tests contain both cases. Table D16 compares other ways to use the starting volume on the development studies; none of the differences is resolved.

**Table D16.** Other ways to use the starting volume of a held-out arm, development studies only. Interpolation with the plain mean. Median over studies of each study’s median; difference, in points for inhibition and as a ratio of fold errors for the volume, from the version used in this article, with 95% intervals from a paired bootstrap over studies. If the endpoint volume is the arm’s own starting mean plus the interpolated change, the inhibition is that of the first line, because the change is the same.

| Version | Error | Difference |
|---|---|---|
| **Untested dose (leave-one-dose-out)** 41 development studies |  |  |
| Inhibition error (points): start of the arm from the interpolated curve (used) | 11.3 | – |
| Inhibition error (points): the arm’s own starting mean | 11.6 | 0.3 (−1.2 to 1.0) |
| Fold error: interpolated median (used) | 1.43 | – |
| Fold error: own starting mean plus the interpolated change of the mean | 1.46 | 1.02 (0.93 to 1.21) |
| Fold error: own starting median plus the interpolated change of the median | 1.43 | 1.00 (0.97 to 1.08) |
| **Untested schedule (leave-one-schedule-out)** 11 development studies |  |  |
| Inhibition error (points): start of the arm from the interpolated curve (used) | 13.7 | – |
| Inhibition error (points): the arm’s own starting mean | 13.2 | −0.6 (−5.0 to 3.2) |
| Fold error: interpolated median (used) | 1.50 | – |
| Fold error: own starting mean plus the interpolated change of the mean | 1.86 | 1.24 (0.86 to 1.49) |
| Fold error: own starting median plus the interpolated change of the median | 1.50 | 1.00 (0.90 to 1.11) |

#### Exact scoring of zeros

No logarithm of 0 is taken. Limits, observed volumes and predicted volumes are raised to the study’s smallest positive volume before the logarithm, in the fold error and in the interval score. An observed 0 therefore lies inside an interval exactly when the interval score charges no miss for it. The width of an interval is computed from the limits as predicted: a lower limit of 0 makes it infinitely wide, and it counts as wider than 1000-fold. With the 5% limit, volumes are raised to 5% of the arm’s starting median, which can lie below the study’s smallest positive volume; if the arm started at 0, the smallest positive volume is used again. Table D17 gives examples, which are also tests of the scorer. On the evaluation day for percent TGI, the share of held-out treated arms with fewer than 75% of their animals still measured was 0.046, 0.143 and 0.076 in the three tasks (control arms 0.144, 0.325 and 0.137). Arms whose predicted mean exceeds three times the predicted median (of the arm or its control) are 11 of 174, 6 of 76 and 6 of 644 in the three tasks for interpolation, and 12, 12 and 51 for the mixed-effects model.

**Table D17.** Worked examples in a study whose smallest positive volume is 4 mm^3^. Left, the 90% interval and an observed volume in mm^3^. Right, the starting, observed and predicted medians of an arm in mm^3^, and the absolute log ratio with the smallest positive volume and with the 5% limit.

| Interval | Observed | Inside | Interval score | Start | Observed | Predicted | Log ratio | With 5% limit |
|---|---|---|---|---|---|---|---|---|
| 50 to 200 | 100 | yes | 1.386 | 200 | 50 | 100 | 0.693 | 0.693 |
| 50 to 200 | 300 | no | 9.496 | 200 | 0 | 3 | 0.000 | 0.000 |
| 2 to 40 | 0 | yes | 2.303 | 200 | 0 | 30 | 2.015 | 1.099 |
| 6 to 40 | 0 | no | 10.006 | 40 | 0 | 10 | 0.916 | 1.609 |
| 0 to 200 | 100 | yes | 3.912 | 0 | 0 | 30 | 2.015 | 2.015 |
| 0 to 0 | 0 | yes | 0.000 |  |  |  |  |  |
| 1 to 3 | 5 | no | 4.463 |  |  |  |  |  |

### E Paired comparisons of the methods

This section shows which differences between methods are resolved. In Tables E1 to E3, interpolation with the plain mean is compared with each other reference: the ratio of fold errors is that of interpolation divided by that of the other method (below 1, interpolation is better), and the other columns are differences, interpolation minus the other method (negative inhibition error or interval score, or positive coverage, favours interpolation). In parentheses, 95% intervals from a paired bootstrap over studies (first line) and over articles (second line). Bold values are resolved: both intervals exclude 1 for the ratio and 0 for the differences.

**Table E1.** Interpolation against the other references, all studies.

| Interpolation compared with | Ratio of fold errors | Inhibition error (points) | Coverage | Interval score (mean) |
|---|---|---|---|---|
| **Untested dose (leave-one-dose-out)** |  |  |  |  |
| Interpolation, log-normal mean | 1.00 (1.00 to 1.00)<br>(1.00 to 1.00) | −0.2 (−3.6 to +2.0)<br>(−3.7 to +2.1) | 0.00 (0.00 to 0.00)<br>(0.00 to 0.00) | 0.00 (0.00 to 0.00)<br>(0.00 to 0.00) |
| Simple rules | 1.00 (1.00 to 1.00)<br>(1.00 to 1.00) | 0.0 (0.0 to 0.0)<br>(0.0 to 0.0) | 0.00 (0.00 to 0.00)<br>(0.00 to 0.00) | 0.00 (0.00 to 0.00)<br>(0.00 to 0.00) |
| Mixed-effects growth | 0.98 (0.84 to 1.05)<br>(0.85 to 1.05) | −0.7 (−4.5 to +1.0)<br>(−4.6 to +0.9) | **−0.06** (−0.09 to −0.03)<br>(−0.10 to −0.03) | +0.04 (−1.16 to +0.95)<br>(−1.24 to +0.97) |
| Growth only | **0.84** (0.72 to 0.94)<br>(0.72 to 0.96) | **−61.8** (−71.9 to −50.9)<br>(−73.3 to −46.6) | **−0.11** (−0.15 to −0.08)<br>(−0.17 to −0.07) | +0.11 (−0.47 to +0.78)<br>(−0.53 to +0.97) |
| Last observation carried forward | **0.32** (0.21 to 0.50)<br>(0.20 to 0.54) | **−18.4** (−27.2 to −10.9)<br>(−29.4 to −9.3) | **+0.44** (+0.38 to +0.49)<br>(+0.38 to +0.49) | **−10.60** (−13.76 to −8.01)<br>(−14.77 to −7.47) |
| **Untested schedule (leave-one-schedule-out)** |  |  |  |  |
| Interpolation, log-normal mean | 1.00 (1.00 to 1.00)<br>(1.00 to 1.00) | −2.5 (−11.4 to +3.4)<br>(−9.0 to +2.1) | 0.00 (0.00 to 0.00)<br>(0.00 to 0.00) | 0.00 (0.00 to 0.00)<br>(0.00 to 0.00) |
| Simple rules | 0.94 (0.77 to 1.58)<br>(0.77 to 1.71) | −7.0 (−10.6 to +0.8)<br>(−14.7 to +1.6) | −0.01 (−0.03 to +0.01)<br>(−0.03 to +0.01) | +0.08 (−0.42 to +0.65)<br>(−0.41 to +0.76) |
| Mixed-effects growth | 0.87 (0.77 to 1.30)<br>(0.77 to 1.54) | −5.3 (−13.4 to +2.5)<br>(−12.6 to +3.0) | **−0.12** (−0.18 to −0.06)<br>(−0.20 to −0.03) | +0.99 (+0.01 to +2.55)<br>(−0.05 to +2.73) |
| Growth only | 0.63 (0.47 to 1.05)<br>(0.50 to 1.28) | **−72.1** (−79.4 to −50.1)<br>(−79.9 to −42.1) | **−0.18** (−0.26 to −0.10)<br>(−0.30 to −0.05) | +0.96 (−0.34 to +2.93)<br>(−0.32 to +2.99) |
| Last observation carried forward | 0.51 (0.27 to 0.98)<br>(0.26 to 1.34) | **−12.3** (−22.9 to −1.6)<br>(−26.4 to −2.0) | **+0.37** (+0.30 to +0.45)<br>(+0.29 to +0.45) | **−7.24** (−11.63 to −3.08)<br>(−12.86 to −1.56) |
| **Later course (early-to-late forecasting)** |  |  |  |  |
| Interpolation, log-normal mean | 1.00 (1.00 to 1.00)<br>(1.00 to 1.00) | +0.1 (−1.2 to +0.8)<br>(−1.3 to +0.7) | 0.00 (0.00 to 0.00)<br>(0.00 to 0.00) | 0.00 (0.00 to 0.00)<br>(0.00 to 0.00) |
| Simple rules | 1.00 (1.00 to 1.00)<br>(1.00 to 1.00) | **+3.7** (+1.3 to +5.4)<br>(+0.8 to +5.6) | 0.00 (0.00 to 0.00)<br>(0.00 to 0.00) | 0.00 (0.00 to 0.00)<br>(0.00 to 0.00) |
| Mixed-effects growth | 0.96 (0.88 to 1.00)<br>(0.86 to 1.00) | +0.5 (−1.9 to +2.4)<br>(−2.1 to +2.2) | **−0.14** (−0.16 to −0.12)<br>(−0.17 to −0.12) | −0.07 (−2.11 to +1.57)<br>(−3.62 to +2.64) |
| Gompertz per arm | 0.98 (0.92 to 1.04)<br>(0.91 to 1.06) | **−2.0** (−4.1 to −0.7)<br>(−4.0 to −0.7) | +0.02 (0.00 to +0.04)<br>(0.00 to +0.05) | +0.57 (−0.22 to +1.50)<br>(−0.37 to +1.54) |
| Growth only | **0.79** (0.74 to 0.86)<br>(0.72 to 0.89) | **−41.4** (−49.3 to −37.3)<br>(−54.7 to −31.8) | **+0.06** (+0.03 to +0.09)<br>(+0.01 to +0.10) | **−1.35** (−2.23 to −0.45)<br>(−2.71 to −0.07) |
| Last observation carried forward | **0.57** (0.53 to 0.63)<br>(0.48 to 0.67) | +1.6 (−1.0 to +3.0)<br>(−1.6 to +3.7) | **+0.18** (+0.15 to +0.20)<br>(+0.12 to +0.24) | +0.60 (−1.23 to +2.87)<br>(−2.46 to +5.20) |

**Table E2.**
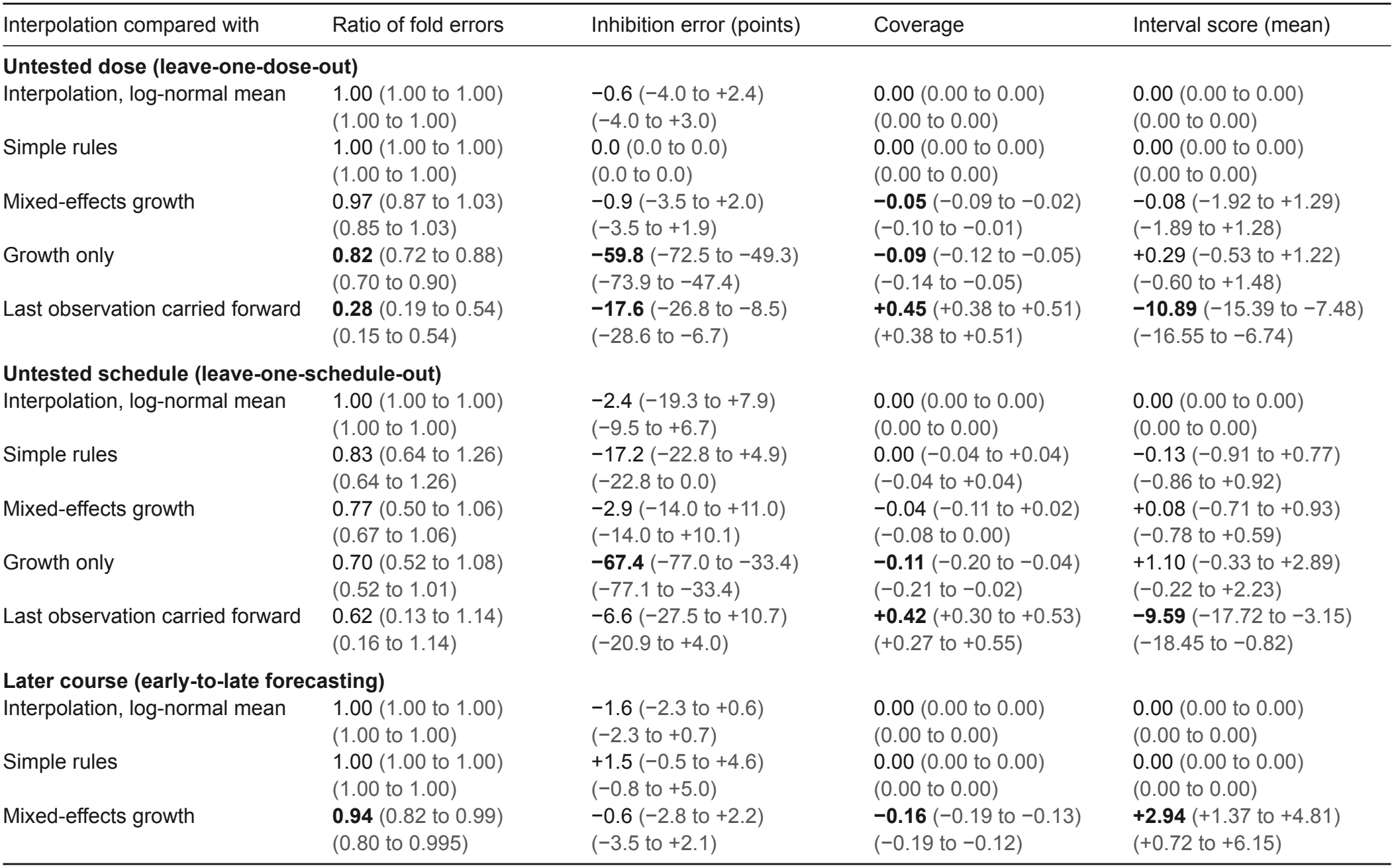
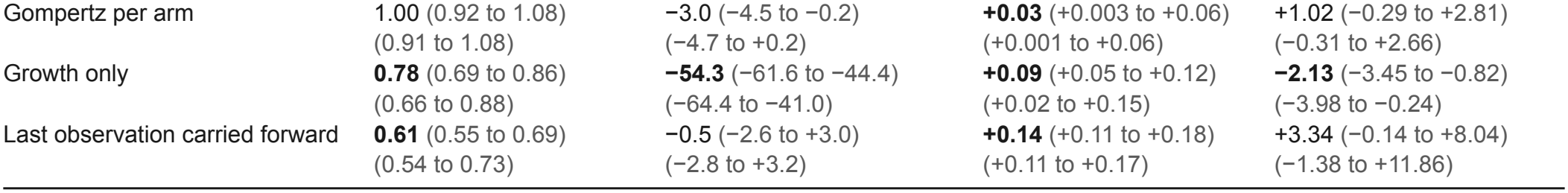
Interpolation against the other references, development set.

**Table E3.** Interpolation against the other references, independent set.

| Interpolation compared with | Ratio of fold errors | Inhibition error (points) | Coverage | Interval score (mean) |
|---|---|---|---|---|
| **Untested dose (leave-one-dose-out)** |  |  |  |  |
| Interpolation, log-normal mean | 1.00 (1.00 to 1.00)<br>(1.00 to 1.00) | +0.9 (−5.4 to +3.2)<br>(−5.4 to +3.2) | 0.00 (0.00 to 0.00)<br>(0.00 to 0.00) | 0.00 (0.00 to 0.00)<br>(0.00 to 0.00) |
| Simple rules | 1.00 (1.00 to 1.00)<br>(1.00 to 1.00) | 0.0 (0.0 to 0.0)<br>(0.0 to 0.0) | 0.00 (0.00 to 0.00)<br>(0.00 to 0.00) | 0.00 (0.00 to 0.00)<br>(0.00 to 0.00) |
| Mixed-effects growth | 0.95 (0.77 to 1.22)<br>(0.79 to 1.16) | −5.3 (−10.5 to +0.7)<br>(−11.1 to +1.2) | **−0.08** (−0.12 to −0.04)<br>(−0.15 to −0.03) | +0.27 (−0.05 to +0.63)<br>(−0.04 to +0.79) |
| Growth only | 0.80 (0.60 to 1.08)<br>(0.61 to 1.14) | **−61.9** (−86.6 to −29.7)<br>(−94.6 to −25.9) | **−0.17** (−0.25 to −0.10)<br>(−0.30 to −0.06) | −0.27 (−0.76 to +0.19)<br>(−0.88 to +0.20) |
| Last observation carried forward | **0.38** (0.22 to 0.69)<br>(0.20 to 0.74) | **−20.7** (−43.7 to −8.9)<br>(−45.1 to −8.9) | **+0.42** (+0.32 to +0.51)<br>(+0.29 to +0.54) | **−10.02** (−13.40 to −6.75)<br>(−14.26 to −5.60) |
| **Untested schedule (leave-one-schedule-out)** |  |  |  |  |
| Interpolation, log-normal mean | 1.00 (1.00 to 1.00)<br>(1.00 to 1.00) | −4.9 (−15.5 to +0.7)<br>(−11.3 to +0.7) | 0.00 (0.00 to 0.00)<br>(0.00 to 0.00) | 0.00 (0.00 to 0.00)<br>(0.00 to 0.00) |
| Simple rules | 0.95 (0.93 to 2.42)<br>(0.85 to 2.42) | −10.0 (−11.0 to +1.6)<br>(−11.0 to +5.0) | −0.01 (−0.04 to +0.01)<br>(−0.04 to 0.00) | +0.26 (−0.18 to +0.98)<br>(−0.23 to +1.36) |
| Mixed-effects growth | 1.00 (0.88 to 1.93)<br>(0.88 to 2.22) | −6.9 (−18.7 to +1.1)<br>(−14.9 to +1.1) | **−0.18** (−0.27 to −0.09)<br>(−0.28 to −0.04) | **+1.76** (+0.29 to +4.27)<br>(+0.18 to +5.75) |
| Growth only | 0.47 (0.35 to 1.30)<br>(0.38 to 1.49) | **−74.3** (−86.2 to −44.9)<br>(−86.2 to −30.9) | **−0.23** (−0.36 to −0.11)<br>(−0.41 to −0.02) | +0.85 (−0.91 to +3.80)<br>(−0.88 to +5.44) |
| Last observation carried forward | 0.34 (0.21 to 1.49)<br>(0.23 to 1.30) | **−16.3** (−35.4 to −2.9)<br>(−51.3 to −0.1) | **+0.33** (+0.25 to +0.41)<br>(+0.24 to +0.39) | −5.25 (−9.80 to −0.33)<br>(−9.61 to +1.90) |
| **Later course (early-to-late forecasting)** |  |  |  |  |
| Interpolation, log-normal mean | 1.00 (1.00 to 1.00)<br>(1.00 to 1.00) | −0.7 (−2.1 to +1.7)<br>(−2.0 to +1.1) | 0.00 (0.00 to 0.00)<br>(0.00 to 0.00) | 0.00 (0.00 to 0.00)<br>(0.00 to 0.00) |
| Simple rules | 1.00 (1.00 to 1.00)<br>(1.00 to 1.00) | **+4.5** (+1.5 to +8.3)<br>(+1.2 to +9.1) | 0.00 (0.00 to 0.00)<br>(0.00 to 0.00) | 0.00 (0.00 to 0.00)<br>(0.00 to 0.00) |
| Mixed-effects growth | 0.96 (0.88 to 1.06)<br>(0.85 to 1.07) | −0.3 (−2.3 to +4.2)<br>(−2.6 to +4.2) | **−0.13** (−0.16 to −0.10)<br>(−0.17 to −0.10) | −2.46 (−5.77 to +0.08)<br>(−8.71 to +1.24) |
| Gompertz per arm | 0.95 (0.86 to 1.07)<br>(0.86 to 1.11) | −3.3 (−5.4 to +0.1)<br>(−5.1 to +0.9) | +0.01 (−0.01 to +0.04)<br>(−0.02 to +0.05) | +0.21 (−0.67 to +1.00)<br>(−1.17 to +1.35) |
| Growth only | **0.80** (0.72 to 0.93)<br>(0.70 to 0.96) | **−31.2** (−38.6 to −21.6)<br>(−51.3 to −17.2) | +0.04 (+0.01 to +0.07)<br>(−0.03 to +0.09) | −0.74 (−1.84 to +0.39)<br>(−2.58 to +0.98) |
| Last observation carried forward | **0.54** (0.47 to 0.64)<br>(0.42 to 0.73) | +1.5 (−1.6 to +6.0)<br>(−2.1 to +7.1) | **+0.20** (+0.16 to +0.24)<br>(+0.10 to +0.31) | −1.57 (−2.81 to −0.19)<br>(−4.40 to +1.75) |

**Table E4.** Ranking: the weekly-dose rule against the fitted methods. Difference in rank correlation, weekly-dose rule minus the fitted method (positive: the rule ranks better). Intervals and bold type as above.

| Weekly-dose rule compared with | ● Development set | ● Independent set | All studies |
|---|---|---|---|
| **Untested dose** |  |  |  |
| Isotonic regression | **+0.26** (+0.10 to +0.46)<br>(+0.09 to +0.45) | +0.14 (0.00 to +0.35)<br>(+0.01 to +0.34) | **+0.22** (+0.09 to +0.37)<br>(+0.09 to +0.36) |
| Interpolation | **+0.35** (+0.15 to +0.59)<br>(+0.10 to +0.60) | +0.44 (+0.06 to +0.85)<br>(−0.01 to +0.95) | **+0.38** (+0.18 to +0.59)<br>(+0.14 to +0.62) |
| Mixed-effects growth | **+0.47** (+0.26 to +0.71)<br>(+0.26 to +0.70) | **+0.84** (+0.44 to +1.24)<br>(+0.36 to +1.37) | **+0.59** (+0.38 to +0.80)<br>(+0.36 to +0.85) |
| **Untested schedule** |  |  |  |
| Isotonic regression | **+0.44** (+0.04 to +0.91)<br>(+0.10 to +0.88) | **+0.63** (+0.31 to +1.00)<br>(+0.21 to +1.09) | **+0.54** (+0.28 to +0.84)<br>(+0.27 to +0.83) |
| Interpolation | **+0.76** (+0.30 to +1.26)<br>(+0.32 to +1.18) | +0.45 (−0.14 to +0.97)<br>(−0.32 to +1.08) | **+0.61** (+0.22 to +0.97)<br>(+0.19 to +0.98) |
| Mixed-effects growth | **+0.94** (+0.48 to +1.41)<br>(+0.44 to +1.47) | +0.28 (−0.06 to +0.61)<br>(+0.11 to +0.55) | **+0.61** (+0.29 to +0.93)<br>(+0.29 to +1.02) |
| **Pairs of arms held out together** |  |  |  |
| Isotonic regression | **+0.13** (+0.01 to +0.22)<br>(+0.07 to +0.19) | +0.02 (0.00 to +0.05)<br>(0.00 to +0.06) | **+0.11** (+0.02 to +0.19)<br>(+0.06 to +0.16) |
| Interpolation | **+0.13** (+0.01 to +0.22)<br>(+0.07 to +0.19) | −0.21 (−0.67 to +0.05)<br>(−0.78 to +0.05) | +0.07 (−0.06 to +0.17)<br>(−0.06 to +0.15) |
| Mixed-effects growth | **+0.15** (+0.04 to +0.25)<br>(+0.09 to +0.23) | +0.02 (0.00 to +0.05)<br>(0.00 to +0.06) | **+0.13** (+0.04 to +0.21)<br>(+0.07 to +0.19) |

### F When does average tumour growth exist?

Percent TGI is scored from each method’s predicted mean volumes (Methods). For a population model the predicted mean is an expectation over animals, estimated by averaging simulated animals, and for some models this expectation is infinite, so that no finite population mean exists. This section says when it is finite, what a simulated average reports when it is not, and why two doses that are predicted by separate fits can come out in the wrong order. A statement marked *Proved* has its proof in this section, one marked *Cited* comes from the literature. The mathematics rests on known properties of log-normal distributions, of the largest term of a sum and of randomly weighted self-normalised sums. We give self-contained derivations where they help, and apply the results to percent TGI.

#### Formal verification

The statements marked *Proved* in F.1 to F.5, with their examples and counterexamples, are formally verified in Lean 4 with the Mathlib library, using only Lean’s standard axioms. This includes the order of quantiles for one shared fit in F.5 and, under the dominance assumption of F.4, the limits in distribution there; that this assumption holds for exponential growth with log-normal rates, as F.3 states, is verified as well. Some verified statements are more general than the text: F.1 does not need E*B* < ∞, the almost-sure result of F.3 holds for fixed or log-normal *B*_*i*_ in any joint law with the rates and with each other, and the differential-equation bounds of F.2 and F.4 also hold when the drug effect jumps, as at a bolus dose. For the almost-sure result of F.3 the printed argument on the scale of the *U* _*i*_ is verified step by step, and a second proof on the scale of the *Z*_*i*_ is verified too. A formal proof certifies the statement as written in Lean; that each Lean statement says what the text says was checked separately, statement by statement. In F.1, the bound 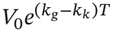 and the infinite mean that follows from it are verified for a model in which, without treatment, a proliferating compartment starts at *V*_0_ and grows at the net rate *k*_*g*_ − *k*_*k*_, all other compartments are nonnegative, *V*_0_ and *k*_*g*_ are jointly log-normal, correlated or not, and *k*_*k*_ is the same for every animal; that the model of Cardilin *et al*. [6] has this form is our reading of their equations. The results of Darling, Pruitt and Breiman are taken as stated in their sources, and no verified statement depends on them; Pruitt’s criterion enters a further derivation of the almost-sure result in F.3 only as an explicit assumption. The formalisation, and the comparison of its statements with the text, were also done with AI models. The formalisation is available from the authors.

#### Summary

A model can give a finite tumour volume to every mouse and still give an infinite average across the population. This happens when each tumour grows exponentially and its growth rate varies log-normally between mice. A small simulation can return much the same answer across several runs, but rare, fast-growing animals determine what happens as more mice are simulated. Growth limits can restore a finite average if the limits themselves have suitable moments. To predict an actual experiment, one can instead simulate experiments of its actual size, which is a different question from that about a population [1]. One then reports the probability that the controls do not grow enough for the inhibition to be defined or interpreted, and the median and range of the inhibition among the experiments in which they do. In Xenolith PX, percent TGI is scored from predicted means for every method, and the arms in which a method’s predicted mean exceeds three times its median are counted (Methods). That ratio describes how skewed the simulated volumes are. It does not test whether a population mean exists: a distribution with a finite mean can exceed it, and animals simulated from one with an infinite mean can stay below it for a long time.

##### F.1 Population inhibition and exponential growth

At a fixed time *T* > 0, write *B*_*j*_ = *V* _*j*_(0) > 0 for the starting volume in arm *j*, with *j* = *t, c* for treatment and control. Write *ϕ*, Φ and Φ̄ = 1 − Φ for the standard normal density, distribution and survival functions. For latent, uncensored volumes the change-from-baseline population estimand is

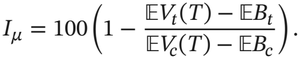

It requires four finite means and a nonzero denominator. An interpretation as inhibition of control *growth* requires a positive denominator. The endpoint ratio of mean volumes normalised by each animal’s baseline is a different convention [2], and a ratio of quantiles of the volumes, for which interval estimates exist [3], is a third quantity.

*Proved*. Let *V*_*c*_(*T*) = *B* exp(*Tλ*), *λ* = *θ* exp(*ωZ*), *Z* ~ *N*(0, 1), *θ, ω* > 0. If *B* is independent of *λ* and E*B* > 0, then E*V*_*c*_(*T*) = ∞ at every *T* > 0; E*B* need not be finite. Indeed, for each positive integer *m*,

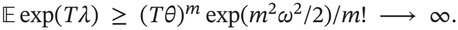

The same proof with *pT* applies at every positive moment order *p* when E*B*^*p*^ > 0. Without independence the exact test is E[*B*^*p*^*e*^*pTλ*^] < ∞. At *ω* = 0 only the baseline moment is needed for fixed *θ*. That a log-normal variable has no finite exponential moment of positive order is a textbook fact [4].

###### In published models

This structure is in use. Vaghi *et al*. compared, among others, an exponential model with log-normally distributed animal parameters, and rejected it because it did not describe their data [5]. In the model of Cardilin *et al*., untreated xenografts grow exponentially at the net rate *k*_*g*_ − *k*_*k*_, with log-normal variability between animals in the initial volume *V*_0_ and in *k*_*g*_ [6]. The total volume there is at least 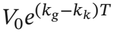, so its population mean is infinite at every *T* > 0. Their ranking of treatments uses the exposures at which a tumour regresses, which need no population mean. We draw these consequences from the published equations. They are not statements of those authors.

*Proved*. Put *a* = *θT*. The logarithm of the Gaussian-coordinate integrand for E*e*^*Tλ*^ is *L*(*z*) = *ae*^*ωz*^ − *z*^2^/2 up to a constant. A stationary point requires *ue*^−*u*^ = *κ*, where *u* = *ωz* and *κ* = *aω*^2^. The left side peaks at 1/*e* on *u* > 0. Below 1/*e* there is a local maximum at *u* < 1 and a local minimum at *u* > 1. At equality the two meet at a horizontal inflection. Above 1/*e* the integrand is strictly increasing with positive derivative everywhere. In all three cases *L*(*z*) → ∞ in the right tail. For fixed *B* the actual chance of seeing a mouse above any *b* > *B* among *n* independent mice is

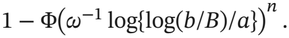

This probability depends on the specified event and sample size. An apparent plateau, overflow, or a particular seed’s maximum share has no universal threshold at *κ* = 1/*e*.

##### F.2 Which growth restrictions give finite moments?

*Proved*. All bounds below concern a finite horizon and any *p* > 0. Let parameters be finite almost surely, *B, K* > 0, growth and kill rates nonnegative, and assume nonnegative compartment solutions. Write *w* for total tumour and *x* ≤ *w* for viable tumour. Drug removes viable material or transfers it to damaged compartments with nonnegative final outflow. Internal transfers cancel in 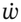. Initially *w* = *x* = *B*: all tumour material is viable, and every damaged compartment is empty. The exact untreated solutions below need this, the upper bounds do not. No independence between the bounds and the rates is required.

- **Gompertz and logistic**. Their growth fluxes are *βx* log(*K*/*w*) and *λx*(1 − *w*/*K*). At *w* ≥ *K* both are nonpositive. Thus *w*(*s*) ≤ max(*B, K*) throughout the experiment. This envelope has finite *p*th moment if and only if both *B* and *K* do. For a particular untreated animal law a sharper necessary and sufficient test follows from its exact solution. Take the *p*th moment of

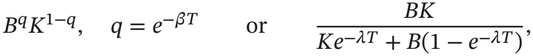

respectively. These tests can succeed even when E*K*^*p*^ = ∞. For example, with *B* = 1, *q* = 1/2 and ℙ(*K* > *k*) = *k*^−1^ for *k* ≥ 1, the Gompertz mean at *T* is finite.
- **Linear and exponential-to-linear**. Let *l* be the nonnegative linear rate. Linear growth adds *l* per unit time. For the smooth transition [7] with *ψ* > 0, the growth flux obeys

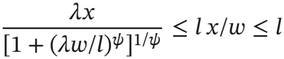

for positive rates (with their continuous zero-rate limits). Thus *w*(*s*) ≤ *B* + *ls*. The envelope at *T* > 0 has finite *p*th moment exactly when E*B*^*p*^ and E*l*^*p*^ are finite. This is also exact for the untreated linear trajectory. In the transition model *w*(*T*) ≤ *Be*^*λT*^ as well. If the envelope tests are inconclusive, define *h*_*v*_= 0 for *v* ≤ *B* and otherwise 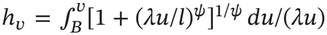 for positive rates. Separation of variables and the tail integral give the exact untreated criterion 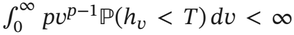. With zero growth the endpoint equals *B*.

With a common joint law of starts and growth parameters, finite E*B*^*p*^ and finite untreated endpoint moment are together necessary and sufficient for finite baseline and endpoint moments in every arm including control. For the linear and transition laws, and for either capacity law starting at 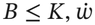 is at most untreated growth at *w*, so scalar comparison applies. For *B* > *K* the capacity bound is *B*. A finite bound per animal alone gives no moment guarantee. With *B* = 1, *q* = 1/2 and ℙ(*K* > *k*) = *k*^−1/2^ for *k* ≥ 1, the Gompertz mean is infinite. The same can happen without a heavy-tailed parameter in the model’s own terms. Write the Gompertz law as *V*(*T*) = *B* exp{*α*(1 − *e*^−*βT*^)/*β*}, so that *K* = *Be*^*α*/*β*^, as in [5]. If *α* is nondegenerate log-normal given (*B, β*), the exponent is a positive multiple of *α*, and by F.1 the mean is infinite at every *T* > 0, although every tumour stays below its own *K*. For jointly log-normal *B, α* and *β*, this condition fails only when log *α* is an exact affine function of log *B* and log *β*, and even then the mean need not be finite. Take log *α* = *c* + *s* log *β* with constants *c* and *s* and nondegenerate *β*. For 0 ≤ *s* ≤ 1 the exponent is at most *e*^*c*^*T* ^1−*s*^, so a finite mean of *B* gives a finite mean at every *T*. For *s* > 1 the exponent is at least (1 − *e*^−1^)*e*^*c*^*β*^*s*−1^ where *βT* ≥ 1, and for *s* < 0 at least (1 − *e*^−1^)*e*^*c*^*Tβ*^*s*^ where *βT* ≤ 1; in both cases F.1 gives an infinite mean when *B* is independent of *β* with E*B* > 0. Perfect correlation on the log scale therefore does not by itself give a finite mean: *α* = *β*^2^ with *B* = 1 is an example. The reduced model of the same paper, *α* = *kβ* with a constant *k*, is the case *s* = 1: the volume is at most *Be*^*k*^, and a finite mean of *B* gives a finite mean at every *T*. For the transition law take *B* = 1, *λ* = *l* = *H* with E*H* = ∞ and a fixed *ψ* > 0. At *w* ≥ 1 the untreated slope is at least 2^−1/*ψ*^*H*, so *w*(*T*) ≥ 1 + 2^−1/*ψ*^*HT* and the mean is infinite at every *T* > 0. Conversely, fixed *λ, B* make this endpoint finite for any positive *l*.

*Proved*. A deterministic upper growth rate *L* ≥ 0 gives *w*(*T*)^*p*^ ≤ *B*^*p*^*e*^*pLT*^ for exponential growth. A random cap requires integrability of the joint envelope for that guarantee. The next two examples concern the scalar untreated trajectory *V*(*T*) = *Be*^*λT*^ only. For independent *B* its moment test is the moment-generating function of the rate at *pT*. A normal rate of mean *m* and variance *s*^2^ gives exp(*pTm* + *p*^2^*T* ^2^*s*^2^/2). It permits negative rates, to which the compartment bounds above do not extend, because *λ* < 0 and *x* ≤ *w* give *λx* ≥ *λw*. A gamma rate of shape *k* and rate *r* gives (1 − *pT*/*r*)^−*k*^ exactly for *pT* < *r*. Under uncertain parameters *ξ*, Tonelli’s theorem gives the unconditional test E_*ξ*_[E(*w*(*T*)^*p*^ ∣ *ξ*)] < ∞. For example, *B* = *e*^*σZ*^ with *Z* independent standard normal has finite conditional moments at every finite *σ*. If *σ* is nondegenerate log-normal, 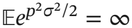 by F.1.

##### F.3 The largest simulated animal

*Cited*. For independent, identically distributed positive volumes with unbounded support and slowly varying survival 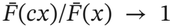 as *x* → ∞ for each *c* > 0, Darling’s maximum-term theorem gives E(*S*_*n*_/*M*_*n*_) → 1, where 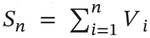 and *M*_*n*_ = max_*i*≤*n*_ *V* _*i*_ [8]. Because *S*_*n*_/*M*_*n*_ ≥ 1, the ratio then tends to 1 in probability as well (Markov’s inequality). An infinite mean alone is insufficient. For instance, for ℙ(*V* > *x*) = *x*^−*α*^, *x* ≥ 1, 0 < *α* < 1, the log-volumes are exponential and their top spacing has the Exp(*α*) law at every *n* ≥ 2. The second-largest volume exceeds half the largest with probability 1 − 2^−*α*^ > 0.

*Proved*. For fixed *B* in F.1, 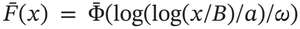 for *x* > *B*. Replacing *x* by *cx* changes the Gaussian argument *z* by *O*(1/ log *x*), with *z* = *O*(log log *x*). The normal tail estimate 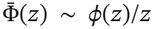 therefore gives slow variation. For normal log *B*, write *y* = log *x* and restrict to 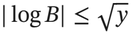. Its complement has probability 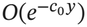 for some *c*_0_ > 0, negligible compared with ℙ(*ae*^*ωZ*^ > *y*). The same normal tail estimate at 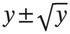 gives tail equivalence to exp(*ae*^*ωZ*^). This sandwich even allows dependence within an animal. For any iid nonnegative volumes of infinite mean, truncation and the strong law give lim inf *S*_*n*_/*n* ≥ E min(*V, b*) almost surely for each integer *b*. Let *b* → ∞ to obtain *S*_*n*_/*n* → ∞ almost surely.

*Cited*. Pruitt gives the exact condition for dominance along one nested sequence [9]. For iid positive volumes of unbounded support put *u*_*k*_ = ℙ(2^*k*^ < *V* ≤ 2^*k*+1^ ∣ *V* > 2^*k*^). Then *M*_*n*_/*S*_*n*_ → 1 almost surely if and only if 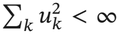. For fixed *B* in F.1 the Gaussian argument at *x* = 2^*k*^ is *z*_*k*_ = *ω*^−1^ log{(*k* log 2 − log *B*)/*a*} = *O*(log *k*), and *z*_*k*+1_ − *z*_*k*_ = *O*(1/*k*). The normal tail estimate gives *u*_*k*_ = *O*(*k*^−1^ log *k*), which is square-summable. So *S*_*n*_/*M*_*n*_ → 1 almost surely.

*Proved*. The same result has a self-contained proof for this Gaussian rate construction that also covers log-normal *B*. On one nested sequence of animals with independent, identically distributed rates and with *B* fixed or log-normal with the same law for every animal, in any joint law with the rates, *S*_*n*_/*M*_*n*_ → 1 *almost surely*. To see the separation between the top two log-volumes, transform the normals to 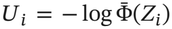, which are iid unit exponentials. Set *N* = 2^*k*^, *b* = log *N* − 2 log *k* and *δ* = *k*^−7^. The probability that the first *N* values all lie below *b* is at most 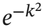. Among the first 2*N*, the probability of a pair with one value above *b* and the other within *δ* is at most

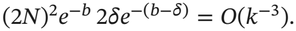

Both bounds are summable. By Borel–Cantelli, for all large *k* and every *N* ≤ *n* ≤ 2*N*, the largest *U* is above *b* and separated by more than *δ* from its runner-up. The log growth is *g*(*u*) = *ae*^*ωz*^ with *z* = Φ^−1^(1 − *e*^−*u*^) and derivative 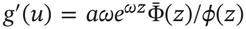. Since 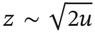, this derivative eventually exceeds every power of *u*. In particular *g*^′^(*u*) > *k*^10^ uniformly at *u* ≥ *b* − *δ* for large *k*. Over the interval of length *δ* below the largest *U* alone the log growth therefore rises by more than *k*^3^, and so does the gap to the runner-up. By a union bound and Gaussian tails, max_*i*≤2*N*_ | log *B*_*i*_| ≤ *k* eventually almost surely. Hence the log-volume gap exceeds *k*^3^ − 2*k* and 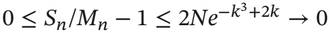. This proof uses the specified tail and the nested sampling scheme.

##### F.4 What a paired treatment–control ratio estimates

*Proved*. Consider iid animal pairs, reusing an animal’s baseline and growth parameters across arms. Write *X*_*i*_ = *V*_*c,i*_(*T*), *V*_*t,i*_ (*T*) = *X*_*i*_*D*_*i*_ and suppose 0 ≤ *D*_*i*_ ≤ 1. Then, for every index *J* ≤ *n*,

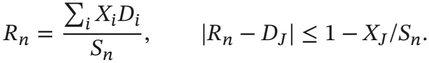

This follows by subtracting *D*_*J*_ inside the weighted sum. It only uses nonnegative weights and bounded marks. With a deterministic tie rule let *J*_*n*_ maximise *X*_*i*_, so that 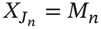 and the bound for *J* = *J*_*n*_, 1 − *M*_*n*_/*S*_*n*_, is the smallest of these bounds. It is small only if the largest control volume dominates the sum, *M*_*n*_/*S*_*n*_ → 1 in probability. We assume this from here on; F.3 shows it for exponential growth with log-normal rates. Without it the same limit need not hold: with equal control volumes *M*_*n*_/*S*_*n*_ = 1/*n*, and 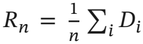 converges to the average mark E*D*. If the marks are iid and independent of the control sample, 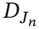 has the marginal drug-response law for each *n*. Under the dominance assumption *R*_*n*_ therefore converges in distribution to *D*, and the inhibition computed from sample changes converges in distribution to 100(1 − *D*) when the arm baselines have finite means. For this, note that dominance implies an infinite control mean. If 0 < E*X* < ∞, then *S*_*n*_/*n* → E*X* and *M*_*n*_/*n* → 0 almost surely, so that *M*_*n*_/*S*_*n*_ → 0, a contradiction. Thus *S*_*n*_/*n* → ∞ almost surely by F.3, and the baseline sums, whose means are finite, vanish relative to *S*_*n*_. With constant *D* = *d* the endpoint ratio is *R*_*n*_ = *d* whatever the weights are. Under dominance the population contrast in F.1 always lacks a finite control mean.

*Cited. R*_*n*_ is a randomly weighted self-normalised sum. For iid marks of finite mean, independent of iid nonnegative weights with a slowly varying tail, its convergence in distribution to the law of the marks is Proposition 2 of Breiman [10], restated as Corollary 2 in [11]; see also [12]. What we add is its reading for percent TGI: simulating more animals need not make the predicted inhibition settle on one number.

In an exponential viable compartment with exogenous kill *k*(*s*) ≥ 0 and no damaged cells, 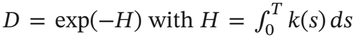. Finite *H* independent of (*B, λ*) supplies the mark assumptions, including for a saturating concentration effect. Since E*e*^−*H*^ > 0, E*V*_*t*_(*T*) = ∞ as well. With damaged-cell transit the viable compartment is still *Xe*^−*H*^ and bounds total treated volume from below, so this treated-mean conclusion persists. Total treated volume is at most *X* since 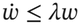. Its ratio to *X* may now depend on *λ*, so the marginal mark conclusion needs a separate argument.

###### Counterexample

Take *B* = 1 and kill *k*(*s*) = *λ*. Then *V*_*t*_(*T*) = 1 exactly while *X* = *e*^*λT*^ has infinite mean. The mark *D* = 1/*X* is nondegenerate in the population, but 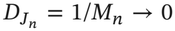 almost surely and every sample-change inhibition equals 100%. A finite treated mean and a stable paired number can coexist with an undefined population inhibition. Independent animals in separate experimental arms also lack the paired-weight identity.

##### F.5 Separate fits can reverse a dose order

*Proved*. Let *f*_*θ*_(*d*) be inhibition, or another score that increases with benefit, and suppose that it is nondecreasing in the dose *d* for every parameter *θ*. For *d*_1_ < *d*_2_, a ranking assembled from two fits is reversed exactly when 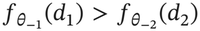, where *θ*_−*j*_ was fitted without dose *d*_*j*_. Monotonicity constrains two evaluations with the same *θ* only. The order is guaranteed for all pairs of fits from sets Θ_−1_ and Θ_−2_ if and only if

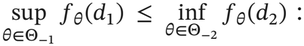

the inequality bounds every pair, and if it fails there is a violating pair by the definition of supremum and infimum.

*Example*. Let *f*_*s*_(*d*) = 1 − *e*^−*sd*^ with *s* > 0, and let the inhibition observed at doses 1 and 2 be 0.10 and 0.75. Holding out dose 1 gives *s* = log 2 from dose 2, and a prediction of 0.50 at dose 1. Holding out dose 2 gives *e*^−*s*^ = 0.90 from dose 1, and a prediction of 1 − 0.90^2^ = 0.19 at dose 2. Each fit passes through its training data and is strictly increasing, and yet the two predictions reverse the observed order. A related effect is known in machine learning: measures computed over the pooled predictions of different leave-one-out fits can be biased [13].

###### One shared fit

With a single fit and a common draw of the parameters, *f*_*θ*_(*d*_1_) ≤ *f*_*θ*_(*d*_2_) for every draw. The order therefore holds for finite means over the same distribution of *θ*, and for quantiles at the same level when the same definition is used at both doses: the lower quantile inf{*x* : *F*(*x*) ≥ *q*} at both, or the upper quantile inf{*x* : *F*(*x*) > *q*} at both. With different definitions at the two doses the order can reverse where a distribution function is flat at level *q*. It says nothing about whether the order is right: a fit that is monotone in dose cannot predict that a lower dose worked better.

#### References for this appendix

[1] Kümmel A, Bonate PL, Dingemanse J, Krause A. Confidence and prediction intervals for pharmacometric models. *CPT Pharmacometrics Syst Pharmacol* 7, 360–373 (2018). [2] Wu J. Statistical inference for tumor growth inhibition T/C ratio. *J Biopharm Stat* 20, 954–964 (2010). [3] Cheng C, Wu J. Interval estimation of quantile ratios applied to anti-cancer drug screening by xenograft experiments. *Stat Med* 29, 2669–2678 (2010). [4] Casella G, Berger RL. *Statistical Inference*, 2nd edn, Ch. 2 (Duxbury, 2002). [5] Vaghi C *et al*. Population modeling of tumor growth curves and the reduced Gompertz model improve prediction of the age of experimental tumors. *PLoS Comput Biol* 16, e1007178 (2020). [6] Cardilin T *et al*. Exposure-response modeling improves selection of radiation and radiosensitizer combinations. *J Pharmacokinet Pharmacodyn* 49, 167– 178 (2022). [7] Simeoni M *et al*. Predictive pharmacokinetic-pharmacodynamic modeling of tumor growth kinetics in xenograft models after administration of anticancer agents. *Cancer Res* 64, 1094–1101 (2004). [8] Darling DA. The influence of the maximum term in the addition of independent random variables. *Trans Amer Math Soc* 73, 95–107 (1952). [9] Pruitt WE. The contribution to the sum of the summand of maximum modulus. *Ann Probab* 15, 885–896 (1987). [10] Breiman L. On some limit theorems similar to the arc-sin law. *Theory Probab Appl* 10, 323–331 (1965). [11] Kevei P, Mason DM. The asymptotic distribution of randomly weighted sums and self-normalized sums. *Electron J Probab* 17, no. 46 (2012). [12] Mason DM, Zinn J. When does a randomly weighted self-normalized sum converge in distribution? *Electron Commun Probab* 10, 70–81 (2005). [13] Austin GI, Pe’er I, Korem T. Distributional bias compromises leave-one-out cross-validation. *Sci Adv* 11, eadx6976 (2025).

### G The model-based methods on the independent set

This section gives the full results of the comparison of the model-based methods on the independent set (Fig. 6 and Table 3), the specification of the nlmixr2 workflow, and how the independent set was held. Unless a caption says otherwise, every article counts once, intervals are 95% intervals over articles, and bold values are settled (Methods). A limit printed as 0 beside a bold value is not 0 before rounding.

**Table G1.** Differences in the share predicted close enough. In percentage points, with 95% intervals over articles; positive, the method in the row is better. Size, within 1.5-fold; inhibition, within 10 points; an arm without an answer is not close enough.

|  | Later course |  | Untested dose |  | Untested schedule |  |
|  | Size | Inhibition | Size | Inhibition | Size | Inhibition |
|---|---|---|---|---|---|---|
| **Minus the nlmixr2 workflow** |  |  |  |  |  |  |
| Authors’ engine | **+11** (+1 to +21) | −3 (−16 to +8) | −3 (−30 to +26) | −14 (−43 to +16) | −2 (−20 to +20) | +3 (−9 to +16) |
| Network | **+11** (+1 to +20) | **+13** (+1 to +24) | +3 (−12 to +18) | **−22** (−44 to 0) | −8 (−25 to +6) | −6 (−16 to +4) |
| Average of network and engine | **+11** (+1 to +21) | +7 (−5 to +19) | −11 (−29 to +6) | −20 (−50 to +5) | 0 (−14 to +19) | +2 (−12 to +20) |
| **Minus Openhagen Engine** |  |  |  |  |  |  |
| Network | 0 (−8 to +7) | **+16** (+9 to +25) | +6 (−15 to +24) | −8 (−27 to +14) | −6 (−32 to +20) | **−9** (−20 to −1) |
| Average of network and engine | +1 (−3 to +4) | **+10** (+4 to +19) | −8 (−26 to +8) | −7 (−18 to +5) | +1 (−6 to +9) | −1 (−9 to +6) |
| **Minus the simple rules** |  |  |  |  |  |  |
| Authors’ engine | **+9** (+1 to +17) | **−8** (−15 to −2) | **+17** (+1 to +36) | +3 (−17 to +21) | −5 (−28 to +19) | +6 (−8 to +23) |
| Network | **+9** (0 to +18) | **+8** (+2 to +14) | **+23** (+5 to +42) | −5 (−19 to +8) | −11 (−33 to +6) | −3 (−19 to +17) |
| Average of network and engine | **+10** (+2 to +17) | +2 (−4 to +8) | +9 (−9 to +29) | −3 (−19 to +11) | −4 (−24 to +18) | +4 (−8 to +21) |
| **Minus interpolation, plain mean** |  |  |  |  |  |  |
| Authors’ engine | **+9** (+1 to +17) | −3 (−12 to +6) | **+17** (+1 to +35) | +3 (−16 to +21) | −3 (−22 to +18) | −2 (−24 to +20) |
| Network | **+9** (0 to +18) | **+14** (+6 to +21) | **+23** (+6 to +41) | −5 (−19 to +9) | −10 (−26 to +5) | −11 (−35 to +13) |
| Average of network and engine | **+10** (+2 to +17) | **+8** (0 to +16) | +9 (−9 to +29) | −3 (−19 to +11) | −2 (−16 to +18) | −4 (−20 to +17) |
| **Minus interpolation, log-normal** |  |  |  |  |  |  |
| Authors’ engine | **+9** (+1 to +17) | −2 (−11 to +7) | **+17** (+1 to +36) | +2 (−16 to +17) | −3 (−24 to +18) | +6 (−8 to +23) |
| Network | **+9** (+1 to +18) | **+15** (+7 to +23) | **+23** (+6 to +41) | −7 (−20 to +8) | −10 (−26 to +5) | −3 (−20 to +17) |
| Average of network and engine | **+10** (+2 to +17) | **+9** (+1 to +17) | +9 (−9 to +29) | −5 (−22 to +10) | −2 (−16 to +18) | +4 (−8 to +21) |

**Table G2.**
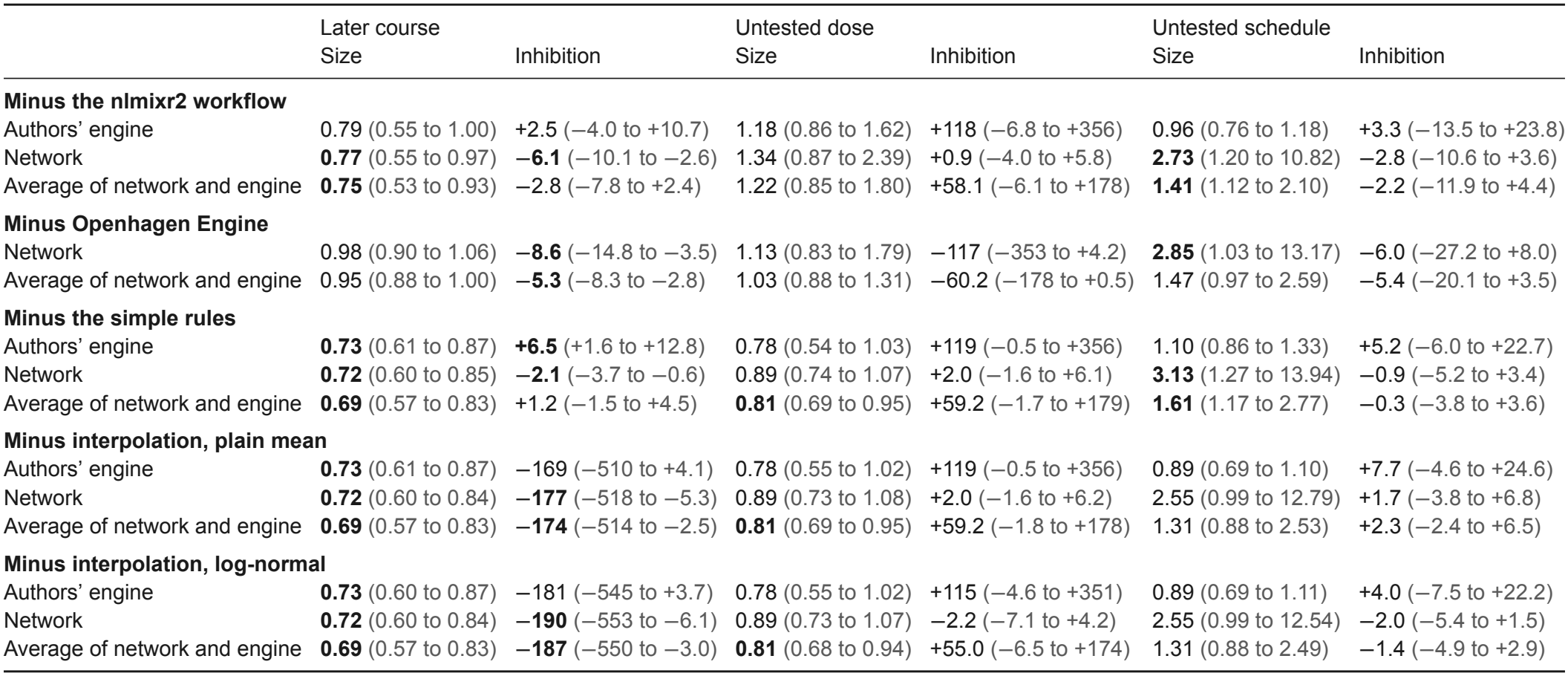
Differences in the average error. Size, the fold error of the method in the row divided by that of the other method (below 1, the method in the row is better); inhibition, the difference in points (negative, it is better). On the arms that every method answered. The large differences from interpolation in the later course and those of the engine at untested doses are each driven by a single prediction.

**Table G3.** Do the results for the later course depend on a choice? Differences in the share predicted close enough, in points, as in Table G1. Contested rows, volumes whose reading the checks left open; readings that may be carried forward, volumes that repeat an earlier one exactly after an animal has probably left the study. Last line, the engine’s inhibition taken from its mean curves also where it withholds the number. For doses and schedules no difference from the nlmixr2 workflow becomes settled in any of these analyses.

|  | Network minus nlmixr2 |  | Engine minus nlmixr2 |  | Engine minus simple rules |
|  | Size | Inhibition | Size | Inhibition | Inhibition |
|---|---|---|---|---|---|
| Main table | **+11** (+1 to +20) | **+13** (+1 to +24) | **+11** (+1 to +21) | −3 (−16 to +8) | **−8** (−15 to −2) |
| One size limit for every method | **+11** (+1 to +20) | **+13** (+1 to +24) | **+11** (+1 to +21) | −3 (−16 to +8) | **−8** (−15 to −2) |
| Vanished tumours as 5% of the start | **+11** (+2 to +20) | **+13** (+1 to +24) | **+11** (+1 to +21) | −3 (−16 to +8) | **−8** (−15 to −2) |
| Without arms first dosed after day 0 | **+11** (+1 to +19) | **+13** (0 to +23) | **+11** (+1 to +21) | −3 (−16 to +8) | **−8** (−15 to −2) |
| Without the article with repeated readings | **+10** (+1 to +20) | **+14** (+1 to +25) | +10 (0 to +21) | −3 (−16 to +8) | **−8** (−16 to −1) |
| Without contested rows | **+11** (+2 to +21) | **+14** (+2 to +25) | **+11** (+1 to +21) | −3 (−16 to +8) | **−9** (−16 to −2) |
| Without readings that may be carried forward | **+10** (+1 to +19) | **+13** (+1 to +24) | **+10** (+1 to +20) | −2 (−15 to +9) | **−7** (−15 to 0) |
| With three such readings kept | **+11** (+1 to +20) | **+13** (+1 to +24) | **+11** (+1 to +21) | −3 (−16 to +8) | **−8** (−15 to −2) |
| Without the fit that was ended | **+11** (+2 to +20) | **+13** (+1 to +24) | **+11** (+1 to +21) | −3 (−16 to +8) | **−8** (−16 to −2) |
| Engine’s inhibition from its mean curves | – | – | **+11** (+1 to +21) | +1 (−12 to +13) | −4 (−12 to +3) |

**Table G4.** Against a re-run of the experiment. Percent of the treated arms with at least 3 animals that are predicted close enough, and the percent in which a re-run of the same experiment, with its animals resampled, would be. An independent repeat in another batch or laboratory varies more, so this bar is stricter.

|  | Groups | Repeat | Engine | Network | Average | nlmixr2 | Simple rules |
|---|---|---|---|---|---|---|---|
| Later course, size | 307 | **79** | 42 | 36 | 40 | 33 | 32 |
| Later course, inhibition | 287 | **56** | 27 | 43 | 37 | 31 | 35 |
| Untested dose, size | 52 | **79** | 47 | 52 | 39 | 51 | 30 |
| Untested dose, inhibition | 51 | **68** | 51 | 38 | 40 | 64 | 46 |
| Untested schedule, size | 37 | **69** | 36 | 30 | 38 | 38 | 42 |
| Untested schedule, inhibition | 37 | **63** | 42 | 34 | 41 | 39 | 37 |

**Table G5.** The order of untested doses, and whether an untested dose reaches 60% inhibition. *ρ*, rank correlation between predicted and observed efficacy of the held-out doses of a study, each dose held out alone (20 studies from 8 articles; every study counts once, as in Fig. 4); difference from the nlmixr2 workflow with the interval over articles. The 60% question: 42 of 53 questions, from 8 articles, are settled by the experiment (28 yes, 14 no). Share, percent of the settled questions answered correctly, every article counted once. Says yes, percent of the answered questions. Regret, the distance of the observed inhibition from 60% for a wrong or missing answer, at most 60 points, averaged over all questions. Descriptive.

| Method | *ρ* | Minus nlmixr2 | Right | Share | Says yes | Regret |
|---|---|---|---|---|---|---|
| Authors’ engine | −0.39 | **−0.74** (−1.23 to −0.28) | 39 of 42 | 89 | 58 | 4.4 |
| Network | +0.06 | −0.29 (−0.71 to +0.07) | 39 of 42 | 94 | 60 | 1.6 |
| Average of network and engine | −0.19 | **−0.54** (−1.03 to −0.07) | 38 of 42 | 88 | 60 | 4.6 |
| nlmixr2 workflow | +0.35 | – | 36 of 42 | 89 | 55 | 2.1 |
| Interpolation, plain mean | – | – | 39 of 42 | 93 | 57 | 1.9 |
| Interpolation, log-normal | −0.11 | – | – | – | – | – |
| Nearest tested dose | – | – | 35 of 42 | 84 | 58 | 4.2 |

**Table G6.** The model-based methods in the benchmark’s own scores. Independent studies, scored as everywhere else in this article: every study counts once, and errors use the arms that every method of the table predicted. Fold, fold error of the size; inhibition error in points; C90, share of the observations inside the 90% prediction interval; *ρ*, rank correlation. The two versions of interpolation differ in the inhibition error and in *ρ*. By the rule for resolved differences (intervals over studies and over articles), the network is better than the nlmixr2 workflow on the later course in both errors, the engine in the fold error only, and the order of the engine at untested doses is worse than that of the nlmixr2 workflow.

| Method | Fold | Inhibition error | C90 | *ρ* |
|---|---|---|---|---|
| **Later course** |  |  |  |  |
| Network | 1.43 | 11.9 | 0.87 | – |
| Authors’ engine | 1.45 | 14.3 | 0.84 | – |
| Average of network and engine | 1.42 | 11.6 | – | – |
| nlmixr2 workflow | 1.66 | 16.2 | 0.64 | – |
| Interpolation, log-normal | 1.55 | 17.1 | 0.61 | – |
| Mixed-effects growth | 1.64 | 15.7 | 0.74 | – |
| **Untested dose** |  |  |  |  |
| Network | 1.65 | 18.7 | 0.86 | +0.06 |
| Authors’ engine | 1.64 | 11.3 | 0.87 | −0.39 |
| Average of network and engine | 1.54 | 14.3 | – | −0.19 |
| nlmixr2 workflow | 1.51 | 14.7 | 0.70 | +0.35 |
| Interpolation, log-normal | 1.79 | 11.5 | 0.62 | −0.11 |
| Mixed-effects growth | 1.90 | 16.6 | 0.70 | −0.31 |
| **Untested schedule** |  |  |  |  |
| Network | 1.68 | 9.7 | 0.69 | −0.39 |
| Authors’ engine | 2.38 | 7.5 | 0.83 | −0.18 |
| Average of network and engine | 2.29 | 8.0 | – | −0.18 |
| nlmixr2 workflow | 1.40 | 8.2 | 0.60 | −0.31 |
| Interpolation, log-normal | 1.43 | 8.4 | 0.59 | −0.18 |
| Mixed-effects growth | 1.43 | 9.9 | 0.77 | −0.02 |

**Table G7.** The engine on arms held out together. Independent studies. *ρ* and top-1 as in Table D10, with 95% intervals over studies. The nlmixr2 workflow and the network were not run on this task.

| Method | *ρ* | Top-1 |
|---|---|---|
| **Pairs** (41 decisions in 6 studies) |  |  |
| Authors’ engine | 0.83 (0.61 to 1.00) | 0.92 (0.81 to 1.00) |
| Weekly dose | 0.64 (0.24 to 0.90) | 0.82 (0.62 to 0.95) |
| Dose per administration | 0.57 (0.21 to 0.87) | 0.79 (0.61 to 0.94) |
| Isotonic regression | 0.63 (0.23 to 0.88) | 0.81 (0.62 to 0.94) |
| Interpolation | 0.85 (0.76 to 0.94) | 0.93 (0.88 to 0.97) |
| Mixed-effects growth | 0.63 (0.23 to 0.88) | 0.81 (0.62 to 0.94) |
| Growth only | 0.00 (0.00 to 0.00) | 0.50 (0.50 to 0.50) |
| Last observation carried forward | 0.00 (0.00 to 0.00) | 0.50 (0.50 to 0.50) |
| **Triples** (38 decisions in 4 studies) |  |  |
| Authors’ engine | 0.80 (0.53 to 1.00) | 0.91 (0.81 to 1.00) |
| Weekly dose | 0.92 (0.88 to 0.95) | 0.84 (0.75 to 0.96) |
| Dose per administration | 0.77 (0.59 to 0.96) | 0.65 (0.38 to 0.94) |
| Isotonic regression | 0.70 (0.53 to 0.83) | 0.76 (0.69 to 0.83) |
| Interpolation | 0.70 (0.53 to 0.83) | 0.76 (0.69 to 0.83) |
| Mixed-effects growth | 0.70 (0.53 to 0.83) | 0.76 (0.69 to 0.83) |
| Growth only | 0.00 (0.00 to 0.00) | 0.33 (0.33 to 0.33) |
| Last observation carried forward | 0.00 (0.00 to 0.00) | 0.33 (0.33 to 0.33) |

#### Specification of the nlmixr2 workflow

The workflow was written for a comparison with the engine on the 21 studies of source (ii), on which the engine had been evaluated, and for ten of them its code contains study-specific exposure inputs. Its three code files were run end to end on one split of one of these studies, without computing its accuracy, and were then frozen on 5 December 2026. The adapter that prepares its inputs was written later and was extended where inputs were wrong or could not be built: pump infusions, several compounds in one study, and drug in the drinking water or the chow. The fits concerned were repeated, and their former results had not been read.

For each split two structural models are fitted by FOCE-I: exponential-then-linear growth (transition sharpness *ψ* = 20) with a drug effect linear in exposure acting through three damaged-cell compartments, and Gompertz growth with the same drug-effect chain; the one with the lower Bayesian information criterion is kept. Between-animal variability is log-normal and diagonal on the starting volume, the two growth parameters and the drug-effect constant, and residual error is combined additive and proportional. Starting values come from a naive pooled least-squares fit on log volume, started from data-derived values and four seeded perturbations; FOCE-I (nlmixr2 defaults, no covariance step) then starts from the best pooled estimates and from one seeded perturbation of them, and the lower objective is kept. Exposure is fixed before the tumour fit. Where a study’s plasma or serum concentrations are used as exposure input, a population PK model (one or two compartments by Bayesian information criterion, proportional error) is fitted by FOCE-I and fixed in the tumour fit, with the efficacy animals’ PK random effects kept and their variances fixed at the PK estimates. Otherwise the effect is driven by dose through a kinetic–pharmacodynamic compartment with a fixed elimination rate (a half-life of one tenth of the median interval between doses). Each held-out arm and the control arm are simulated with 1,000 virtual animals, the typical starting volume set to the arm’s median starting volume, with between-animal variability and residual error; the 90% prediction interval and the predicted median are the 5th, 95th and 50th percentiles of the simulated volumes, and the predicted mean, used for percent TGI, is the mean of the simulated animals’ volumes without residual error.

#### The question on 60% inhibition

The question whether an untested dose reaches 60% inhibition is asked for every held-out dose with an observed inhibition and at least 3 treated animals on that day. It is settled if at least 90% or at most 10% of 4,000 resamples of the animals reach 60%. A method says yes if its predicted inhibition is at least 60%, and a missing answer is wrong. The nearest tested dose answers with the observed inhibition of the arm of the same compound, and of the same schedule if there is one, whose weekly dose is nearest on the logarithmic scale. A verdict needed 30 settled questions from 10 articles.

#### A result that is not held-out evidence

The five studies of the article whose drug concentrations had been used for a module of the engine (Patterson et al., 2021) have later-course splits only. There the network was close enough in 47% of the sizes and 50% of the inhibitions, the engine in 37% and 29%, the nlmixr2 workflow in 21% and 57% and the simple rules in 16% and 36% (19 and 14 groups). These are development results.

#### How the independent set was held

Table G8 lists what was held, by whom and from when; the facts behind it follow.

**Table G8.** What was held, by whom, and from when. The custodian is a separate AI agent that, under a protocol written by the authors, kept the independent studies apart from everyone developing a method and scored the model-based methods on them.

| What | Held by | From when |
|---|---|---|
| Assignment of the last 32 articles to the two sets | a lot with a fixed seed, drawn twice | before any of these articles was curated and before any model was run on them |
| Records of the independent studies | the custodian; curated and checked in sessions that worked on no method | the 127 drawn studies from the lot, before their curation; the 53 earlier studies from the start of the log, after their collection and after first models had been started on 42 of them |
| Rules of the comparison | a log kept by the custodian | from after the collection of the 53 earlier studies and before the 32 articles were drawn; each rule before any accuracy number of the engine or of the nlmixr2 workflow on these studies |
| nlmixr2 reference workflow | the authors (code) | frozen on 5 December 2026, before its first use on the independent set |
| Openhagen Engine | designed and directed by the authors; its code was written under their direction by AI coding agents of two providers, which worked only on development studies | fits with the frozen state at commit 8f2584da2; answers from the final, calibrated version at commit d5b5cf637, frozen before any score on these studies was read |
| The network | a note by the authors’ coordinating agent, fixing the weights, the code and the questions it would be asked | 8 December 2026, before any score on these studies was read; weights SHA-256 in Data and code availability |
| Predictions and score tables of every method | the custodian; released with the dataset | scored after each method was frozen; the network and the average in a second use of the studies |

##### Assignment

The last 32 articles of source (iii) were divided by lot: whole articles, at random within three groups of study design (several schedules, several dose levels, other), with a fixed seed and a share of 40% for development. The lot was drawn twice. The first draw also sent every article that shares a compound with a development study to the development set, 12 of the 32, mostly because of standard drugs. The engine never receives the identity of a compound, so this rule protected nothing. The second draw, with the same seed and without the rule, is the one used; 11 articles changed sets. Both draws were made before any of these articles had been curated and before any model had been run on them. Of the articles, 30 had usable studies: 127 studies from 18 articles are in the independent set and 72 from 12 in the development set. The other 53 independent studies (42 of source (iii) and the 11 of source (iv)) had been collected before and were not assigned by lot; they had not been used to develop the engine. The engine was tuned only on development studies. The drug concentrations of one article (Patterson et al., 2021) had been used to develop the population PK module that the engine uses; its tumour volumes were not used. The five studies of this article, which had not been assigned by lot either, are therefore in the development set and were left out of the test for all methods before any score of the engine or of the nlmixr2 workflow had been computed. A search of the engine’s code for the names, DOIs and file names of all articles of the test found no other case of this kind.

##### Separation

The independent studies were held apart from the development of every method from the day their articles were drawn until they were scored. Every method was frozen before any of its scores on these studies was computed: the engine by commit, the network by the SHA-256 of its weights, the nlmixr2 workflow by its code. Each method’s predictions were written before they were scored. No one developing a method received a volume, an outcome or a score of an independent study before scoring.

##### Who built the engine

The authors designed the engine and directed its development. AI coding agents of two providers, one of Anthropic and a model of OpenAI, wrote its code under the authors’ direction and worked only on development studies. Other sessions of the OpenAI model curated 15 studies of this benchmark, 10 of them independent, and checked the values of every study in two passes; they did not work on the engine. The authors’ coordinating agent directed both the work on the engine and the test. It passed faults found in the inputs of independent studies to the engine’s agents only as general questions with development or invented examples, such as a starting volume of 0 or a dosing calendar that ends with an arm’s last measurement. The engine’s input checks, which stop before any fit, were run on the independent studies by the custodian; the engine’s agents learned only that all were accepted. One note to the Anthropic agent named three independent studies with remarks on their inputs; it held no volume, no outcome and no score. A program search of the work logs of the engine sessions, of the messages sent to them and of every change they made to the code found no other name and no DOI of an independent study.

##### Rules of the comparison

The rules are written in a log. It begins after the 53 studies that were not assigned by lot had been collected and after the first models had been started on 42 of them, and before the 32 articles were drawn and curated. Each was written before anyone had computed or read an accuracy number of the engine or of the nlmixr2 workflow on these studies, and the log records when. Rules about inputs were written after the custodian had read the measured volumes. Two rules were made stricter after the simple references had been scored: a claim that the engine is better than simple methods has to hold against all three of them, not one. The network, its code and the questions that it would be asked were fixed in a note before any score on the independent studies had been read. The account of how the studies were held will be released with the dataset.

